# Periodic temperature fluctuations alter the timing and duration of embryonic cell cycles

**DOI:** 10.64898/2026.12.23.776431

**Authors:** Nicole J. Goede, Simen Jacobs, Martina Boiardi, Luc Brendonck, Eli Thoré, Nikita Frolov, Lendert Gelens

## Abstract

Early development of ectothermic embryos depends strongly on temperature, but it is unclear how temperature fluctuations interact with the intrinsic rhythm of embryonic cell division. Here, we investigate how periodic temperature fluctuations on timescales comparable to the cell cycle period affect early cleavage dynamics in *Xenopus laevis* and *Danio rerio* embryos, as well as cell cycle oscillations in cell-free *Xenopus* egg extracts. We find that temperature modulation strongly reduces the spread in cleavage timing across *Xenopus laevis* embryos, even though their cell cycles exhibit predominantly quasiperiodic dynamics. Similar quasiperiodic responses are observed in zebrafish embryos, whereas cell-free egg extracts synchronize with the temperature fluctuations at sufficiently large modulation amplitudes. We explain these contrasting dynamics using mechanistic cell cycle modeling and a reduced phase oscillator description incorporating temperature-dependent phase velocities and additional phase shifts at temperature transitions. The model reproduces the quasiperiodic embryo dynamics using independently measured constant-temperature cell cycle periods and predicts how larger phase shifts can enable synchronization. This suggests a trade-off: a cell cycle oscillator that resists temperature-induced phase shifts is also harder to synchronize with a temperature rhythm.

## Introduction

Temperature affects growth, development and reproduction. In natural environments, organisms experience temperature fluctuations across a range of timescales, from seasonal and diel cycles to shorter-term variations. Climate change is raising mean temperatures and making thermal extremes more frequent and intense, in ways that differ between regions and ecosystems (1, 2). These changes are particularly relevant for ectothermic animals, whose body temperatures are strongly influenced by their surroundings. Many ectothermic species also lay eggs that develop outside the parental body, directly exposing embryos to the thermal conditions of their surrounding environment (3, 4).

The temperatures experienced by developing embryos will therefore depend on the characteristics of their spawning habitats. Temperature-dependent changes in developmental rates have been studied extensively, including comparisons between constant and fluctuating thermal conditions, often focusing on outcomes such as development time, growth, and survival (3, 5, 6). Such responses may differ from those predicted by measurements at the mean temperature, partly because biological rates often respond nonlinearly to temperature (5, 7). In natural environments, temperature fluctuations also vary in their frequency and duration, and these characteristics determine how environmental changes relate to the intrinsic timescales of biological processes. Fluctuations can therefore change when individual events happen, not just the average rates.

Early embryonic development offers a system to study these effects. During the first stages of development, embryos undergo rapid cell divisions whose timing is strongly temperature-dependent (8–10). These early cleavage cycles are largely driven by maternally supplied cell cycle machinery and involve successive divisions with little overall growth of the embryo, progressively increasing cell number. Within a viable temperature range, increasing temperature typically accelerates cell cycle progression, whereas decreasing temperature slows it down. Studies across several embryonic systems have shown that cell cycle timing can exhibit approximately Arrhenius-like temperature dependence over limited temperature ranges, with substantial deviations over broader ranges (8–12). Such non-Arrhenius behavior can emerge from interacting biochemical processes with different temperature dependencies, even when individual reaction rates follow Arrhenius scaling (7, 9, 13). Studies in *Drosophila* embryos have also shown that cell cycle duration and transcriptional dynamics can scale together with temperature, helping to preserve their relative timing (14). Temperature perturbations can also affect the coordination of developmental processes, with different embryonic cell types exhibiting distinct sensitivities to temperature (15). Recent studies have also investigated how dynamic temperature changes affect developmental processes, including the vertebrate segmentation clock and body axis formation (16). It remains unclear how periodic temperature changes interact with the embryonic cell cycle. If temperature changes on timescales comparable to the cell cycle, it may affect the timing of each division, not only the average rate.

The early embryonic cell cycle (Fig. 2A) is driven by a network of biochemical interactions that regulate the periodic transitions between interphase and mitosis. In the rapid cleavage cycles of vertebrate embryos, these transitions are controlled by oscillations in the activity of cyclin-dependent kinase 1 (Cdk1), driven by cyclin B synthesis and degradation and interconnected feedback loops. Mathematical models have shown how the interplay between negative and positive feedback loops gives rise to sustained cell cycle oscillations (17–21). More recently, mechanistic modeling has provided insight into how temperature affects the cell cycle oscillator. In particular, differences in the temperature sensitivities of individual biochemical processes can explain deviations from Arrhenius scaling and the emergence of thermal limits (9, 22). Periodic temperature changes could also shift the phase of the oscillator and so synchronize it to the temperature rhythm.

Here, we investigate how periodic temperature modulation affects early embryonic cell cycles in the African clawed frog (*Xenopus laevis*) and zebrafish (*Danio rerio*), as well as cell cycle oscillations in cell-free *Xenopus* egg extracts. By systematically varying the period and amplitude of temperature modulation on timescales comparable to the intrinsic cell cycle period, we examine how the timing of cell divisions responds to an external thermal rhythm. We use a mechanistic model and a simpler phase oscillator model to explain why embryos and extracts respond differently. We show that both quasiperiodic and synchronized cell cycle dynamics can be explained by changes in the speed of cell cycle progression and additional phase shifts at temperature transitions.

## Results

### Periodic temperature fluctuations reduce the spread in cleavage timing across *Xenopus laevis* embryos

To investigate how periodic temperature fluctuations influence early embryonic cell divisions, we started by studying cleavage dynamics in *Xenopus laevis* embryos using live imaging in a Petri dish placed on a custom Peltier-controlled temperature block (Fig. 1A–C; see Methods). Embryos were imaged continuously throughout the experiment, and the resulting time-lapse recordings were used to determine the timing of successive cleavage events for each embryo. These were then aligned with the applied temperature profile (Fig. 1B-C). We applied periodic modulation between two set temperatures, characterized by a base temperature (*T*_0_), a set modulation amplitude (Δ*T*_set_), and period (P). Although the programmed temperature profile is a square wave switching between warm (*T*_+_ = *T*_0_ + Δ*T*_set_) and cold (*T*_−_ = *T*_0_ − Δ*T*_set_) temperatures, the measured medium temperature responds more gradually due to finite heating and cooling times (Fig. 1C). As a result, the measured modulation amplitude (Δ*T*_meas_) is smaller than the programmed amplitude (Δ*T*_set_).

**Fig. 1.**
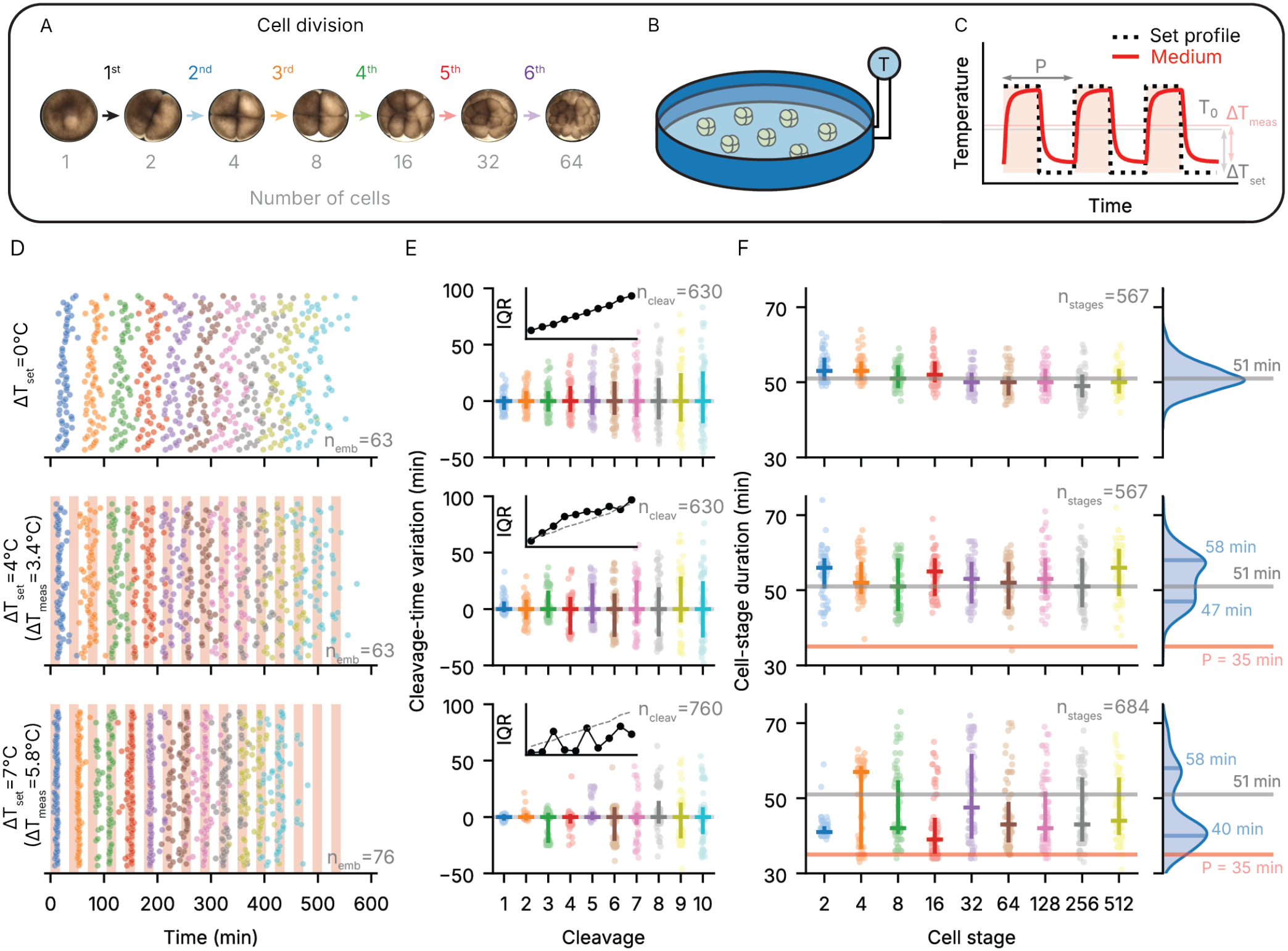
Periodic temperature fluctuations reduce the spread in cleavage timing across *Xenopus laevis* embryos. (A) Progression of the first six cleavage divisions of an individual *Xenopus laevis* embryo imaged using our setup. Developmental stages are indicated as the number of cells (blastomeres). (B) Schematic view of *Xenopus laevis* embryonic development in the temperature-controlled chamber. (C) Representative set and measured temperature profiles. The set square-wave profile (dotted black) is characterized by the base temperature *T*_0_, set amplitude Δ*T*_set_, and period *P*. The measured medium temperature (solid red) exhibits more gradual transitions and a smaller amplitude, denoted by Δ*T*_meas_. (D) Timing of cleavage divisions 1–10 as the temperature fluctuation amplitude Δ*T*_set_ increases, with the base temperature fixed at *T*_0_ = 15 °C and period set as *P* = 35 min. Each row represents an individual embryo, and red and white shading show periodically alternating warm and cold phases, as in panel (C). (E) Timing of successive cleavage divisions relative to the median timing across embryos for each division number, showing the variation in the *n*^th^ cleavage division timing at different temperature fluctuation amplitudes. Insets show the interquartile range (IQR) of cleavage timing across embryos. (F) Durations of successive cell stages in the developing embryo, defined as the time between consecutive cleavage divisions, under the same temperature conditions. The gray horizontal line indicates the median cleavage-stage duration of 51 min at constant temperature *T*_0_ = 15 °C, and the red horizontal line indicates the external modulation period (*P* = 35 min). Distributions of cell-stage durations across all analyzed stages are shown on the right. Without temperature modulation, cell-stage duration distribution is unimodal (excess kurtosis = 2.81, bimodality coefficient = 0.29) and is characterized by median and IQR. At Δ*T*_set_ = 4 °C and Δ*T*_set_ = 7 °C, the cell-stage distributions become weakly (excess kurtosis = −0.52, bimodality coefficient = 0.40) and strongly (excess kurtosis = −0.50, bimodality coefficient = 0.61) bimodal. In both cases, cell-stage distributions are represented by the means of a 2-component Gaussian Mixture model. The data in panels (E) and (F) are summarized by the median and IQR (Q1–Q3).

We first varied the set modulation amplitude while keeping the base temperature fixed at 15^*°*^C and the modulation period at 35 min, shorter than the natural cleavage period of approximately 50 min (9, 10). Temperature modulation changed when embryos divided (Fig. 1D, Supplementary Movie 1). Under constant-temperature conditions, the timing of the first cleavage from one to two cells varied considerably between embryos. In contrast, with temperature modulation, the first cleavage occurred predominantly near the onset of the warm phase, resulting in a strong reduction in the spread of cleavage timing across embryos (Fig. 1D,E). Subsequent divisions also tended to occur during the warm phases of the temperature cycle, particularly at larger modulation amplitudes (Fig. 1D).

To quantify the variability in cleavage timing, we then examined the timing of each cleavage event relative to the median timing across embryos for each successive division (Fig. 1E). Under constant-temperature conditions, the spread in cleavage timing increased progressively over successive divisions. This likely reflects small differences in intrinsic cell cycle periods between embryos, which accumulate over successive divisions. In contrast, periodic temperature modulation strongly reduced this spread, with a more pronounced effect at larger modulation amplitudes. However, the spread did not remain low, but repeatedly widened and narrowed over successive divisions (See insets in Fig. 1E).

We next characterized how temperature modulation affected the duration of individual cell cycles, defined as the time between successive cleavage events (Fig. 1F). At constant temperature, we found that cell cycle periods remained relatively stable, consistent with the literature (23–27), with a slight decrease over successive divisions and a unimodal distribution with a median of 51 min (IQR 49–54 min) (Fig. 1F, top). In contrast, temperature modulation increased the variability in individual cell-stage durations, and we observed distinct patterns depending on the modulation amplitude. At Δ*T*_set_ = 4^*°*^C, the distribution of cell cycle periods became weakly bimodal, with periods clustering around 47 and 58 min (Fig. 1F, middle). Individual embryos showed recurring shorter and longer cycles, with particularly pronounced increases in period at certain cleavage stages (Supplementary Fig. S7). Increasing the set amplitude to Δ*T*_set_ = 7^*°*^C gave an even stronger bimodal pattern, but shifted the shorter-period population toward approximately 40 min, closer to the external modulation period of 35 min (Fig. 1F, bottom). The longer-period population remained centered around approximately 58 min, with some cleavage stages, particularly 4-, 8-, and 32-cell stages, exhibiting considerably longer periods. An independent biological replicate of this experiment reproduced the reduction in cleavage-time variability and the development of bimodality in the cell-stage duration distribution (Supplementary Fig. S8). Similar effects were observed at a higher base temperature of *T*_0_ = 24^*°*^C, where periodic temperature modulation also reduced the spread in cleavage timing across embryos and altered the distribution of cell cycle durations (Supplementary Fig. S9, Supplementary Movie 2).

While cleavage events preferentially occur during the warm phase and their timing becomes more consistent across embryos, individual cell cycle durations exhibit more complex changes, including alternating periods and transient increases in timing variability. The coexistence of reduced cleavage-timing spread across embryos and increased variability in individual cell cycle durations motivated us to investigate the underlying oscillatory dynamics theoretically.

### Temperature-dependent phase progression and phase shifts explain quasiperiodicity and synchronization

The early embryonic cell cycle consists of alternating synthesis (S) and mitotic (M) phases (Fig. 2A), driven by periodic oscillations in the concentrations and activities of cell cycle regulators. Mechanistically, these cell cycle oscillations can be described by a multi-dimensional dynamical system of coupled differential equations. Such oscillations correspond to a stable limit cycle in state space (Fig. 2B). Temperature influences all reaction rate parameters in this system, changing the period and timing of the cell cycle phases, and potentially the shape of this limit cycle (Fig. 2A,B). However, analyzing the temperature dependence of such a multi-dimensional model can be challenging. Since our experiments primarily measure the timing of successive cell divisions, we simplify the description through a phase reduction, representing progression through the cell cycle by a single phase variable (*θ*) (Fig. 2C; Supplementary Note 1A) (28, 29). At a fixed temperature, this phase advances at a constant, temperature-dependent velocity (*ω* = *ω*(*T* )), determined by the intrinsic oscillator period through *ω*(*T* )= 2*π/P*_int_(*T* ).

**Fig. 2.**
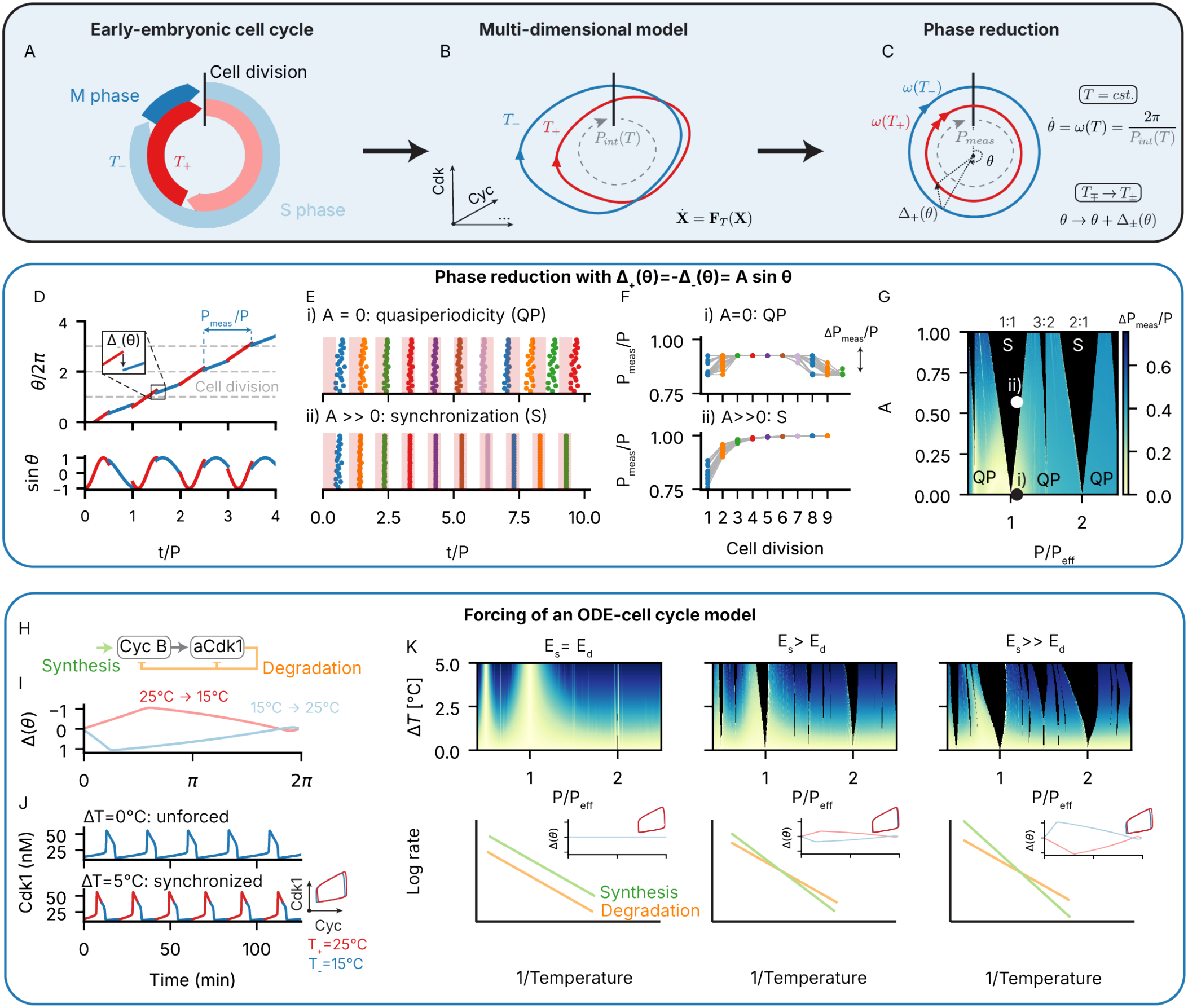
Temperature-dependent phase progression and phase shifts explain quasiperiodicity and synchronization. (A) Sketch of the early embryonic cell cycle at a cold temperature *T*_−_ and a warm temperature *T*_+_. Cleavage cycles in the early embryo alternate between S phase and M phase, without gap phases or checkpoints. (B) A mathematical representation of the cell cycle typically takes the form of a multi-dimensional dynamical system with an attracting limit cycle solution (e.g., *(9, 19–21)*).The coordinates represent biochemical state variables, and the vector field **F**_*T*_(**X**) can depend on temperature. At each temperature, we can calculate an internal period *P*_int_(*T*). (C) To simplify the analysis of cell cycle timing, we perform a phase reduction at both temperatures and associate a (temperature-dependent) asymptotic phase *θ*(**X**) with each state. This phase advances uniformly at a phase velocity *ω*(*T*), determined by the internal period at that temperature. When the temperature switches, the corresponding limit cycle and its isochrons generally differ between the two temperatures. As a result, the same biochemical state can be assigned a different asymptotic phase, even though the state itself remains continuous. This discrete phase shift is captured by the periodic functions Δ_±_(*θ*) (see Supplementary Note 1B for the derivation and the conditions under which this is a reasonable reduction). Experimentally, we measure the oscillator period *P*_meas_, defined as the time between successive cell divisions at *θ* = 0, which can vary between cycles under periodic temperature modulation. (D) Illustration of the phase oscillator with temperature-induced phase shifts for Δ_+_(*θ*) = −Δ_−_(*θ*) = 0.5 sin *θ, ω*(*T*_+_) = 1.53 and *ω*(*T*_−_) = 0.7. The waveform sin *θ* is shown together with the external temperature modulation to illustrate the relationship between oscillator progression and forcing. (E) Timings of cell division events, defined by crossings of *θ* = 0, for different trajectories with initial phases uniformly distributed over [0, *π*/4]. (i) Temperature-modulated oscillator without additional phase shifts with parameters Δ_±_ = 0, *ω*(*T*_+_) = 1.53 and *ω*(*T*_−_) = 0.7. As explained in Supplementary Note 3, in this regime, the spread on the timings decreases and increases from event to event. (ii) Temperature-modulated oscillator with phase shifts Δ_+_(*θ*) = −Δ_−_(*θ*) = 0.5 sin *θ, ω*(*T*_+_) = 1.53, and *ω*(*T*_−_) = 0.7, for which phase locking is observed. In the phase-locked regime, initially distinct event times converge toward a common phase of the external modulation. (F) Measured oscillator periods *P*_meas_, calculated as the time between successive cell division events, for each of the realizations plotted in panel E. (i) Quasiperiodic dynamics, with alternating shorter and longer oscillator periods and recurrent changes in their spread across oscillators. We characterize the steady-state variation in measured oscillator periods by 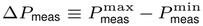. (ii) Synchronization. After an initial transient, the measured oscillator periods approach the external modulation period in the illustrated 1:1 locking regimes. (G) Numerically computed Arnold tongues for the phase oscillator model. Black regions indicate stable phase locking, whereas colored regions indicate quasiperiodic dynamics outside the identified locking regions, with color representing the range of measured periods Δ*P*_meas_. To create this plot, we fixed *ω*(*T*_−_) = 0.7 and varied *ω*(*T*_+_) to get different values of the effective period *P*_eff_ = 2(*ω*(*T*_+_) + *ω*(*T*_−_))^−1^. (H) Schematic of the biochemical interaction network underlying the mechanistic Cdk1-cyclin B cell cycle oscillator model *(9, 20)*. The model describes cyclin B synthesis and degradation together with the regulation of Cdk1 activity by positive and negative feedback interactions. (I) Numerically computed phase-shift functions Δ(*θ*) for the temperature-dependent biochemical cell cycle model *(9, 20)* evaluated for temperature transitions between 15 °C and 25 °C (see Supplementary Note 4B for more details). (J) Simulated Cdk1 activity under a square-wave temperature modulation with *P* = 21 min and *T*_0_ = 20 °C. At Δ*T* = 0 °C, the unmodulated oscillator progresses independently of the reference times corresponding to the temperature modulation. At Δ*T* = 5 °C, the oscillator synchronizes with the external temperature rhythm. (K) Numerically computed Arnold tongues for three combinations of activation energies: *E*_*s*_ = *E*_*d*_ = 75 kJ/mol, *E*_s_ = 100 kJ/mol > *E*_*d*_ = 75 kJ/mol, and *E*_*s*_ = 140 kJ/mol ≫ *E*_*d*_ = 75 kJ/mol. The Arnold tongues were calculated using the phase-reduced model from panel (C), with phase-shift functions computed numerically from the full ODE-model for each parameter set (insets). As the difference in activation energies increases, the amplitude of the phase-shift functions increases for the parameter sets studied, leading to broader synchronization regions at a given temperature modulation amplitude.

To describe the system response to periodic temperature modulation, we consider such a phase reduction at each of the two temperatures: warm *T*_+_ and cold *T*_−_. When temperature switches from warm to cold, the phase velocity slows down from *ω*(*T*_+_) to *ω*(*T*_−_), or *vice versa*. However, temperature changes may also change the underlying limit cycle and its associated isochrons. As a result, the same biochemical state can correspond to a different asymptotic phase immediately after a temperature transition (Fig. 2C; Supplementary Note 1B). The biochemical state itself remains continuous; it is the phase assigned to that state under the new temperature-dependent dynamics that changes. In the reduced model, we take this effect into account through an additional instantaneous phase-dependent shift Δ_*T*1*→T*2_ (*θ*) at each temperature switch, which can depend on both the current phase and the direction of the transition (Supplementary Note 1B). Under the assumptions detailed in Supplementary Note 1B, this description preserves the cell cycle timing of the underlying multi-dimensional oscillator, provided that the temperature-dependent phase velocities and phase shift functions are known. The phase velocities can be determined from oscillator periods measured at constant temperature. The phase shifts Δ(*θ*) are harder to measure experimentally because they require high-resolution perturbation experiments, but they can be computed numerically for a given multi-dimensional dynamical system (Supplementary Note 4B).

The phase shift functions introduce nonlinearities in the model, which can lead to synchronization effects. We illustrate this effect by taking a simple sinusoidal form for these periodic functions: Δ_+_(*θ*)= −Δ_−_(*θ*)= *A* sin *θ*, where *A* controls the amplitude of the phase shifts at temperature transitions (Fig. 2D). To help interpret the system responses, we distinguish between the external modulation period (*P* ), the measured interval between successive cell divisions (*P*_meas_), and the effective period (*P*_eff_), defined by the average phase velocity over the warm and cold phases (*P*_eff_ *≡* 2*/*[*P*_int_(*T*_+_)^−1^ + *P*_int_(*T*_−_)^−1^]) (Fig. 1C; Supplementary Note 2A). Here, *P*_meas_ denotes the measured oscillator period, which can vary between successive division events under periodic forcing, whereas *P*_eff_ characterizes the average phase progression in the absence of additional phase shifts.

We first considered the case *A* = 0, in which temperature only changes the phase velocity, without additional phase shifts. Despite its simplicity, we show in Supplementary Note 2 and 3 that this model generically produces quasiperiodic cell cycle dynamics, with alternating shorter and longer cell cycle periods (Fig. 2E,F). When the timing of the oscillator and the external signal match up in simple whole-number ratios (like 1-to-2 or 2-to-3) so their cycles regularly align, periodic trajectories can occur, but these do not represent robust phase locking. We quantify these variations by 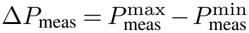, the difference between the longest and shortest cell cycle periods in the steady state. When considering a population of oscillators with slightly different initial phases, the spread in division timings also varies over successive cycles, with recurrent broadening and narrowing even after initial transients have disappeared. These dynamics are generic and appear for different choices of *T*_+_, *T*_−_, and *P*_ext_, without requiring phase-dependent shifts at temperature transitions. Both patterns resemble those observed in intact embryos (Fig. 1D–F). Thus, recurrent narrowing of cleavage timing across embryos does not necessarily imply synchronization of the underlying cell cycle oscillators.

Next, we introduced nonzero phase shifts (*A>* 0), which allowed the oscillator to synchronize with the external temperature modulation for certain combinations of parameters. In these phase-locked regimes, initially different phases converge, and successive cell cycle periods approach a fixed relationship with the modulation period (Fig. 2E,F; Supplementary Note 2C). By varying the phase shift amplitude *A* and the ratio between the effective and external periods, we identified regions of synchronization forming so-called Arnold tongues (black regions in Fig. 2G). Outside the phase-locking regions, the system generally exhibits quasiperiodic dynamics, with Δ*P*_int_ approaching zero near the boundary of the 1:1 Arnold tongue (Fig. 2G). Larger phase shifts generally broaden the regions of synchronization, demonstrating how sensitivity to temperature transitions can facilitate phase locking.

Finally, we wanted to see whether temperature-induced phase shifts and synchronization can also arise in a mechanistic model of the core Cdk1–cyclin B regulatory network (Fig. 2H-K). We considered a model consisting of two coupled differential equations describing the evolution of cyclin B concentration and active Cdk1–cyclin B complexes (Fig. 2H; Supplementary Note 4A) (9, 20). The model captures the activation of Cdk1 in response to cyclin B accumulation, followed by APC/C-mediated cyclin B degradation, with nonlinear regulatory interactions represented by Hill functions based on experimentally measured response curves. We introduced Arrhenius temperature dependencies for all reaction rates in the model and investigated how differences in the activation energies of cyclin B synthesis and degradation affect the response to periodic temperature modulation.

We calculated the phase shift functions Δ_*±*_(*θ*) directly from the mechanistic model for different combinations of activation energies (Fig. 2H, Supplementary Note 4B). As anticipated, these functions are periodic and generally differ between warm-to-cold and cold-to-warm temperature transitions. When cyclin B synthesis and degradation have identical activation energies (*E*_*s*_ = *E*_*d*_), with the remaining reaction rates assigned the same activation energy, the limit cycle and isochron geometry remain unchanged under temperature modulation, resulting in zero phase shifts and no synchronization. In contrast, differences between their activation energies produce nonzero phase shifts, whose magnitude increases with the difference in temperature sensitivities for the parameter sets investigated. Simulations of the full mechanistic model illustrate how these phase shifts can lead to synchronization of Cdk1 oscillations with periodic temperature modulation (Fig. 2J). Incorporating these calculated phase shift functions Δ(*θ*) directly into the reduced phase oscillator model, we calculated Arnold tongues to identify regions of quasiperiodic and synchronized dynamics. As predicted, the phase-locking regions broaden as the difference between the activation energies increases (Fig. 2K). We also confirmed numerically that, for the selected parameter range, the phase-reduced model accurately reproduces the phase-locked regions in the Arnold diagram and the distribution of *P*_meas_ of the full nonlinear oscillator (Supplementary Note 4C, Supplementary Fig. S6). Thus, the reduced model reproduces the timing and phase-locking behavior of the mechanistic model for the parameter ranges tested.

### Periodic temperature modulation produces quasiperiodic cleavage dynamics in intact embryos

We were intrigued by the fact that the cleavage patterns observed in *Xenopus laevis* embryos (Fig. 1) qualitatively resembled the quasiperiodic dynamics predicted by our phase oscillator model without phase shifts (*A* = 0). We therefore investigated whether this agreement persists across a wider range of temperature modulation conditions (Fig. 3). We first varied the amplitude Δ*T*_set_ while keeping the modulation period *P* approximately constant, and subsequently varied *P* at fixed amplitude. Both sets of experiments were performed at different base temperatures *T*_0_. These experiments were performed using a temperature-gradient chamber that allowed embryos to be imaged simultaneously across a range of base temperatures (see Methods). For each condition, we measured the durations *P*_meas_ of successive cleavage stages and compared them with the effective period *P*_eff_, calculated from the cell cycle periods at the two temperatures *T*_+_ and *T*_−_ under constant-temperature conditions.

**Fig. 3.**
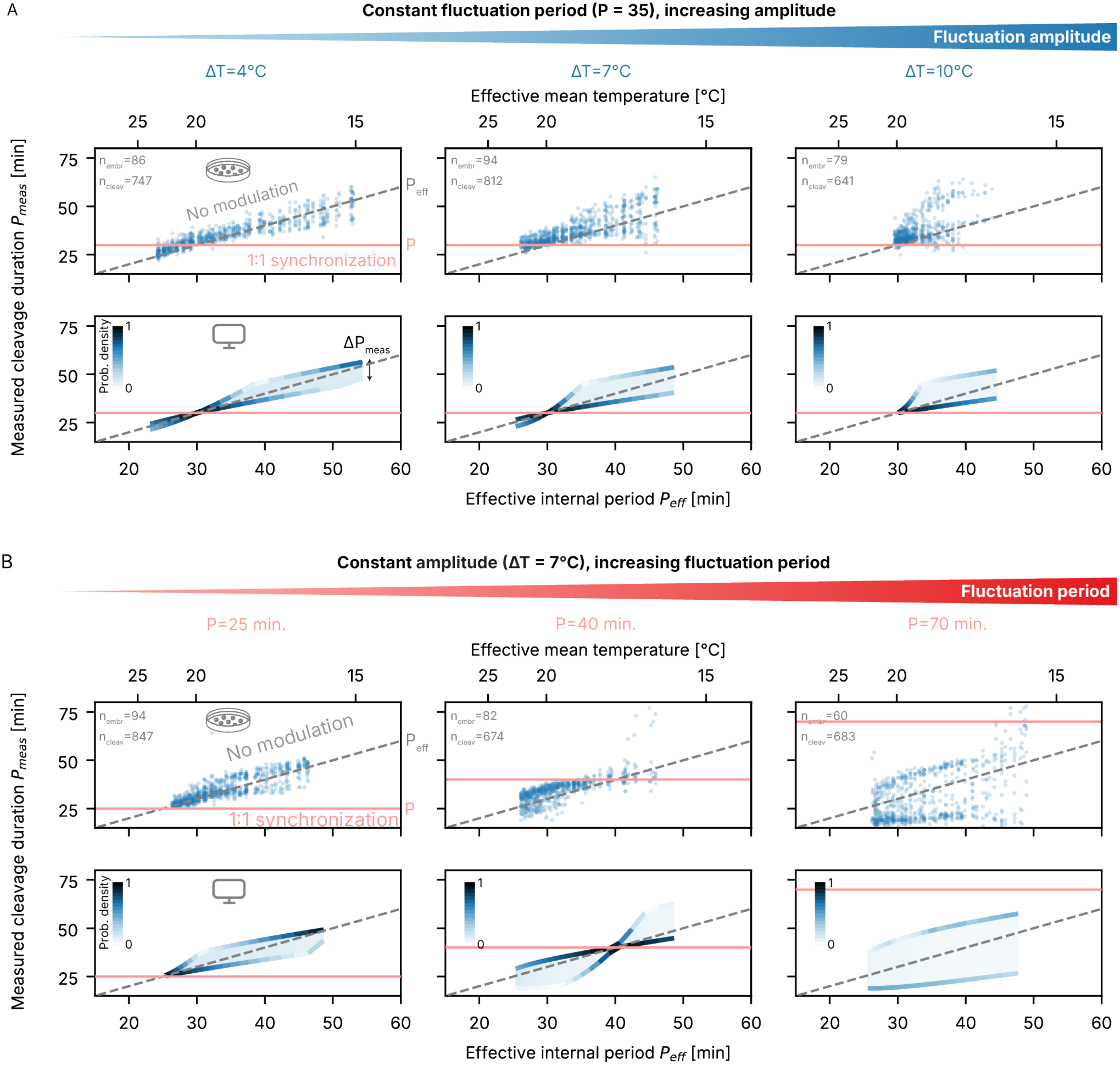
Periodic temperature modulation produces quasiperiodic cleavage dynamics in intact embryos. (A) Top: Measured cleavage-stage durations under periodic temperature modulation with a fixed external period *P* = 35 min and increasing programmed amplitude Δ*T*_set_. For each panel, multiple embryos were imaged in parallel across a range of base temperatures *T*_0_. All events are plotted against the effective division period, defined as the harmonic mean of the cell cycle periods at the warm and cold temperatures: 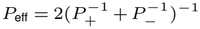. We calculated the periods *P*_±_ from a fit to the cleavage period-temperature curve for embryos developing at a constant temperature (Supplementary Fig. S10). Bottom: Predicted distributions of measured cell cycle periods *P*_meas_ from the reduced phase oscillator model without additional phase shifts, Δ_±_(*θ*) = 0, using temperature-dependent phase velocities *ω*_±_ = 2*π*/*P*_±_(*T*_±_). The only experimental input in the model is the temperature dependence of the cell cycle period, determined from independent constant-temperature control measurements (Supplementary Fig. S10). For each value of *P*_eff_, the predicted probability density of *P*_meas_ is shown along the vertical axis. These distributions are the sum of δ-peaks at the minimum and maximum possible measured periods, plotted as thick lines, and a uniform contribution in between these values (Supplementary Note 3). (B) The same plots as in (A) but for a fixed modulation amplitude Δ*T*_set_ and varying external modulation period *P*. Additional experiments for *Xenopus laevis* embryos, including independent replicates and other modulation conditions are shown in Supplementary Figs. S11, S12. The same experiment was also repeated for *Danio rerio* embryos (Supplementary Fig. S13). The raw data and code to reproduce these plots and simulations can be found in *(30)*.

In the absence of temperature modulation, we expect the measured cell cycle periods to follow *P*_meas_ = *P*_eff_. Under periodic modulation, quasiperiodic dynamics would instead produce a distribution of shorter and longer cell cycle periods around *P*_eff_, whereas phase locking would result in a fixed relationship between the cell cycle period and the external modulation period *P* . Across the investigated conditions, we observed considerable variation in cleavage-stage durations, without clear evidence of robust phase locking (Fig. 3A,B). Instead, the measurements showed distributions and characteristic patterns consistent with quasiperiodic dynamics.

We compared these measurements with predictions from the reduced phase oscillator model without phase shifts (*A* = 0). Using the experimentally measured temperature dependence of the unmodulated cell cycle period as its only input (Supplementary Fig. S10), the model reproduced both the distributions of cleavage-stage durations and their variability across the investigated conditions (Fig. 3A,B). No additional phase-response parameters were fitted to the temperature-modulation data. In particular, it captured the characteristic dense branches near the shortest and longest cleavage-stage durations, as well as the dependence of their spread Δ*P*_meas_ on the effective period. These branches arise because the model predicts an accumulation of measured periods near the minimum and maximum possible durations under the applied temperature modulation (Supplementary Note 3). Additional measurements across different modulation amplitudes and mean base temperatures showed similarly good agreement with the model predictions (Supplementary Figs. S11, S12). These results support predominantly quasiperiodic cleavage dynamics in intact *Xenopus* embryos under the conditions tested. However, they do not exclude small phase shifts at temperature transitions or the possibility of synchronization under other conditions.

To investigate whether these findings extend to other vertebrate embryos, we also examined early cleavage dynamics in zebrafish (*Danio rerio*) under periodic temperature modulation (Supplementary Fig. S13). Similar to *Xenopus*, zebrafish embryos showed changes in cleavage timing and cell cycle durations consistent with quasiperiodic dynamics, without clear evidence of robust synchronization with the external temperature fluctuations, even at the largest modulation amplitudes tested (Supplementary Fig. S14). These observations suggest that quasiperiodic responses to periodic temperature fluctuations are not restricted to *Xenopus* embryos.

### Cell cycle oscillations in cell-free *Xenopus laevis* extracts synchronize to periodic temperature fluctuations

We next investigated the response of cell cycle oscillations to periodic temperature modulation in cell-free *Xenopus laevis* egg extracts. These extracts retain the cytoplasmic machinery driving cell cycle oscillations while removing much of the structural complexity and potential additional regulation present in intact embryos (31). They also allow fluorescent reporters to be introduced and cell cycle dynamics to be continuously monitored in quasi-two-dimensional compartments (32–35). We therefore prepared cycling extracts encapsulated in water-in-oil droplets, which were imaged using time-lapse fluorescence microscopy in a temperature-controlled chamber (Fig. 4A).

**Fig. 4.**
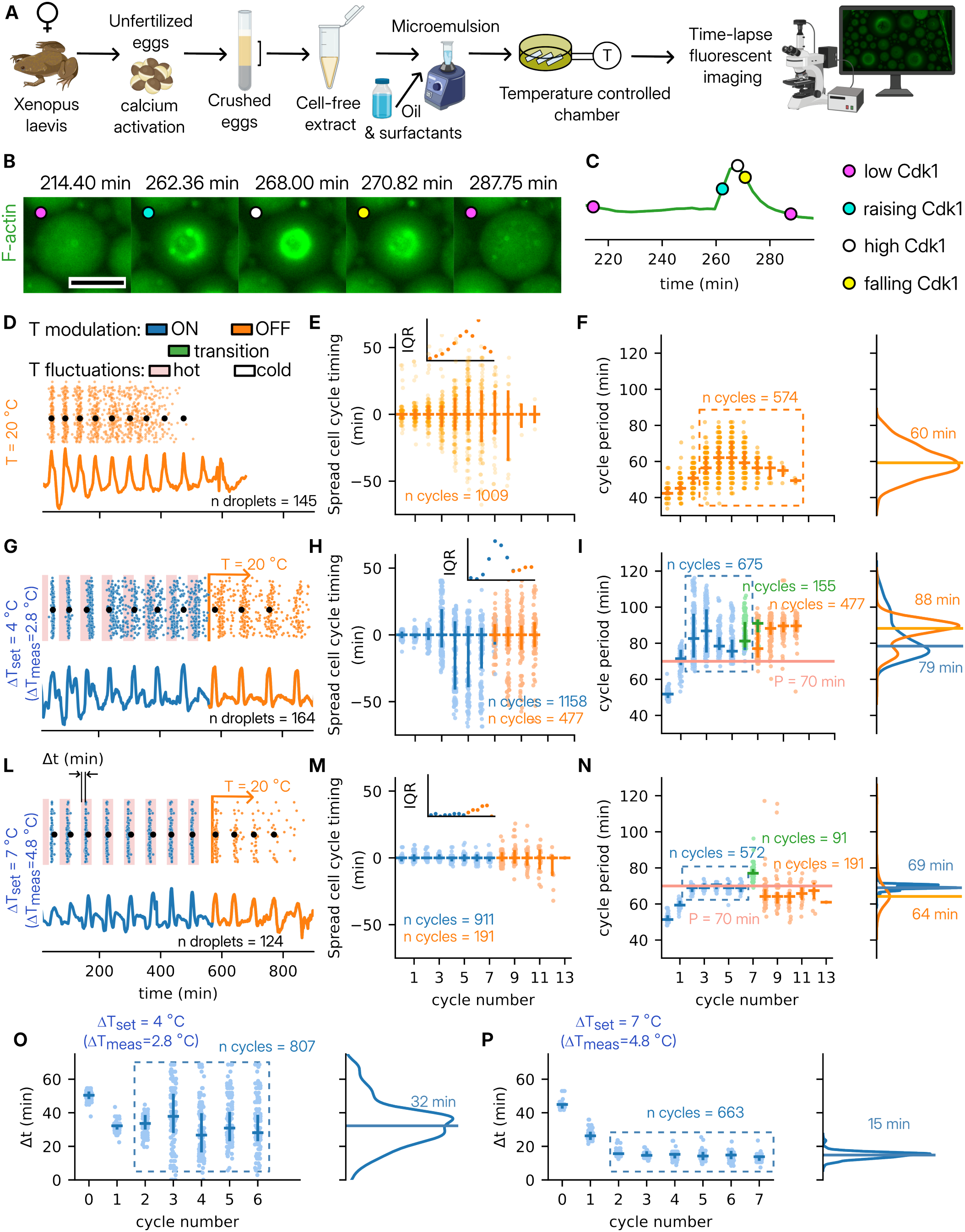
Cell cycle oscillations in cell-free *Xenopus laevis* extracts synchronize to periodic temperature fluctuations. (A) Sketch of the experimental protocol for the preparation and imaging of droplets of *Xenopus laevis* cell-free extracts. (B) Example of F-actin dynamics in *Xenopus laevis* cycling extract droplets. F-actin self-organizes into circular rings which contract periodically in each mitotic phase (scale bar: 100 μm). MTs are also present in the droplet; an example of MT dynamics is shown in Supplementary Fig. S16A–B. (C) F-actin fluorescence signal corresponding to the droplet shown in panel B. Peaks associated with F-actin contractions are identified and used to determine cell cycle oscillation periods. (D–N) Panels D–F show droplets maintained at a constant temperature of *T*_0_ = 20 °C, panels G–I show droplets subjected to set temperature fluctuations of Δ*T*_set_ = 4 °C, and panels L–N show droplets subjected to fluctuations of Δ*T*_set_ = 7 °C. Temperature fluctuations were applied around a set base temperature of *T*_0_ = 20 °C, with a period of *P* = 70 min (measured temperature profiles are shown in Supplementary Fig. S15). The corresponding measured temperature ranges in the surrounding mineral oil were approximately 17–22 °C (Δ*T*_meas_ = 2.8 °C) and 15–24 °C (Δ*T*_meas_ = 4.8 °C), respectively. Panel D provides the color code: blue indicates data acquired under temperature fluctuations, orange indicates data acquired at a constant temperature of *T*_0_ = 20 °C, and green indicates cell cycle periods measured during the transition between fluctuating and constant temperature conditions. Pink and white shaded regions in panels G and L indicate the warm and cold phases, respectively. (D,G,L) Timing of F-actin contractions. Each row represents an individual droplet, and black dots indicate contraction timings corresponding to the F-actin signals plotted at the bottom of each panel. (E,H,M) Spread of cell cycle timing, expressed as the difference between the timing of each individual cell cycle event and the median timing across droplets of the corresponding oscillation. Data are presented as the median and IQR (Q1–Q3). Insets show the evolution of the IQR over successive cell cycle oscillations. (F,I,N) Cell cycle periods across successive oscillations, presented as the median and IQR (Q1–Q3). Pink lines in panels I and N indicate the period of the temperature fluctuations. Kernel density estimation (KDE) plots illustrate the data distributions. Horizontal lines indicate the median cell cycle periods under constant and fluctuating temperature conditions. The cell cycle periods in green were measured during the transition between fluctuating and constant temperature conditions. During this transition, the temperature switches from the warm to the cold phases of the temperature modulation, and finally reaches *T*_0_ = 20 °C. These transition cycles experience a temporarily lower average temperature, which likely contributes to their longer durations. (O,P) Delay between temperature modulation and F-actin contraction, calculated for each cell cycle event, as illustrated in panel L. Panel O shows results for Δ*T*_set_ = 4 °C, while panel P shows results for Δ*T*_set_ = 7 °C. Data are presented as the median and IQR (Q1–Q3), together with KDE plots indicating the distributions of the time delays and their medians. For panels F, I, and N–P, KDE plots and medians are calculated after excluding the initial oscillations, during which the cell cycle period has not yet stabilized under either constant or fluctuating temperature conditions.

In extracts with intact F-actin and microtubules (MTs), F-actin self-organized into rings that periodically contracted during mitosis (Fig. 4B,C, Supplementary Movies 3, 4, 5). These contractions, together with the periodic assembly and disassembly of interphase MTs asters (Supplementary Movies 3, 4, 5), reflect cytoskeletal changes associated with successive cell cycles. Entry into mitosis is driven by increasing Cdk1 activity, while Cdk1 inactivation permits a return to interphase and the reorganization of interphase MTs arrays. We therefore used F-actin contractions and MTs aster dynamics as readouts of cell cycle progression. We also performed complementary experiments in extracts with inhibited F-actin and intact MTs (Supplementary Fig. S16), and in extracts with intact F-actin and inhibited MTs (Supplementary Fig. S17). In extracts with inhibited F-actin, using fluorescently labeled tubulin allowed us to monitor the periodic formation and disassembly of interphase asters (Supplementary Fig. S16A,B).

We first characterized cell cycle oscillations in extracts maintained at a constant temperature of *T*_0_ = 20^*°*^C (Fig. 4D–F; Supplementary Figs. S16C–E, S17C–E). Individual droplets exhibited successive oscillations, with cell cycle periods gradually increasing over time, consistent with previous observations in cycling extracts (33–35). Cell cycle periods stabilized after the initial cycles, with median periods of approximately 60 min (IQR 53.6–64.9 min) for extracts with intact F-actin and MTs (Fig. 4F), 65 min (IQR 62.1–70.5 min) for extracts with inhibited F-actin (Supplementary Fig. S16E), and 50 min (IQR 45.1–53.6 min) for extracts with inhibited MTs (Supplementary Fig. S17E). We then applied periodic temperature modulation using the same temperature-controlled chamber as for the embryo experiments (Fig. 1, Supplementary Figs. S8, S9). The modulation period was fixed at *P* = 70 min, with set amplitudes of Δ*T*_set_ = 4^*°*^C and Δ*T*_set_ = 7^*°*^C around a set base temperature of *T*_0_ = 20^*°*^C. The corresponding temperature fluctuations measured in the mineral oil surrounding the droplets were approximately 17–22^*°*^C (Δ*T*_meas_ = 2.8^*°*^C) and 15–24^*°*^C (Δ*T*_meas_ = 4.8^*°*^C), respectively (Supplementary Fig. S15). The modulation was applied transiently, allowing us to compare cell cycle dynamics during and after the temperature fluctuations (Fig. 4G–N; Supplementary Figs. S16F–M, S17F–M).

Periodic temperature modulation strongly altered the timing of cell cycle oscillations (Fig. 4D,G,L; Supplementary Figs. S16C,F,I, S17C,F,I). Under constant-temperature conditions, the timing of successive oscillations varied considerably between droplets (Fig. 4D; Supplementary Figs. S16C, S17C). With a set temperature modulation of Δ*T*_set_ = 4^*°*^C, the variability in the timing of cell cycle events increased after the first few cell cycles (Fig. 4G; Supplementary Figs. S16F, S17F). In contrast, with a set temperature modulation of Δ*T*_set_ = 7^*°*^C, both F-actin contractions and MTs aster formation events occurred preferentially during the warm phases after the first measured cell cycle event, accompanied by a pronounced reduction in timing variability across droplets (Fig. 4L; Supplementary Figs. S16I, S17I).

To quantify this variability, we examined the timing of each oscillation relative to the median timing across droplets (Fig. 4E,H,M; Supplementary Figs. S16D,G,L, S17D,G,L). The spread in oscillation timings progressively increased under constant-temperature conditions (Fig. 4E; Supplementary Figs. S16D, S17D) and under a set temperature modulation of Δ*T*_set_ = 4^*°*^C (Fig. 4H; Supplementary Figs. S16G, S17G). In contrast, it remained approximately constant under a set temperature modulation of Δ*T*_set_ = 7^*°*^C (Fig. 4M; Supplementary Figs. S16L, S17L). Once the modulation was switched off, this spread increased again, consistent with the loss of phase alignment maintained by the external temperature rhythm.

We then examined how temperature modulation affected the duration of individual cell cycles (Fig. 4I,N; Supplementary Figs. S16H,M, S17H,M). At a set modulation amplitude of Δ*T*_set_ = 7^*°*^C, cell cycle periods initially increased over successive oscillations before gradually approaching the temperature modulation period of *P* = 70 min (Fig. 4N; Supplementary Figs. S16M, S17M), indicating a frequency locking consistent with our model results (Fig. 2F). After stopping the temperature modulation, the oscillations returned toward their unforced dynamics. In contrast, this behavior was not observed at a set modulation amplitude of Δ*T*_set_ = 4^*°*^C, suggesting that this smaller temperature modulation did not produce detectable frequency locking under the investigated conditions.

Finally, we examined the time between a cell cycle event and the timing of the periodic temperature switches, as illustrated in Fig. 4L (Fig. 4O,P; Supplementary Figs. S16N,O, S17N,O). At Δ*T*_set_ = 7^*°*^C, this delay stabilized at around a median of 15 min (IQR 13.6–15.8 min) after a few cycles in extracts with intact F-actin and MTs (Fig. 4P), at 24 min (IQR 22.3–30.1 min) in extracts with F-actin inhibited (Supplementary Fig. S16O), and at 17 min (IQR 15.4–21.1 min) in extracts with MTs inhibited (Supplementary Fig. S17O). Together with the convergence of measured cell cycle periods toward *P* = 70 min, this stable delay time provides evidence of 1:1 phase locking between the cell cycle oscillator and the temperature modulation.

Taken together, these results demonstrate that sufficiently large temperature fluctuations can synchronize cell cycle oscillations in *Xenopus* egg extracts. Successive cell-cycle events become locked to a fixed phase of the temperature cycle, while the measured cell-cycle periods approach the external modulation period. When temperature modulation is switched off, the cell-cycle periods return toward their unforced dynamics, providing further evidence that synchronization is maintained by periodic thermal forcing.

## Discussion

In this work, we investigated how periodic temperature fluctuations affect early embryonic cell cycle dynamics by combining experiments in intact embryos and cell-free egg extracts with mathematical modeling. We found that periodic temperature modulation substantially alters cell cycle timing, giving rise to both quasiperiodic and synchronized dynamics. While intact *Xenopus laevis* and *Danio rerio* embryos predominantly exhibited cleavage patterns consistent with quasiperiodic dynamics, cell-free *Xenopus* egg extracts showed clear synchronization with the external temperature fluctuations (Fig. 5A). Temperature modulation also substantially reduced the spread in cleavage timing across *Xenopus* embryos, already at the first division. This shows that temperature changes can rapidly alter cleavage timing across embryos without requiring stable synchronization over successive cycles. The contrast between embryos and extracts is particularly interesting because both systems share the core biochemical machinery responsible for cell cycle oscillations. Cell-free egg extracts provide a simplified system in which cell cycle dynamics can be studied in the absence of much of the structural and developmental context of an intact embryo. In intact embryos, additional factors may influence how temperature perturbations are translated into changes in cell cycle timing. These could include the spatial organization and localization of cellular components, interactions between blastomeres, and the spatial propagation of cell cycle activity during cleavage. Temperature-dependent changes in cytoskeletal organization may also play a role, as microtubule dynamics are highly sensitive to temperature and can exhibit species-specific thermal adaptations (36). Furthermore, the organization and availability of maternally supplied cell cycle regulators may differ between intact embryos and cell-free extracts. Such factors could modify the response of the cell cycle oscillator to temperature transitions, potentially contributing to the different dynamics observed in the two systems. However, the relative contributions of these mechanisms remain unknown. Our theoretical analysis demonstrates that quasiperiodicity and synchronization can emerge from the same underlying oscillator, depending on the modulation parameters and the magnitude of the phase shifts induced by temperature transitions.

**Fig. 5.**
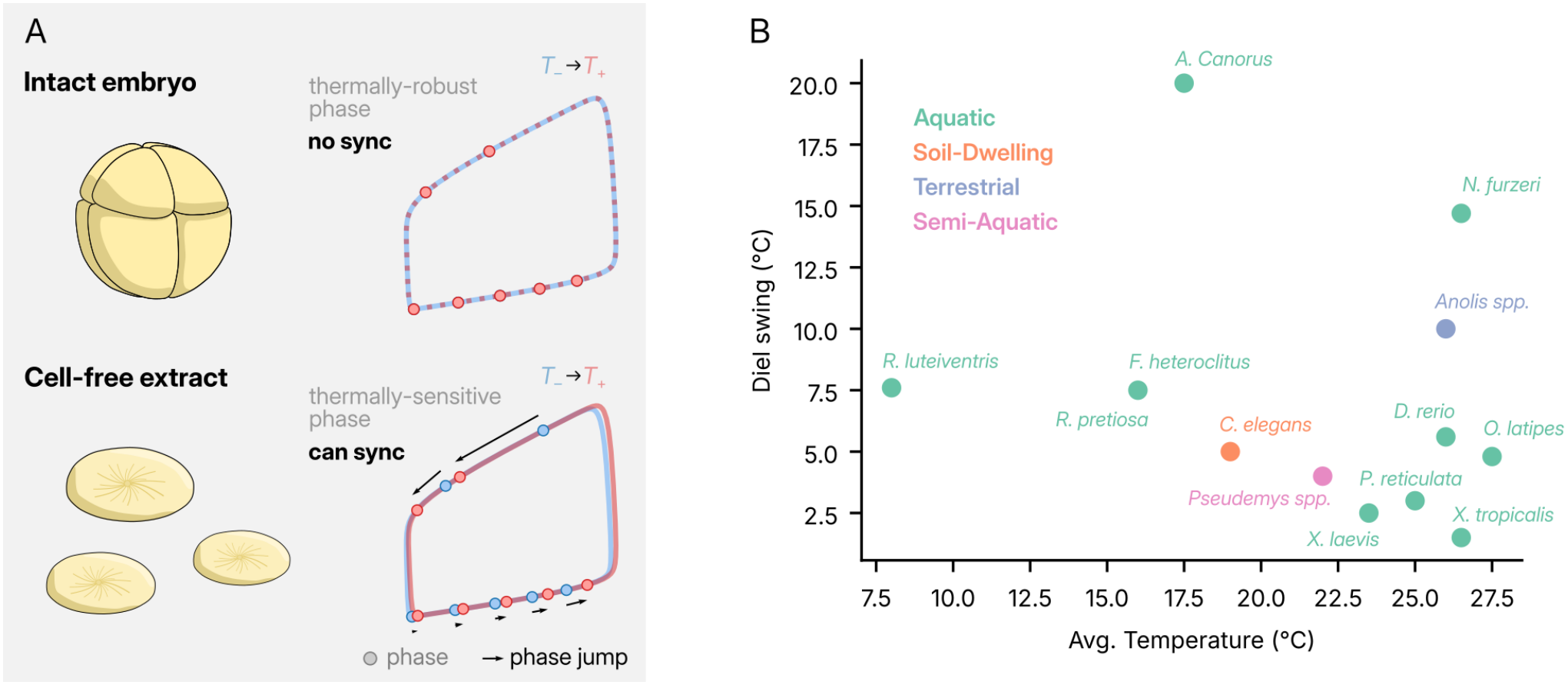
Intact embryos and cell-free extracts respond differently to periodic temperature fluctuations. (A) Schematic illustrating the different responses of intact embryos and cell-free egg extracts to temperature modulation, and a possible explanation based on differences in temperature-induced phase shifts and phase robustness. (B) Diel temperature fluctuations plotted against average habitat temperature for different ectothermic organisms color-coded by the type of natural habitat. Data and references are provided in Table 1.

The absence of robust synchronization in intact *Xenopus* embryos does not necessarily mean that their cell cycle oscillator cannot synchronize with periodic temperature fluctuations. Our theoretical framework predicts that small phase shifts at temperature transitions give rise to narrow synchronization regions, which may be difficult to access within the temperature range tolerated by intact embryos. Interestingly, at the largest modulation amplitude tested (Δ*T* = 10^*°*^C), some measured cleavage periods deviated from the quasiperiodic model predictions (Fig. 3A). These deviations could indicate the onset of higher-order phase locking, potentially in a 2:1 regime, although further experiments are needed to establish this. The stronger synchronization observed in egg extracts may therefore reflect differences in temperature-induced phase shifts or in the accessible forcing conditions, rather than a fundamental difference in the ability of the underlying oscillators to synchronize.

Our theoretical framework suggests a possible trade-off between phase robustness and the ability to synchronize with external temperature fluctuations (Fig. 5A). Increasing the amplitude of the temperature-induced phase shifts Δ_*±*_(*θ*) generally broadens the regions of synchronization (Fig. 2G; Supplementary Note 2C; Supplementary Fig. S3). At the same time, larger phase shifts mean that the oscillator’s internal phase is more sensitive to temperature changes. These shifts arise because temperature affects the underlying limit cycles and their associated isochrons (Supplementary Note 1B; Supplementary Fig. S1). An oscillator that easily synchronizes with periodic temperature fluctuations may therefore also be more sensitive to individual temperature changes or irregular fluctuations. Conversely, an oscillator with smaller phase shifts may better maintain its internal phase under such conditions, even when temperature fluctuations strongly affect its progression rate. This form of phase robustness is distinct from temperature compensation of the oscillator period: temperature can substantially change the rate of phase progression without necessarily inducing large additional phase shifts. The predominantly quasiperiodic cleavage dynamics observed in intact embryos across a broad range of modulation conditions, compared with the synchronization observed in cell-free extracts, suggest that the cell cycle oscillator in intact embryos may be less sensitive to temperature-induced phase shifts. This difference could result from additional regulatory mechanisms in intact embryos that help maintain cell cycle phase under changing temperatures, although direct measurements of phase shifts would be needed to test this explanation.

Our findings can be placed in the broader context of synchronization and phase locking in biological oscillators, including circadian clocks, cell cycle oscillators, and the vertebrate segmentation clock (37–40). Recent experiments have demonstrated that periodic external perturbations can entrain intracellular oscillators, revealing distinct phase-locking regimes, Arnold tongues, and higher-order synchronization, as shown for the vertebrate segmentation clock and the p53 oscillator (41, 42). Mechanistic models of circadian clocks have also shown how specific biochemical regulatory processes can determine the phase shifts induced by external perturbations (43). Moreover, experimentally controlling the relative phase or frequency of signaling oscillations has been shown to influence developmental patterning and cell fate decisions (44, 45). Our findings extend this perspective to early embryonic cell cycles subjected to periodic temperature fluctuations, where the external signal acts by modulating the underlying biochemical reaction rates.

Recent theoretical studies have examined how biochemical regulation and oscillator waveform properties influence temperature compensation and synchronization in biological oscillators (46–48). Unlike the additive forcing commonly considered in classical descriptions of oscillator synchronization (49, 50), temperature modulation acts as a multiparametric perturbation, simultaneously affecting numerous biochemical reaction rates. Because these rates can have different temperature dependencies, temperature changes may alter not only the speed of cell cycle progression but also the geometry of the underlying limit cycles and their associated isochrons. Our mechanistic modeling illustrates how differences in the temperature sensitivities of individual biochemical processes can generate phase shifts at temperature transitions and thereby enable synchronization within specific regions of parameter space. These effects can be captured by a reduced phase oscillator model, despite the complexity of the underlying biochemical network and the multiparametric nature of the perturbation. Using models at different levels of description allows us to identify the dynamical ingredients sufficient to reproduce the observed behavior and investigate how these ingredients can arise from biochemical regulation (51). The reduced and mechanistic descriptions therefore provide complementary insights: the former establishes which dynamical ingredients are sufficient to explain the observed behavior, while the latter illustrates how these ingredients can emerge from biochemical regulation.

Beyond these dynamical mechanisms, an important question is whether temperature-induced changes in cell cycle timing have functional consequences for embryonic development. Although periodic temperature modulation can reduce differences in cleavage timing across embryos, this does not necessarily imply greater developmental robustness. Establishing whether these changes affect subsequent development, survival, or later phenotypic traits will require further investigation.

More generally, our findings highlight that the effects of temperature fluctuations depend not only on their mean and amplitude, but also on how their timescale relates to that of the underlying biological processes. When environmental and intrinsic oscillation periods become comparable, temperature fluctuations can alter the temporal organization of biological rhythms, giving rise to quasiperiodicity or synchronization. The temperature fluctuations encountered by ectothermic organisms vary considerably across habitats (Fig. 5B). Large or deep water bodies can buffer diel temperature changes, whereas shallow ponds and temporary pools may experience much larger fluctuations. However, the temperatures experienced by an organism also depend on its ability to regulate its exposure. Mobile ectotherms may reduce thermal fluctuations by moving between warmer and cooler microhabitats, while other organisms have fewer opportunities to escape changing conditions (4, 52). This distinction is particularly relevant for externally developing embryos, which generally remain at their deposition sites and cannot behaviorally avoid temperature changes in the same way as mobile life stages. Their exposure therefore depends strongly on local conditions, including water depth, shading, substrate, and the degree of thermal buffering (3, 4).

Environmental temperature changes are also not limited to regular diel rhythms. In aquatic habitats, changes in water currents, mixing, or inflows of warmer or colder water can produce relatively rapid temperature shifts. Such events may be particularly relevant to the phase sensitivity of biological oscillators, even when no sustained periodic temperature rhythm is present.

The relatively rapid and regular fluctuations investigated here (periods of approximately 20 − 70 min) were chosen to probe the dynamical interactions between thermal forcing and the cell cycle, rather than to reproduce specific natural temperature regimes. Extending this approach to more realistic conditions, including temperature measurements at egg deposition sites and experiments with individual or irregular temperature changes, could help establish when these mechanisms influence embryonic development in natural environments.

Temperature fluctuations can also affect biological rhythms operating on longer timescales. For example, physiological body temperature rhythms in mammals have been shown to entrain peripheral circadian clocks (53–55). Circadian clocks and cell cycle oscillators can themselves interact through phase locking and more complex nonlinear dynamics (56–58). Temperature fluctuations may therefore influence cell division through different mechanisms depending on their timescale. Relatively rapid fluctuations may act directly on the biochemical processes underlying the cell cycle, as investigated here, whereas diel temperature rhythms may also act indirectly through circadian regulation. Understanding how these direct and indirect mechanisms interact could help establish how environmental temperature variability influences cell division across different timescales.

## Data availability

The experimental datasets and analysis files supporting this study are available through the GITLAB repository (30).

## Code availability

The code used for numerical simulations, data analysis, and figure generation is available through the GITLAB repository (30).

## Author contributions

L.G. conceived the study. N.J.G. performed the experiments on intact embryos and analyzed the corresponding data. N.J.G. and M.B. performed the cell-free egg extract experiments, and M.B. analyzed all extract data. S.J. developed the theoretical framework, performed the mathematical modeling and numerical simulations, and analyzed the model results. N.F. contributed to numerical simulations, data analysis, statistical analysis, and figure preparation. L.B. and E.T. co-supervised N.J.G. and critically reviewed and edited the manuscript. N.F. and L.G. jointly supervised the research and contributed to the interpretation of the experimental and theoretical findings. N.J.G., S.J., M.B., N.F. and L.G. wrote the manuscript, with input and revisions from all authors. All authors reviewed and approved the final manuscript.

## Ethics approval

Adult *Xenopus laevis* and *Danio rerio* were maintained under standard husbandry conditions at the aquatic animal facility of KU Leuven, Gasthuisberg, Belgium. All procedures involving adult animals were approved by the KU Leuven Ethical Committee for Animal Experimentation (project numbers P107/2021 and CMM-164/2026) and conducted in accordance with applicable institutional and regulatory guidelines. Experiments on embryos were performed exclusively at early developmental stages, before they fall within the scope of animal experimentation legislation under EU Directive 2010/63/EU.

## Declaration of generative AI and AI-assisted technologies

During the preparation of this manuscript, the authors used ChatGPT, Claude, Microsoft Copilot, and Grammarly to receive feedback on grammar and writing. All AI-assisted suggestions were reviewed and edited by the authors as appropriate, who take full responsibility for the content of the manuscript.

## Materials and Methods

### Fish maintenance and egg collection

*Danio rerio* of the wild type AB line were kept under standard husbandry conditions in the aquatic animal facility at the KU Leuven, Gasthuisberg, Belgium, in a recirculation system (temperature at 28^*°*^C, pH 7, conductivity 500 *µ*S). Adult fish for breeding were kept in a set up of approximately 6 females and 4 males and placed together for breeding once a week in the evening. The eggs were collected in the morning from the breeding tanks after a 30-min spawning period. Freshly laid eggs were examined under a microscope to confirm fertilization. Fertilized eggs were transferred to standard FET medium containing 2 mM CaCl_2_ *·* 2 H_2_O, 0.5 mM MgSO_4_ *·* 7 H_2_O, 0.75 mM NaHCO_3_, and 0.074 mM KCl and subsequently imaged for the first hours after fertilization (see section **Imaging and analysis of *Xenopus laevis* and *Danio rerio* embryos** below).

### Frog maintenance

*Xenopus laevis* frogs were maintained in a recirculating aquatic system at 20 °C in the aquatic animal facility at KU Leuven, Gasthuisberg, Belgium. Water temperature and quality were regularly monitored by the facility staff (pH 7.4, conductivity 1200 µS). All animal experiments were approved by the KU Leuven Ethical Committee for Animal Experimentation (project numbers P107/2021 and CMM-164/2026).

### Preparation of frogs for egg collection

One week prior eggs collection female *Xenopus laevis* frogs were primed with 75 IU of pregnant mare serum gonadotropin (PMSG; MSD Animal Health). An injection of 400 IU of human chorionic gonadotropin (hCG; MSD Animal Health) was performed 16-18 hours prior to eggs collection to induce ovulation. Frogs were subsequently kept overnight in Egg laying buffer (ELB) containing 100 mM NaCl, 2 mM KCl, 1 mM MgSO_4_ *·* 7 H_2_O, 2.5 mM CaCl_2_ *·* 2 H_2_O, 0.5 mM HEPES, and 0.1 mM EDTA (pH 7.4).

### In vitro fertilization and preparation of *Xenopus laevis* embryos

*Xenopus laevis* embryos were obtained by in vitro fertilization according to the protocol described by Shaidani et al. (59). Male *Xenopus laevis* frogs were euthanized by placing them in 0.1% benzocaine solution for 30 min. Testes were isolated from male *Xenopus laevis* frogs following euthanasia. Successful euthanasia was confirmed by assessing the absence of reflex responses in the supine position. An incision was made through the skin, fascia, and abdominal muscle to access the lower abdominal cavity. The testes were isolated, and residual fat tissue and blood were removed. The isolated testes were stored at 4 °C for up to two weeks in 1*×* Marc’s Modified Ringer’s (MMR) buffer containing 100 mM NaCl, 2 mM KCl, 1 mM MgCl_2_, 2 mM CaCl_2_, 5 mM HEPES, and 0.1 mM EDTA (pH 7.8) supplemented with 10 *µ*g/mL gentamicin. For in vitro fertilization, approximately one-sixth of the testes was transferred into a 1.5-mL microcentrifuge tube containing 1 mL of 1*×* MMR. The tissue was mechanically disrupted using a microcentrifuge pestle to prepare a sperm suspension. Freshly laid eggs were collected from female frogs by gentle squeezing and transferred into a Petri dish. Residual liquid was removed before the sperm suspension was added directly to the eggs using a Pasteur pipette. The eggs were gently distributed into a monolayer. After 2–3 min, 0.1*×* MMR was added to activate the sperm. Successful fertilization was assessed approximately 15 min later by observing egg rotation. The jelly coat on the eggs was removed 1 h after fertilization by incubating the eggs in a 2% (w/v) cysteine solution prepared in 1*×* Xenopus buffer (XB) salts containing 100 mM KCl, 1 mM MgCl_2_, 0.1 mM CaCl_2_ for no longer than 4 min while gently swirling the Petri dish. The dejellied eggs were examined under a stereo-microscope (Zeiss, Stemi 508) and transferred to Petri dishes containing agarose stamps or to the temperature gradient device. Image recording started 1.5 h after fertilization, shortly before the onset of the first cell division. Temperature control started simultaneously with the recording.

### Imaging and analysis of *Xenopus laevis* and *Danio rerio* embryos

Embryonic development was recorded using a Zeiss Axio Zoom light microscope under brightfield illumination, with images acquired at 1-min intervals. The total recording duration varied between experiments to capture the early cleavage stages until the blastula stage. The images were saved as `.czi` files. The timing of each cleavage event was manually determined by reviewing the recordings and subsequently used for further analysis.

### Preparation of cycling *Xenopus* egg extract

Cycling *Xenopus laevis* egg extract was prepared as previously described (34, 60), following the protocol by Murray (31). Freshly laid eggs were collected in the morning and rinsed with deionized water. The jelly coats were removed by incubating the eggs in a 2% (w/v) cysteine solution prepared in 1*×* XB salts for no longer than 5 min. The dejellied eggs were washed with 0.2*×* MMR and activated for 2 min with calcium ionophore (0.5 *µ*g/mL in 0.2 × MMR; A23187, Sigma-Aldrich). Following activation, the eggs were washed with 1*×* XB buffer containing 100 mM KCl, 1 mM MgCl_2_, 0.1 mM CaCl_2_, 50 mM sucrose, and 1 mM HEPES (pH 7.7) and subsequently with 1*×* XB buffer supplemented with the protease inhibitors leupeptin, pepstatin, and chymostatin (each at a final concentration of 10 *µ*g/mL; Sigma-Aldrich). For actin inhibited extracts, cytochalasin B (10 *µ*g/mL; Sigma-Aldrich) was also added. Cytochalasin B inhibits actin polymerization and prevents gelation-contraction of the extract (61). The activated eggs were transferred to an ultracentrifuge tube, and packed by centrifugation (1000 RPM for 1 min, 2000 RPM for 30 s). Excess water was removed with a glass Pasteur pipette to obtain undiluted extracts. The eggs were then crushed by ultracentrifugation in an Optima XPN-90 ultracentrifuge (Beckman Coulter) at 16,000*×*g and 2 °C for 10 min. The cytoplasmic fraction was collected using a syringe fitted with a needle. To improve optical transparency, the extract was clarified twice by centrifugation at 16,000*×*g and 2 °C for 8 min. Following each clarification, protease inhibitors (leupeptin, pepstatin, chymostatin) were added at a concentration of 10 *µ*g/mL. To obtain extracts with F-actin inhibited, cytochalasin B was also added following each clarification step at a concentration of 10 *µ*g/mL.

### Extract supplements

Fluorescence-labeled reporters were added to the extract to visualize cell cycle dynamics via time lapse fluorescence microscopy. Fluorescence-labeled tubulin from porcine brain (HiLyte Fluor^™^488; Cytoskeleton, Inc) was added to the extract at the final concentration of 1 *µ*M. SPY650-FastAct^™^ (Cytoskeleton, Inc) was used to visuialize F-actin at a final dilution of 1*×*.

### Temperature control and modulation

Periodic temperature fluctuations were generated using custom-built Peltier-controlled devices compatible with live imaging. For the experiments shown in Figs. 1 and 4, S16, S17, S18, Petri dishes were placed on a custom metal block whose temperature was controlled using a Peltier element. A thermistor embedded in the block near the Petri dish provided feedback for temperature control, while a second thermistor placed directly in the medium was used to measure the temperature experienced by the samples. The programmed temperature alternated between *T*_+_ = *T*_0_ + Δ*T* and *T*_−_ = *T*_0_ − Δ*T* with period *P* . The measured medium temperature changed more gradually than the programmed square-wave profile because of finite heating and cooling times (Fig. 1C; Supplementary Figs. S7 and S15).

For the experiments shown in Fig. 3, we used a separate Peltier-controlled temperature-gradient chamber similar to the one in (9), in which independently controlled heating and cooling blocks established a temperature gradient across the imaging region. This allowed embryos at different positions to be exposed simultaneously to different mean temperatures while undergoing periodic temperature modulation. The experimental temperatures were characterized using thermistors positioned along the chamber.

### Microscopy data acquisition and temperature modulation

Water-in-oil microemulsions containing *Xenopus laevis* egg extracts were generated according to the setup described by Guan et al. (32). A mixture of extract and HFE 7500 fluorinated oil with RAN 2 % w/v fluorosurfactants (RAN Biotechnologies) was vortexed to obtain a microemulsion of water-in-oil droplets. The vibration speed and duration (5 s) was adjusted to obtain droplets with an equivalent diameter in the range of 70 to 300 *µ*m. For imaging, the droplets were loaded in Teflon-coated glass capillaries (VitroCom) prepared as described in (32). The capillaries were placed in a glass-bottom petri dish (50 mm, uncoated, Mattek) and covered with heavy mineral oil (Sigma-Aldrich). The capillaries (VitroCom) had a height of 100 *µ*m. Droplets with a diameter higher than 100 *µ*m resulted squeezed in a pancake shape. All droplets were simplified as 2D objects circles. Multipoint time-lapse microscopy data were acquired with a Leica TCS SPE confocal fluorescence microscope equipped with a 5*×* objective in epifluorescence mode. Images were recorded with multiple fluorescent channels (L5, Y5) at an acquisition interval of 1-3 minutes for 20 h. Experiments without temperature modulation were performed at room temperature (*T* = 20^*°*^C). In the case of temperature modulation, fluctuations of Δ*T* = 7^*°*^C or Δ*T* = 4^*°*^C around a constant medium temperature of *T*_0_ = 20^*°*^C were applied with a period of *P* = 70*min*. Temperature modulation was applied for 9 h, after which the droplets were imaged under room temperature conditions. Microscopy time-lapse recordings were saved in the Leica Image File (`.lif`) format. These were imported in `Python`, where the image stacks were saved as separate `.tiff` files per positions and time point using the `readlif` and `tifffile Python` packages for `.lif` and `.tiff` files respectively.

### Processing and analysis of egg-extract microscopy imaging

Microscopy data were analyzed to obtain time-resolved reporter intensities for different intracellular processes in each individual droplet. The pipeline for data analysis involves three phases: (i) image segmentation and droplet tracking, (ii) transformation of images into kymographs and time series, and (iii) cell cycle quantification. A detailed overview is given below.

### Image segmentation and droplets tracking

Microscopy `.tiff` images were segmented using a Cellpose 2.0 algorithm for droplet detection (62). This algorithm offers flexibility, providing a range of built-in models for detecting cellular and subcellular objects, as well as the ability to annotate new data and train custom models based on existing pre-trained ones. Specifically, a pre-trained `cyto2` model has been used for the segmentation of droplets using the images recorded with the L5 channel (i.e., the MTs images). Given the considerable amount of collected data, we used custom `Python` scripts based on the `serialcellpose` plugin for Napari (63, 64) to automatically segment data folders. Features of the detected droplets (e.g., coordinates, roundness, area, equivalent diameter, etc.) were automatically obtained through the `serialcellpose` plugin and saved as `.csv` files for each image. Finally, custom code based on the intersection-over-union (IoU) metric was used for tracking the detected droplets.

### MT and F-actin time series acquisition

To visualize and quantify spatiotemporal dynamics, we computed radial kymographs for MTs and F-actin fluorescence, assuming all droplets remain circular and preserve radially symmetric cytoplasmic self-organization. We isolated each tracked droplet using its segmentation mask and cropped it to its bounding box. Because of unavoidable small variations in droplet shape throughout the experiment, we ensured a consistent spatial domain that contained all radial positions within the droplet at every time point by limiting the analysis radius to half of the minimal equivalent droplet diameter, or the droplet radius *R*, measured for each droplet at each time point. Concentric annuli *A*_*r*_ centered on the bounding box were defined with an inner radius *r* and an outer radius *r* + Δ*r*, where Δ*r* =5 pixels, and *r* was sampled every 2 pixels. For each annulus, the mean intensity of all droplet pixels contained within the ring was computed, excluding background pixels outside the segmentation mask:

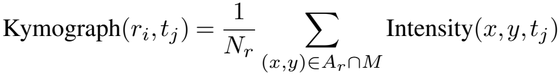

where *N*_*r*_ is the total number of pixels in the annulus, i.e., *N*_*r*_ = |*A*_*r*_ *∩ M* |, with *M* being the droplet mask. Repeating this calculation over all radii and frames generated radial kymographs—two-dimensional arrays of radially averaged pixel intensity resolved on the (radius, time) domain.

To analyze the periodicity of cycling in cell-free extracts, we computed the following time series from generated kymographs:

- *MT polymerization time series*. In cell-free extracts, large-scale polymerization of the MTs aster, starting from the droplet’s center and radiating outward, indicates the beginning of each cell cycle. Because the reporter stains tubulin in both polymerized and depolymerized forms, the total tubulin fluorescence inside the droplet remains nearly constant over time. To overcome this limitation and quantify periodic changes in MTs polymerization, we first transformed the MTs intensity kymograph into a density kymograph

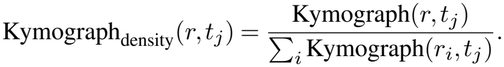

Then, the time series of MTs polymerization was computed from the density kymograph by averaging it in the central region limited by the droplet half-radius, i.e., *r ∈* (0, *R/*2)

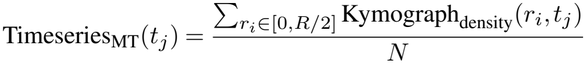

where *N* = (*R/*2)*/*Δ*r* is the number of pixels in the half kymograph.
- *F-actin time series in the droplet center*. In cell-free extracts with intact actin, each cell cycle ends with the formation of a polymerized actin ring at the droplet periphery, followed by its contraction toward the droplet center. To track the timing of periodic actin contractions, we used a similar strategy — averaging stain fluorescence in the droplet’s inner region and capturing the moment when the contracting ring reaches the center. Because F-actin was stained with SPY650-FastAct^™^ (Cytoskeleton, Inc.), which binds only to polymerized actin and yields images with much lower background intensity than MTs, computing F-actin time series did not require density transformation and proceeded as follows

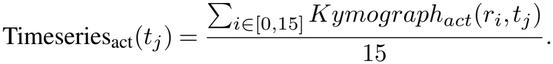

Here, we adjusted the inner-region boundary from half the radius (*R/*2) to 15 pixels from the center to improve F-actin signal.

### Cell cycle quantification

MTs and F-actin time series were used to identify cell cycle events and quantify their duration by tracking the distance between them. The time series were detrended using a local weighted regression in a floating window of width *w* = 20 frames for MTs and of width *w* = 10 frames for F-actin, and peaks corresponding to cell cycle events were identified with the `find_peaks` function from the `scipy.signal` package. The duration of the *n*^*th*^ cell cycle (min) was measured either from MTs or F-actin time series as the time difference between the consecutive peaks, *n* and (*n* + 1). Each cell cycle is associated with its respective cycle number *n* = 0, 1, 2, 3, … and starting time, i.e., time of the first peak detection (min).

### Statistical analyses

In this study, data variability is presented as medians and IQR (Q1–Q3). Respective sample sizes *n*_samp_ are reported in figure panels when appropriate.

To characterize bimodality of the distributions, visually deviating from a unimodal form, we used excess kurtosis *g*_2_ and the bimodality coefficient (BC) (65), which combines skewness *g*_1_ and excess kurtosis *g*_2_

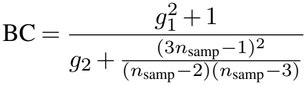

and scores between 0 and 1. A unimodal distribution is characterized by *g*_2_ *∼* 0 and BC *∼* 0.33, whereas an apparently bimodal one by *g*_2_ *∼* −1.35 and BC *∼* 0.61. Values falling in between are classified as weak bimodality. Weakly and apparently bimodal distributions were characterized by fitting a 2-component Gaussian Mixture model with respective means and standard deviations using `scikit-learn` package for `Python`.

### Mathematical modeling

#### Cell cycle as a reduced phase oscillator

This model reduces the cell cycle progression to a position, or a phase *θ*(*t*), of a point rotating on a unit circle at a constant, but temperature-sensitive, angular velocity *ω*(*T* ) inverse to the internal cell cycle period

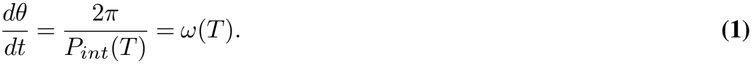

According to previous work (7, 13), the temperature-performance curve of the cell-cycle period, as well as many other biological processes governed by large regulatory networks, are well-described by the quadratic exponential functional form:

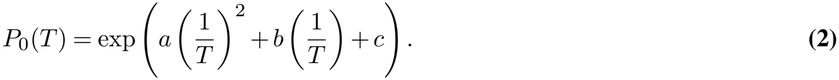

By fitting Eq. (2) to experimentally measured temperature-performance curves for the cell cycle period, we provide exact cell-division timings to our simplified model at a constant temperature (Supplementary Fig. S10).

#### Two-temperature phase oscillator

We model periodic temperature fluctuations as square-wave perturbations that switch between high *T*_+_ and low *T*_−_ temperatures:

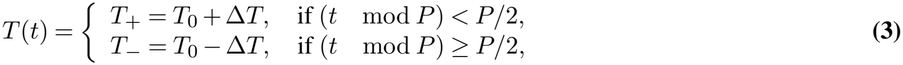

where *T*_0_, Δ*T*, and *P* are the base temperature, temperature amplitude, and fluctuations period, respectively (as depicted in Fig. 1C). The temperature swings cause periodic modulation of the angular velocity, accelerating rotations of the phase oscillator at high temperature *T*_+_, and slowing them down at low temperature *T*_−_, such that *ω*_+_ = 2*π/P* (*T*_+_) *> ω*_−_ = 2*π/P* (*T*_−_). From applying the phase reduction formalism at each of the two temperatures, it follows that jumps in temperature will additionally cause phase jumps (Supplementary Note 1B). We quantify these by the periodic phase jump functions Δ_*±*_(*θ*):

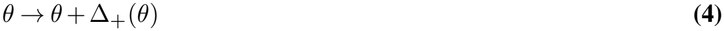

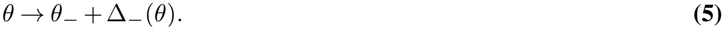

In our description we assume that the jump functions only depend on the current phase. This approximation is reasonable whenever *P* is large as compared to the relaxation time of the underlying nonlinear dynamical system to its limit cycle. For a given dynamical system with stable limit cycle, the jump functions can be computed numerically (see Fig. 2I and Supplementary Note 4B).

#### ODE model of the Cdk1-Cyclin B regulatory network

For a more detailed description of the temperature-sensitive cell cycle regulation, we used the mechanistic model of the core Cdk1-Cyclin B network (20). This model considers two interacting variables: the total concentration of Cyclin B (*x*) and the concentration of active Cdk1-Cyclin B (*y*) complex.

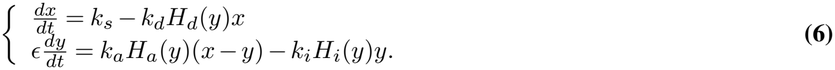

Here, the constants *k*_*j*_ are rates and the functions *H*_*j*_(*x*) are rising and falling Hill functions, representing an increase or decrease in activity of protein *j* in response to changes in *x*:

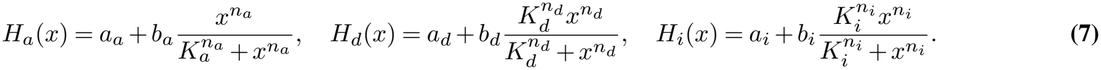

The parameters *a*_*j*_, *b*_*j*_, *n*_*j*_, and *K*_*j*_ denote the basal activity, maximum increase in activity, Hill coefficient, and activation threshold, respectively. The Hill function *H*_*d*_ captures the degradation of Cyclin B by the APC/C complex, leading to a negative feedback loop. The Hill functions *H*_*a*_ and *H*_*i*_ describe the effect of the activator protein Cdc25 and inhibitor protein Wee1 on the Cdk1-Cyclin B complex and introduce bistability in the *y*-variable (Fig. 2H). We add temperature dependence to the model by introducing an Arrhenius law for the rates:

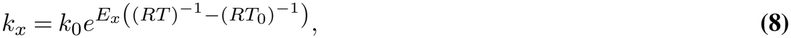

where *T*_0_ is a reference temperature at which *k*_0_ is known (9). Parameter values and a comparison to the reduced phase oscillator are given in Supplementary Note 4.

## Bibliography

1. IPCC. Climate change 2023: Synthesis report. Technical report, Intergovernmental Panel on Climate Change, Geneva, Switzerland, 2023.

2. Diego P. Vázquez, Ernesto Gianoli, William F. Morris, and Francisco Bozinovic. Ecological and evolutionary impacts of changing climatic variability. Biological Reviews, 92(1):22–42, 2017. doi: 10.1111/brv.12216.

3. M. D. Massey and J. A. Hutchings. Thermal variability during ectotherm egg incubation: A synthesis and framework. Journal of Experimental Zoology Part A: Ecological and Integrative Physiology, 335(1):59–71, 2021. doi: 10.1002/jez.2400.

4. Ben J. Kefford, Cameron K. Ghalambor, Beatrice Dewenter, N. Le Roy Poff, Jane Hughes, Jollene Reich, and Ross Thompson. Acute, diel, and annual temperature variability and the thermal biology of ectotherms. Global Change Biology, 28(23):6872–6888, 2022. doi: 10.1111/gcb.16453.

5. Clayton W. Stocker, Stephanie M. Bamford, Miki Jahn, Geoffrey P. F. Mazué, Amanda K. Pettersen, Daniel Ritchie, Alexander M. Rubin, Daniel W. A. Noble, and Frank Seebacher. The effect of temperature variability on biological responses of ectothermic animals—a meta-analysis. Ecology Letters, 27(9):e14511, 2024. doi: 10.1111/ele.14511.

6. Jess J. Bourn and Michael W. Dorrity. Degrees of freedom: Temperature’s influence on developmental rate. Current Opinion in Genetics & Development, 85:102155, 2024. doi: 10.1016/j.gde.2024.102155.

7. Simen Jacobs, Federico Vazquez, Nikita Frolov, and Lendert Gelens. Beyond arrhenius: Nonlinear and negative temperature scaling of biological rates from multi-step mechanisms. PRX Life, 4: 023016, 2026. doi: 10.1103/q2hs-jrvt.

8. Maria L. Begasse, Mark Leaver, Francisco Vazquez, Stephan W. Grill, and Anthony A. Hyman. Temperature dependence of cell division timing accounts for a shift in the thermal limits of C. elegans and C. briggsae. Cell Reports, 10(5):647–653, 2015. doi: 10.1016/j.celrep.2015.01.006.

9. Jan Rombouts, Franco Tavella, Alexandra Vandervelde, Connie Phong, James E. Jr. Ferrell, Qiong Yang, and Lendert Gelens. Mechanistic origins of temperature scaling in the early embryonic cell cycle. Nature Communications, 16:8045, 2025. doi: 10.1038/s41467-025-62918-0.

10. Joseph Crapse, Nishant Pappireddi, Meera Gupta, Stanislav Y. Shvartsman, Eric Wieschaus, and Martin Wühr. Evaluating the Arrhenius equation for developmental processes. Molecular Systems Biology, 17(8):e9895, 2021. doi: 10.15252/msb.20209895.

11. Hanieh Falahati, Woonyung Hur, Stefano Di Talia, and Eric Wieschaus. Temperature-induced uncoupling of cell cycle regulators. Developmental Biology, 470:147–153, 2021. doi: 10.1016/j.ydbio.2020.11.010.

12. Simen Jacobs, Julian B. Voits, Nikita Frolov, Ulrich S. Schwarz, and Lendert Gelens. Understanding the temperature response of biological systems: Part i—phenomenological descriptions and microscopic models. Current Opinion in Systems Biology, 44:100577, 2026. doi: 10.1016/j.coisb.2026.100577.

13. Julian B. Voits and Ulrich S. Schwarz. The generic temperature response of large biochemical networks. PRX Life, 3(4):043011, 2025. doi: 10.1103/PRXLife.3.043011.

14. Gabriella Martini and Hernan Garcia. Temperature variation drives coordinated scaling of temporal and dynamic features of transcription in embryonic development. bioRxiv, 2023. doi: 10.1101/2023.08.09.552666. Preprint.

15. Michael W. Dorrity, Lauren M. Saunders, Madeleine Duran, Sanjay R. Srivatsan, Eliza Barkan, Dana L. Jackson, Sydney M. Sattler, Brent Ewing, Christine Queitsch, Jay Shendure, David W. Raible, David Kimelman, and Cole Trapnell. Proteostasis governs differential temperature sensitivity across embryonic cell types. Cell, 186(23):5015–5027.e12, 2023. doi: 10.1016/j.cell.2023.10.013.

16. Sapna Chhabra, Victoria Mochulska, Carina B. Vibe, Anubhuti Anushree, Kristina S. Stapornwongkul, Thomas Thumberger, Joachim Wittbrodt, Paul François, and Alexander Aulehla. Cycles upon cycles—temperature scaling of medaka development. Proceedings of the National Academy of Sciences, 123(41):e2619120123, 2026. doi: 10.1073/pnas.2619120123.

17. Albert Goldbeter. A minimal cascade model for the mitotic oscillator involving cyclin and cdc2 kinase. Proceedings of the National Academy of Sciences, 88:9107–9111, 1991.

18. Béla Novák and John J. Tyson. Modeling the cell division cycle: M-phase trigger, oscillations, and size control. Journal of Theoretical Biology, 165(1):101–134, 1993. doi: 10.1006/jtbi.1993.1179.

19. Jr. Ferrell, James E., Tony Yu-Chen Tsai, and Qiong Yang. Modeling the cell cycle: Why do certain circuits oscillate? Cell, 144(6):874–885, 2011. doi: 10.1016/j.cell.2011.03.006.

20. Qiong Yang and Jr. Ferrell, James E. The Cdk1–APC/C cell cycle oscillator circuit functions as a time-delayed, ultrasensitive switch. Nature Cell Biology, 15(5):519–525, 2013. doi: 10.1038/ncb2737.

21. Pedro Parra-Rivas, Daniel Ruiz-Reynés, and Lendert Gelens. Cell cycle oscillations driven by two interlinked bistable switches. Molecular Biology of the Cell, 34:ar56, 2023. doi: 10.1091/mbc.E22-11-0527.

22. Simen Jacobs, Julian B. Voits, Nikita Frolov, Ulrich S. Schwarz, and Lendert Gelens. Understanding the temperature response of biological systems: Part ii—network-level mechanisms and emergent dynamics. Current Opinion in Systems Biology, 44:100578, 2026. doi: 10.1016/j.coisb.2026.100578.

23. Noriyuki Satoh. ‘metachronous’ cleavage and initiation of gastrulation in amphibian embryos. Development, Growth & Differentiation, 19(2):111–117, 1977. doi: 10.1111/j.1440-169X.1977.00111.x.

24. Elze C. Boterenbrood, Jennifer M. Narraway, and Koki Hara. Duration of cleavage cycles and asymmetry in the direction of cleavage waves prior to gastrulation in xenopus laevis. Wilhelm Roux’s Archives of Developmental Biology, 192:216–221, 1983. doi: 10.1007/BF00848652.

25. Nicolas Olivier, Miguel A. Luengo-Oroz, Louise Duloquin, Emmanuel Faure, Thierry Savy, Israël Veilleux, Xavier Solinas, Delphine Débarre, Paul Bourgine, Andrés Santos, Nadine Peyriéras, and Emmanuel Beaurepaire. Cell lineage reconstruction of early zebrafish embryos using label-free nonlinear microscopy. Science, 329(5994):967–971, 2010. doi: 10.1126/science.1189428.

26. Graham A. Anderson, Lendert Gelens, Julie C. Baker, and James E. Jr. Ferrell. Desynchronizing embryonic cell division waves reveals the robustness of Xenopus laevis development. Cell Reports, 21(1):37–46, 2017. doi: 10.1016/j.celrep.2017.09.017.

27. Nikhil Mishra, Yuting Irene Li, Edouard Hannezo, and Carl-Philipp Heisenberg. Geometry-driven asymmetric cell divisions pattern cell cycles and zygotic genome activation in the zebrafish embryo. Nature Physics, 22(1):139–150, 2026. doi: 10.1038/s41567-025-03122-1.

28. Arthur T. Winfree. The Geometry of Biological Time, volume 12 of Interdisciplinary Applied Mathematics. Springer New York, New York, NY, 2001. ISBN 9781441931962 9781475734843. doi: 10.1007/978-1-4757-3484-3.

29. Arkady Pikovsky, Michael Rosenblum, and Jürgen Kurths. Synchronization: A Universal Concept in Nonlinear Sciences. Cambridge University Press, 1 edition, October 2001. ISBN 9780521533522 9780521592857 9780511755743. doi: 10.1017/CBO9780511755743.

30. Nicole Goede, Simen Jacobs, Martina Boiardi, Luc Brendonck, Eli Thoré, Nikita Frolov, and Lendert Gelens. Gitlab repository. https://gitlab.kuleuven.be/gelenslab/publications/2026_goede_synchronization.git, 2026.

31. Andrew W. Murray. Cell cycle extracts. In Methods in Cell Biology, volume 36, pages 581–605. Academic Press, 1991. doi: 10.1016/S0091-679X(08)60298-8.

32. Ye Guan, Zhengda Li, Shiyuan Wang, Patrick M. Barnes, Xuwen Liu, Haotian Xu, Minjun Jin, Allen P. Liu, and Qiong Yang. A robust and tunable mitotic oscillator in artificial cells. eLife, 7:e33549, 2018. doi: 10.7554/eLife.33549.

33. Gembu Maryu and Qiong Yang. Nuclear-cytoplasmic compartmentalization of cyclin B1–Cdk1 promotes robust timing of mitotic events. Cell Reports, 41(13):111870, 2022. doi: 10.1016/j.celrep.2022.111870.

34. Liliana Piñeros, Nikita Frolov, Daniel Ruiz-Reynés, Aleyde Van Eynde, Gabriel Cavin-Meza, Rebecca Heald, and Lendert Gelens. The nuclear-cytoplasmic ratio controls the cell-cycle period in compartmentalized frog egg extract. Current Biology, 35(18):4426–4441, 2025. doi: 10.1016/J.CUB.2025.07.075.

35. Shiyuan Wang, Liam Yourston, Gembu Maryu, Yeonghoon Kim, Derek Walker, Usha Kadiyala, and Qiong Yang. Energy-precision trade-off in mitotic oscillators revealed by atp modulation in artificial cells. bioRxiv, 2026. doi: 10.64898/2026.03.02.709190.

36. Luca Troman, Ella de Gaulejac, Abin Biswas, Jennifer Stiens, Benno Kuropka, Carolyn A. Moores, and Simone Reber. Mechanistic basis of temperature adaptation in microtubule dynamics across frog species. Current Biology, 35(3):612–628.e6, 2025. doi: 10.1016/j.cub.2024.12.022.

37. Mathias L. Heltberg, Sandeep Krishna, Leo P. Kadanoff, and Mogens H. Jensen. A tale of two rhythms: Locked clocks and chaos in biology. Cell Systems, 12(4):291–303, 2021. doi: 10.1016/j.cels.2021.03.003.

38. Christine Ho, Laurent Jutras-Dubé, Michael L. Zhao, Gregor Mönke, István Z. Kiss, Paul François, and Alexander Aulehla. Nonreciprocal synchronization in embryonic oscillator ensembles. Proceedings of the National Academy of Sciences, 121(36):e2401604121, 2024. doi: 10.1073/pnas.2401604121.

39. Nica Gutu, Malthe S. Nordentoft, Marlena Kuhn, Carolin Ector, Marie Möser, Anna-Marie Finger, Mathias Spliid Heltberg, Mogens Høgh Jensen, Ulrich Keilholz, Achim Kramer, Hanspeter Herzel, and Adrián E. Granada. Circadian coupling orchestrates cell growth. Nature Physics, 21:768–777, 2025. doi: 10.1038/s41567-025-02838-4.

40. Marta del Olmo, Carolin Ector, and Hanspeter Herzel. Time after time – circadian clocks through the lens of oscillator theory. FEBS Letters, 600(6):808–836, 2026. doi: 10.1002/1873-3468.70257.

41. Paul Gerald Layague Sanchez, Victoria Mochulska, Christian Mauffette Denis, Gregor Mönke, Takehito Tomita, Nobuko Tsuchida-Straeten, Yvonne Petersen, Katharina F. Sonnen, Paul François, and Alexander Aulehla. Arnold tongue entrainment reveals dynamical principles of the embryonic segmentation clock. eLife, 11:e79575, 2022. doi: 10.7554/eLife.79575.

42. Alba Jiménez, Alessandra Lucchetti, Mathias S. Heltberg, Liv Moretto, Carlos Sanchez, Ashwini Jambhekar, Mogens H. Jensen, and Galit Lahav. Entrainment and multi-stability of the p53 oscillator in human cells. Cell Systems, 15:956–968, 2024. doi: 10.1016/j.cels.2024.09.001.

43. Jacob Bellman, Jae Kyoung Kim, Sookkyung Lim, and Christian I. Hong. Modeling reveals a key mechanism for light-dependent phase shifts of Neurospora circadian rhythms. Biophysical Journal, 115(6):1093–1102, 2018. doi: 10.1016/j.bpj.2018.07.029.

44. Katharina F. Sonnen, Volker M. Lauschke, Jun Uraji, Hannah J. Falk, Yvonne Petersen, Moritz C. Funk, Mathieu Beaupeux, Paul François, Christoph A. Merten, and Alexander Aulehla. Modulation of phase shift between wnt and notch signaling oscillations controls mesoderm segmentation. Cell, 172(5):1079–1090.e12, 2018. doi: 10.1016/j.cell.2018.01.026.

45. Sonja D. C. Weterings, Hiromune Eto, Jan-Daniël de Leede-Scheven, Amir Giladi, Jooske L. Monster, M. E. Hoekstra, W. F. Beijk, E. J. M. Liefting, K. B. van den Anker, Jacco van Rheenen, Alexander van Oudenaarden, and Katharina F. Sonnen. Frequency encoding regulates cell type composition in the small intestine. Science, 394(6821):eadt1928, 2026. doi: 10.1126/science.adt1928.

46. Hang-Hyun Jo, Yeon Jeong Kim, Jae Kyoung Kim, Mathias Foo, David E. Somers, and Pan-Jun Kim. Waveforms of molecular oscillations reveal circadian timekeeping mechanisms. Communications Biology, 1(1):207, November 2018. ISSN 2399-3642. doi: 10.1038/s42003-018-0217-1.

47. Haochen Fu, Chenyi Fei, Qi Ouyang, and Yuhai Tu. Temperature compensation through kinetic regulation in biochemical oscillators. Proceedings of the National Academy of Sciences, 121(21): e2401567121, 2024. ISSN 0027-8424, 1091-6490. doi: 10.1073/pnas.2401567121.

48. Shingo Gibo, Teiji Kunihiro, Tetsuo Hatsuda, and Gen Kurosawa. Waveform distortion for temperature compensation and synchronization in circadian rhythms: An approach based on the renormalization group method. PLOS Computational Biology, 21(7):e1013246, 2025. ISSN 1553-7358. doi: 10.1371/journal.pcbi.1013246.

49. Robert Adler. A study of locking phenomena in oscillators. Proceedings of the IRE, 34(6):351–357, 1946. doi: 10.1109/JRPROC.1946.229930.

50. Arkady Pikovsky, Michael Rosenblum, and Jürgen Kurths. Synchronization: A Universal Concept in Nonlinear Sciences, volume 12 of Cambridge Nonlinear Science Series. Cambridge University Press, 2001. ISBN 9780521592857.

51. Lendert Gelens, Alejandro Fábregas-Tejeda, Grant Ramsey, Sylvia Wenmackers, and Bart Smeets. Simulating is not always understanding, 2026.

52. Lauren K Neel, Michael L Logan, Daniel J Nicholson, Christina Miller, Albert K Chung, Inbar Maayan, Zach Degon, Madeline DuBois, John David Curlis, Quinn Taylor, et al. Habitat structure mediates vulnerability to climate change through its effects on thermoregulatory behavior. Biotropica, 53(4):1121–1133, 2021.

53. Steven A. Brown, Gottlieb Zumbrunn, Fabienne Fleury-Olela, Nicolas Preitner, and Ueli Schibler. Rhythms of mammalian body temperature can sustain peripheral circadian clocks. Current Biology, 12(18):1574–1583, 2002. doi: 10.1016/S0960-9822(02)01145-4.

54. Ethan D. Buhr, Seung-Hee Yoo, and Joseph S. Takahashi. Temperature as a universal resetting cue for mammalian circadian oscillators. Science, 330(6002):379–385, 2010. doi: 10.1126/science.1195262.

55. Camille Saini, Jörg Morf, Markus Stratmann, Pascal Gos, and Ueli Schibler. Simulated body temperature rhythms reveal the phase-shifting behavior and plasticity of mammalian circadian oscillators. Genes & Development, 26(6):567–580, 2012. doi: 10.1101/gad.183251.111.

56. Céline Feillet, Peter Krusche, Filippo Tamanini, et al. Phase locking and multiple oscillating attractors for the coupled mammalian clock and cell cycle. Proceedings of the National Academy of Sciences, 111(27):9828–9833, 2014. doi: 10.1073/pnas.1320474111.

57. Jonathan Bieler, Rosamaria Cannavo, Kyle Gustafson, Cedric Gobet, David Gatfield, and Felix Naef. Robust synchronization of coupled circadian and cell cycle oscillators in single mammalian cells. Molecular Systems Biology, 10:739, 2014. doi: 10.15252/msb.20145218.

58. Colas Droin, Eric R. Paquet, and Felix Naef. Low-dimensional dynamics of two coupled biological oscillators. Nature Physics, 15:1086–1094, 2019. doi: 10.1038/s41567-019-0598-1.

59. Nikko-Ideen Shaidani, Sean McNamara, Marcin Wlizla, and Marko E. Horb. Obtaining Xenopus laevis embryos. Cold Spring Harbor Protocols, 2021(3), 2021. doi: 10.1101/pdb.prot106211.

60. Felix E. Nolet, Alexandra Vandervelde, Arno Vanderbeke, Liliana Piñeros, Jeremy B. Chang, and Lendert Gelens. Nuclei determine the spatial origin of mitotic waves. eLife, 9:e52868, 2020. doi: 10.7554/eLife.52868.

61. Christine M. Field, Martin Wühr, Graham A. Anderson, Hao Yuan Kueh, Devin Strickland, and Timothy J. Mitchison. Actin behavior in bulk cytoplasm is cell cycle regulated in early vertebrate embryos. Journal of Cell Science, 124(12):2086–2095, 2011. doi: 10.1242/jcs.082263.

62. Marius Pachitariu and Carsen Stringer. Cellpose 2.0: how to train your own model. Nature Methods, 19(12):1634–1641, 2022.

63. Nicholas Sofroniew, Talley Lambert, Grzegorz Bokota, Juan Nunez-Iglesias, Peter Sobolewski, Andrew Sweet, Lorenzo Gaifas, Kira Evans, Alister Burt, Draga Doncila Pop, Kevin Yamauchi, Melissa Weber Mendonça, Genevieve Buckley, Wouter-Michiel Vierdag, Loic Royer, Ahmet Can Solak, Kyle I. S. Harrington, Jannis Ahlers, Daniel Althviz Moré, Oren Amsalem, Ashley Anderson, Andrew Annex, Peter Boone, Jordão Bragantini, Matthias Bussonnier, Clément Caporal, Jan Eglinger, Andreas Eisenbarth, Jeremy Freeman, Christoph Gohlke, Kabilar Gunalan, Hagai Har-Gil, Mark Harfouche, Volker Hilsenstein, Katherine Hutchings, Jessy Lauer, Gregor Lichtner, Ziyang Liu, Lucy Liu, Alan Lowe, Luca Marconato, Sean Martin, Abigail McGovern, Lukasz Migas, Nadalyn Miller, Hector Muñoz, Jan-Hendrik Müller, Christopher Nauroth-Kreß, David Palecek, Constantin Pape, Eric Perlman, Kim Pevey, Gonzalo Peña-Castellanos, Andrea Pierré, David Pinto, Jaime Rodríguez-Guerra, David Ross, Craig T. Russell, James Ryan, Gabriel Selzer, MB Smith, Paul Smith, Konstantin Sofiiuk, Johannes Soltwedel, David Stansby, Jules Vanaret, Pam Wadhwa, Martin Weigert, Jonas Windhager, Philip Winston, and Rubin Zhao. napari: a multi-dimensional image viewer for python, September 2024.

64. G. Witz and P. Sobolewski. Napari-serial cell pose, 2025.

65. Roland Pfister, Katharina A Schwarz, Markus Janczyk, Rick Dale, and Jonathan B Freeman. Good things peak in pairs: a note on the bimodality coefficient. Frontiers in psychology, 4:700, 2013.

66. M. Høgh Jensen, Per Bak, and Tomas Bohr. Complete Devil’s Staircase, Fractal Dimension, and Universality of Mode-Locking Structure in the Circle Map. Physical Review Letters, 50(21): 1637–1639, May 1983. ISSN 0031-9007. doi: 10.1103/PhysRevLett.50.1637.

67. JF López-Olmeda and FJ Sánchez-Vázquez. Thermal biology of zebrafish (danio rerio). Journal of Thermal Biology, 36(2):91–104, 2011.

68. Rowena Spence, Gabriele Gerlach, Christian Lawrence, and Carl Smith. The behaviour and ecology of the zebrafish, danio rerio. Biological reviews, 83(1):13–34, 2008.

69. Martin Reichard. The evolutionary ecology of african annual fishes. Annual fishes: Life history strategy, diversity, and evolution, pages 133–158, 2015.

70. Alessandro Cellerino, Dario R Valenzano, and Martin Reichard. From the bush to the bench: the annual nothobranchius fishes as a new model system in biology. Biological Reviews, 91(2):511–533, 2016.

71. Martina Api, Piera Biondi, Ike Olivotto, Eva Terzibasi, Alessandro Cellerino, and Oliana Carnevali. Effects of parental aging during embryo development and adult life: the case of nothobranchius furzeri. Zebrafish, 15(2):112–123, 2018.

72. Akihiro Shima and Hiroshi Mitani. Medaka as a research organism: past, present and future. Mechanisms of development, 121(7-8):599–604, 2004.

73. Yuji Ishikawa. Medakafish as a model system for vertebrate developmental genetics. Bioessays, 22(5):487–495, 2000.

74. Mami Shimmura, Tomoyuki Taniguchi, Ryosuke Kotatsu, and Atsushi Ishii. Effect of farmers’ water management on water temperature changes in paddy area with independent irrigation and drainage canal settings. Japan Agricultural Research Quarterly: JARQ, 52(3):241–248, 2018.

75. Takashi Iwamatsu. Stages of normal development in the medaka oryzias latipes. Mechanisms of development, 121(7-8):605–618, 2004.

76. Patricia M Schulte. Responses to environmental stressors in an estuarine fish: Interacting stressors and the impacts of local adaptation. Journal of Thermal Biology, 32(3):152–161, 2007.

77. Nann A Fangue, Milica Mandic, Jeffrey G Richards, and Patricia M Schulte. Swimming performance and energetics as a function of temperature in killifish fundulus heteroclitus. Physiological and Biochemical Zoology, 81(4):389–401, 2008.

78. Karen G Burnett, Lisa J Bain, William S Baldwin, Gloria V Callard, Sarah Cohen, Richard T Di Giulio, David H Evans, Marta Gómez-Chiarri, Mark E Hahn, Cindi A Hoover, et al. Fundulus as the premier teleost model in environmental biology: opportunities for new insights using genomics. Comparative Biochemistry and Physiology Part D: Genomics and Proteomics, 2(4):257–286, 2007.

79. Ross D Breckels and Bryan D Neff. The effects of elevated temperature on the sexual traits, immunology and survivorship of a tropical ectotherm. Journal of Experimental Biology, 216(14): 2658–2664, 2013.

80. Gideon Johannes Everson. Reproductive biology of the African clawed frog, Xenopus laevis. PhD thesis, North-West University, 2006.

81. Hannan R Malik, Gabriel E Bertolesi, and Sarah McFarlane. Trpm8 thermosensation in poikilotherms mediates both skin colour and locomotor performance responses to cold temperature. Communications biology, 6(1):127, 2023.

82. EM Mbokane, J Theron, and WJ Luus-Powel. Diversity of parasites from xenopus laevis (amphibia: Pipidae) and their seasonal rate of infection in selected habitats in the limpopo province, south africa. Helminthologia, 57(3):252–267, 2020.

83. Anthony Herrel and Camille Bonneaud. Temperature dependence of locomotor performance in the tropical clawed frog, xenopus tropicalis. Journal of Experimental Biology, 215(14):2465–2470, 2012.

84. Julia Stojak. The proposal for monitoring of xenopus tropicalis (gray, 1864) in west africa. Folia Pomeranae Universitatis Technologiae Stetinensis. Agricultura, Alimentaria, Piscaria et Zootechnica, 66(2 (367)), 2023.

85. Mustafa K Khokha, Christina Chung, Erika L Bustamante, Lisa WK Gaw, Kristin A Trott, Joanna Yeh, Nancy Lim, Jennifer CY Lin, Nicola Taverner, Enrique Amaya, et al. Techniques and probes for the study of xenopus tropicalis development. Developmental dynamics: an official publication of the American Association of Anatomists, 225(4):499–510, 2002.

86. Robert A Sanford, Joanne C Chee-Sanford, and Wendy H Yang. Diurnal temperature variation in surface soils: an underappreciated control on microbial processes. Frontiers in microbiology, 15: 1423984, 2024.

87. Hinrich Schulenburg and Marie-Anne Félix. The natural biotic environment of caenorhabditis elegans. Genetics, 206(1):55–86, 2017.

88. Zachary A Siders, Theresa A Stratmann, Calandra N Turner Tomaszewicz, Andrew D Walde, and Eric C Munscher. Somatic growth and maturity for four species of river cooter including pseudemys concinna suwanniensis, p. nelsoni, p. peninsularis, and p. texana. Biology, 12(7):965, 2023.

89. Alexa L Lindauer, Paul A Maier, and Jamie Voyles. Daily fluctuating temperatures decrease growth and reproduction rate of a lethal amphibian fungal pathogen in culture. BMC ecology, 20(1):18, 2020.

90. Kelly R McAllister and Heather Q White. Oviposition ecology of the Oregon spotted frog at Beaver Creek, Washington. Washington Department of Fish and Wildlife, 2001.

91. Evelyn L Bull and Jay F Shepherd. Water temperature at oviposition sites of rana luteiventris in northeastern oregon. Western North American Naturalist, pages 108–113, 2003.

