## Supplemental figures and notes for "Periodic temperature fluctuations alter the timing and duration of embryonic cell cycles"

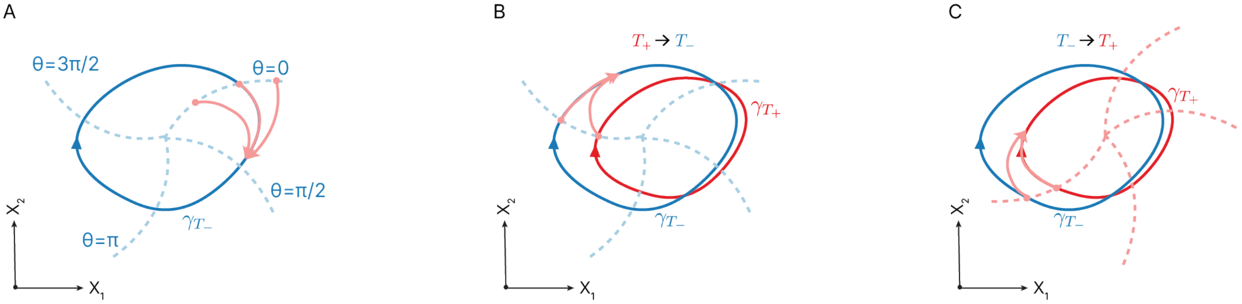


**Fig. S1. Phase reduction from isochrons.** (A) Isochrons (dotted lines) are points in the phase space that have the same asymptotic phase. In other words: trajectories from initial values that lie on the same isochron asymptotically end up turning around the limit cycle (full lines) together. (B) If $T_+ \rightarrow T_-$ a trajectory that previously was lying on $\gamma_{T_+}$, now asymptotically converges to the $\gamma_{T_-}$ limit cycle. The instantaneous phase is determined by the value of the $\gamma_{T_-}$ isochron that crosses $\gamma_{T_+}$ at the point of switching. (C) Reverse of (B), If $T_- \rightarrow T_+$ trajectories that previously were lying on $\gamma_{T_-}$, now converge to $\gamma_{T_+}$.

#### Supplementary Note 1: Phase reduction of a two-temperature oscillator

In our experiments, we study the temperature scaling of the embryonic cell cycle by measuring the time intervals between well-defined recurrence events: cell cleavages in living embryos or peaks in F-actin/MTs fluorescence intensities in cell-free extract. To analyze the dynamical properties of these time intervals we don't need a full nonlinear description of the cell cycle oscillator, but can instead work in the phase reduction formalism (28, 29). This note sketches how this works, first at a fixed temperature and then for our specific setup where we alternate between two fixed temperatures (Fig. 1B,C).

**A. Phase reduction at a single temperature.** Suppose we start from a $n$-dimensional dynamical system

$$\dot{\mathbf{X}} = \mathbf{F}_T(\mathbf{X}), \tag{1}$$

with $\mathbf{X} \in \mathbb{R}^n$ and where $\mathbf{F}_T : \mathbb{R}^n \rightarrow \mathbb{R}^n$ defines a temperature-dependent vector field. Assume this system has a periodic limit cycle solution $\gamma_T$ with period $P_{int}(T)$. Then for points $\mathbf{X}_\gamma \in \gamma_T$ on the limit cycle, one needs only one coordinate to specify the state of the system. We choose this coordinate $\theta(\mathbf{X}_\gamma)$ as $2\pi$-periodic phase which increases with a constant velocity as the limit cycle is traversed:

$$\dot{\theta}(\mathbf{X}_\gamma) = \omega(T) \equiv \frac{2\pi}{P_{int}(T)}. \tag{2}$$

If we furthermore assume that $\gamma_T$ is a stable limit cycle, then points $\mathbf{X}$ within $\mathbb{R}^n$ which lie in the basin of attraction of $\gamma$ will asymptotically converge towards $\gamma_T$. For these points one can also define an asymptotic phase $\theta(\mathbf{X})$ as the phase of the state $\mathbf{X}_\gamma$ on the limit cycle, which has the same asymptotic time evolution as $\mathbf{X}$.

$$\dot{\theta}(\mathbf{X}) = \omega(T). \tag{3}$$

All points with the same asymptotic phase are said to lie on an isochron (see Fig. S1A). In the end, this means we have reduced the $n$-dimensional dynamical system to a one-dimensional phase equation in the entire basin of attraction of $\gamma_T$. There is still a gauge degree of freedom left as we can shift $\theta$ by a constant along the limit cycle. We will from here on use this freedom to set $\theta = 0$ at the recurrence event on the limit cycle we have experimental access to (that is: cell cleavages or peaks in fluorescence intensities). We call $P_{meas}$ the measured time between two subsequent recurrence events. At a constant temperature, $P_{meas}$ is constant and equal to the internal period, as we get from the definitions that

$$2\pi = \int_0^{P_{meas}} \dot{\theta} dt = \frac{P_{meas} 2\pi}{P_{int}(T)} \implies P_{meas} = P_{int}(T). \tag{4}$$

Next, one can study how the phase equation Eq. (3) changes when the vector field $\mathbb{F}_T$ is perturbed, for example by varying the temperature $T$. For large perturbations it is customary to work with phase response curves which describe how $\theta(\mathbf{X})$ shifts due to an applied stimulus. For weakly periodic forcing, one can utilize the phase reduction formalism to derive an Adler-like equation and study synchronization. However, in our experimental setup the system switches discretely between two temperatures that are not necessarily close to each other. Therefore, we will take a different and more direct route to analyze its temperature response. However, we remark that it is probably possible to recover the same dynamics in terms of phase response curves (PRC's), or to derive an effective Adler equation when the amplitude of the temperature oscillations is low and the temperature signal is continuous (see e.g., (29) Chapter 7).

**B. Combining phase reductions at two-temperatures.** Now we develop the phase reduction of the oscillator in Eq. (1) when it is subjected to a square-wave temperature profile that alternates between two temperatures $T_-$ and $T_+$ with period $P$ (see Fig. 1C). For mathematical simplicity we rescale time $t \to \tilde{\phi} = t2\pi/P$ such that the external forcing is $2\pi$-periodic:

$$T(\tilde{\phi}) = \left\{ \begin{array}{ll} T_+, & \text{if } 0 \leq \tilde{\phi} < \pi \mod 2\pi, \\ T_-, & \text{if } \pi \leq \tilde{\phi} < 2\pi \mod 2\pi. \end{array} \right. \tag{5}$$

We will also call $\phi = \tilde{\phi} \mod 2\pi$ the phase of the external modulation.

At both temperatures $T_\pm$, we assume that Eq. (1) has an asymptotically stable limit cycle $\gamma_T$ with period $P_{int}(T)$. Furthermore it assumes that the limit cycle paths $\gamma_{T_\pm}$ of each of these limit cycles lie entirely within the basin of attraction of the other limit cycle. Using the phase-reduction formalism we can now at each temperature assign a phase $\theta$ to each point in the basin of attraction of the limit cycle that increases uniformly with the external phase:

$$\frac{d\theta(\mathbf{X})}{d\phi} = \Omega_\pm = \frac{P}{P_{int}(T_\pm)} \quad \text{for } T = T_\pm. \tag{6}$$

We note that $\Omega_\pm$ gives the phase velocity in units of $\phi$, instead of in units of $t$, leading to $P$ entering the expression. Furthermore we set $\theta = 0$ at the observable recurrence event at both temperatures. This connects the two phase reductions across temperatures.

When temperature is constant one arrives to the following linear dynamics for $\theta$

$$\frac{d\theta(\phi)}{d\phi} = \omega(\phi) = \left\{ \begin{array}{ll} \Omega_+, & \text{if } 0 < \phi < \pi, \\ \Omega_-, & \text{if } \pi < \phi < 2\pi. \end{array} \right. \tag{7}$$

However, we still have to deal with the temperature jumps which will introduce nonlinearities in the model. In the multi-dimensional description of the oscillator, whenever temperature jumps from $T_+$ to $T_-$, a point $\mathbf{X} \in \gamma_{T_+}$, will now in general no longer lie on $\gamma_{T_-}$ (Fig. S1B,C). Yet, since the domain is restricted to the basin of attraction of $\gamma_{T_-}$, $\mathbf{X}$ will still lie on an isochron of $\gamma_{T_-}$. As a result we can associate a new asymptotic phase to this point from the phase reduction at $T_-$. In general, it will deffer from the phase from the previous phase at $T_+$, thus in the trajectory $\theta$ will discretely jump to a new value. We characterize these phase jumps when $T_\pm \to T_\mp$ by the functions $\Delta_\pm(\mathbf{X})$. When at the moment of jumping $\mathbf{X} \in \gamma_{T_\pm}$ (or very close), these functions depend (by approximation) only on the phase that parametrizes the position along the limit cycle (Fig. S1B,C). Thus, if the system has enough time after each temperature jump to relax back to the new limit cycle before the temperatures switches, the following jump dynamics arise:

$$\begin{aligned} \theta(\phi = 0+) &= \theta(\phi = 0-) + \Delta_+(\theta), \\ \theta(\phi = \pi+) &= \theta(\phi = \pi-) + \Delta_-(\theta), \end{aligned} \tag{8}$$

where we have redefined $\Delta_\pm(\theta)$ to be a function of the asymptotic phase $\theta \in [0, 2\pi)$ instead of $\mathbf{X} \in \mathbb{R}^n$ (Fig. 2B,C).

For a given system of differential equations Eq. (1), and chosen temperatures $T_\pm$ one can compute $\Delta_+(\theta)$ and $\Delta_-(\theta)$ by computing how the isochrons of $\gamma_{T_\pm}$ cross the other limit cycle $\gamma_{T_\mp}$. In the accompanying notebooks of this paper (30) we implement an algorithm to do this numerically. In Fig. 2I we apply this algorithm to compute the jump functions of a temperature-dependent cell cycle oscillator model.

Together, Eq. (7) and Eq. (8) give a phase-reduced version of the dynamics of the full multidimensional system Eq. (1). The benefit is that all nonlinearities are pushed to the functions $\Delta_+(\theta)$ and $\Delta_-(\theta)$. This description is exact in the limit $P \to \infty$ and a very good approximation as long as $P$ is large compared to the relaxation timescale of the limit cycles (as quantified by the inverse of the largest nonzero Lyapunov exponent). The next step is to study how $P_{meas}$ depends on $P$ and $\Delta_\pm(\theta)$ in this simplified description.

#### Supplementary Note 2: Dynamics of the two-temperature oscillator

This section analyzes the dynamics of $P_{meas}$, the time between two recurrence events, in a two-temperature phase oscillator.

**A. Poincaré map.** A useful tool to study the relation between $P$ and $P_{meas}$ is the Poincaré map. To build this map we regard the oscillator in Eq. (7) and Eq. (8) as a two-dimensional dynamical system that follows a trajectory in the toric $(\theta, \phi)$-space.

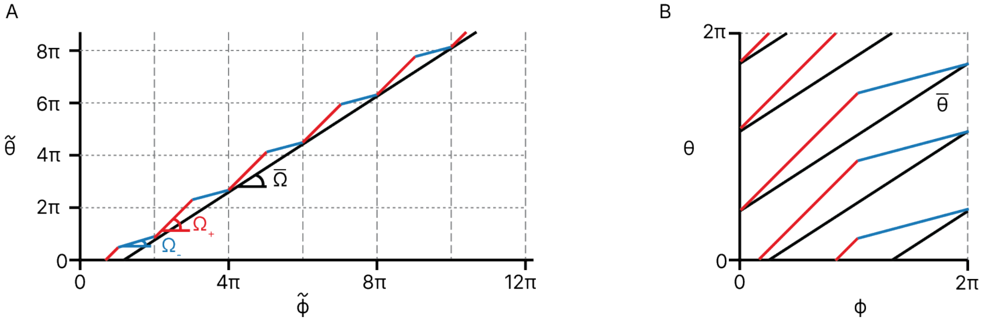


**Fig. S2. Phase flow of the quasiperiodic $\Delta_{\pm}(\theta) = 0$ two-temperature oscillator.** (A) Flow in the lifted coordinates $\tilde{\phi}, \tilde{\theta} \in \mathbb{R}$. Red: hot (fast) phase. Blue: cold (slow) phase. Black: averaged trajectory from Eq. (13). (B) Flow on the torus $\mathbb{T}^2$ in function of the $2\pi$-periodic coordinates $\phi, \theta \in [0, 2\pi)$. We remark that the Poincaré map in Fig. S3A can be construced from a cut along the $\phi = 2\pi$ axis, while the return maps in Fig. S5A can be constructed from a cut along the $\theta = 2\pi$ axis.

Each time the trajectory crosses the line $\phi = 2\pi$, we record the corresponding $\theta$-value and number them in order as $\theta_n$ with $n = 1, 2, 3, \ldots$ The Poincaré map then describes how the $\theta$-value at the next cut depends on the current recorded value:

$$\theta_n \mapsto F(\theta_n) = \theta_{n+1}. \tag{9}$$

When this discrete map approaches a stable fixed point $\theta^*$ where $F(\theta^*) = \theta^*$, the recurrence time $P_{meas}$ will be constant and equal to $P$. This is called 1:1 phase synchronization. If the Poincaré map converges to a cycle, other rational ratios between $P_{meas}$ and $P$ can also be observed. This is called $p : q$ synchronization, where $p$ is the number of cycles that the oscillator completes within $q$ cycles of the external modulation.

For our two-temperature phase oscillator we find:

$$F(\theta_n) = \alpha_n - \Delta_-(\alpha_n) + \Omega_- \pi \mod 2\pi, \tag{10}$$

$$\text{where } \alpha_n = \theta_n + \Delta_+(\theta_n) + \Omega_+ \pi. \tag{11}$$

A necessary condition for the fixed point to be stable is that $| F'(\theta^*) | < 1$. Since

$$F'(\theta) = (1 + \Delta'_+(\theta))(1 - \Delta'_-(\alpha)), \tag{12}$$

a necessary condition for robust $1 : 1$ synchronization is that at least one of the jump functions is nonzero. Otherwise the fixed point can only be marginally stable.

**B. $\Delta_{\pm} = 0$: Quasi-periodicity.** We will first analyze in more detail what happens when $\Delta_{\pm} = 0$. In this case, the phase evolution follows a staircase-like pattern (see Fig. S2).

Applying an averaging procedure to Eq. (7), we see that over many cycles the phase can be approximated by

$$\frac{d\bar{\theta}(\phi)}{d\phi} = \bar{\Omega}, \tag{13}$$

where the average phase velocity is given by $\bar{\omega} = (\omega_+ + \omega_-)/2$. This can simply be integrated to give:

$$\bar{\theta} = \bar{\Omega}\phi + \theta_0 \mod 2\pi. \tag{14}$$

In Fig. S2B the evolution of this averaged phase is plotted as a straight line. The true flow of the dynamical system is just a zig-zag deformation of the averaged flow in the $\theta$-direction. Mathematically, it can be shown that there exists a homeomorphism $H : \mathbb{T}^2 \to \mathbb{T}^2$ that maps the averaged flow to the true flow.

It is a classical result that the trajectory Eq. (14) is periodic if and only if $\bar{\Omega} \in \mathbb{Q}$. If $\bar{\Omega}$ is irrational, then the flow is defined to be quasi-periodic. This means that the flow never closes on itself, but in the long run it approaches its initial conditions arbitrarily close. Furthermore it can be shown to be dense and equidistributed over the entire torus. Because the true flow is a homeomorphism of the averaged flow, the true flow will be quasi-periodic if and only if $\bar{\Omega} \neq \mathbb{Q}$ as well. In this case the return times $P_{meas}$ will follow a quasi-periodic sequence as well.

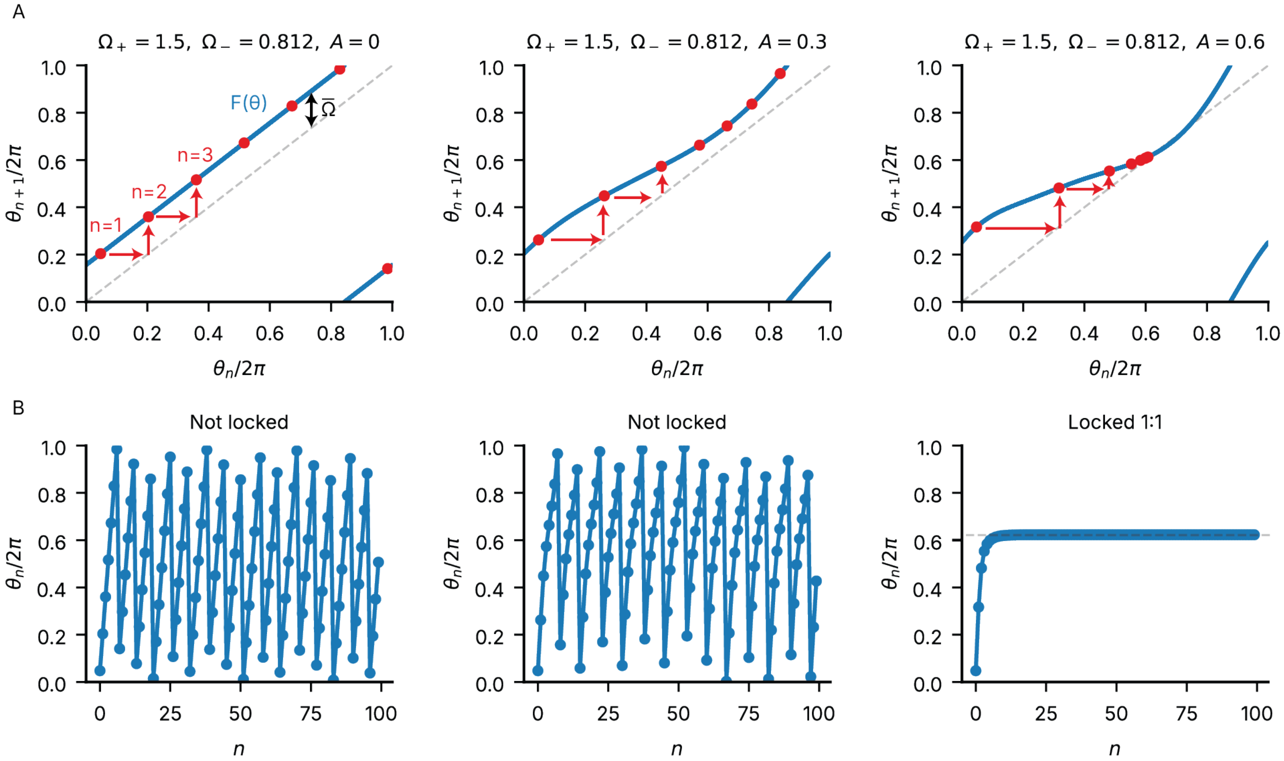


**Fig. S3. Poincaré maps and phase-locking.** (A) Poincaré maps of a two-temperature oscillator with $\Delta_+(\theta) = -\Delta_-(\theta) = A \sin\theta$ for increasing $A$. The red dots show the evolution of an initial $\theta_1$ over time. If the map $F(\theta)$ crosses the line $\theta_{n+1} = \theta_n$ with a slope that is smaller than unity, stable synchronization becomes possible. (B) Evolution of $\theta_n$ after repeatedly applying the map $\theta \mapsto F(\theta)$ for the maps in (A). In the case of synchronization we approach a fixed point or a cycle. Otherwise the solutions are quasiperiodic.

We note that since the irrational numbers are dense in the real numbers, a randomly chosen $\bar{\Omega}$ will almost surely lead to quasi-periodic dynamics. On top of that, even if $\bar{\Omega} \in \mathbb{Q}$ the periodic cycle is only marginally stable (see Eq. (12)). So even if you finetune the initial conditions, any noise in a real biological system will inevitably kick the system from perfect periodicity. Therefore in an experiment you will always observe quasi-periodic features in the sequence of time intervals between recurrence events.

Lastly we notice that the averaging procedure in 13 allows us to assign a constant effective internal period to this (non-periodic) system:

$$P_{eff} = \frac{P}{\bar{\Omega}} = \frac{2P_{int}(T_+)P_{int}(T_-)}{P_{int}(T_+) + P_{int}(T_-))}. \tag{15}$$

Note that this averaging procedure becomes exact when $P/P_{int} \to 0$, and when $T_+ \to T_-$ then $P_{eff} \to P_{int}(T_\pm)$. Since $\bar{\Omega} = P/P_{eff}$, it is precisely the irrational interplay between the internal effective period and the external period that leads to quasi-periodicity.

**C. $\Delta_\pm \neq 0$: Synchronization and Arnold tongues.** To illustrate how the dynamics in Eq. (7) and Eq. (8) can lead to synchronization when $\Delta_\pm \neq 0$ we take the example from the main text (Fig. 2D-G) where

$$\Delta_+(\theta) = -\Delta_-(\theta) = A \sin\theta. \tag{16}$$

In Fig. S3 we show some Poincaré maps for increasing values of $A$. For larger values of $A$, $F(\theta)$ can cross the diagonal $\theta_{n+1} = \theta_n$ to create a stable fixed point, leading to synchronized dynamics in the long-time limit. Similarly when $P_{meas} \approx P$ the composed map $F(F(\theta))$ can create a stable fixed point as $A$ increases, leading to 1:2 synchronization.

Dividing the parameter space in points that lead to robust synchronization and points that lead to quasi-periodic dynamics gives the Arnold diagram in Fig. 2G. Here we observe wider "tongues" for increasing values of $A$. This illustrates the general phenomenon that larger amplitudes of the phase jump functions, increase the tendency to synchronization. Connecting to the

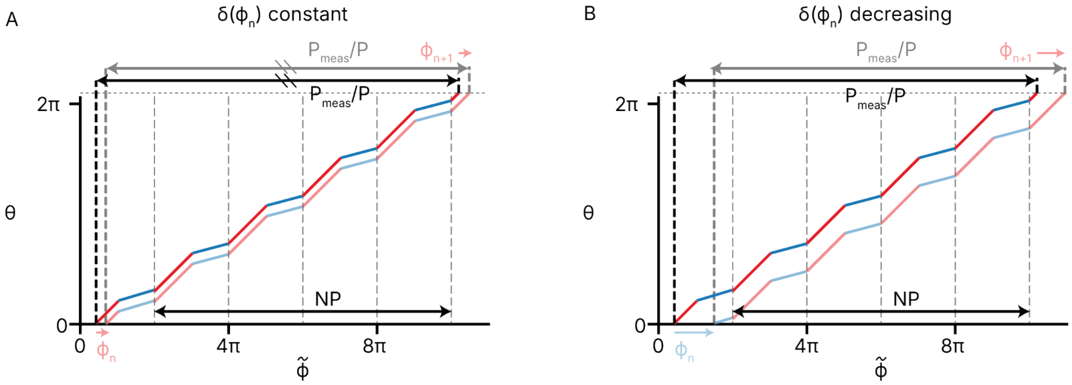


**Fig. S4. Dependence of the recurrence time $P_{meas}$ on the initial phase $\phi_n$.** A) When both $\phi_n$ and $\phi_{n+1}$ fall in the hot phase (for a range of $\phi_n$ values), $P_{meas}(\phi) = NP + \delta(\phi_n)$ is constant (over this range) and maximal. When both fall in the cold phase phase a constant minimum is reached. B) When $\phi_n$ and $\phi_{n+1}$ fall in different phases; $P_{meas}(\phi_n)$ decreases or increases linearly with a shift in $\phi_n$.

previous section, we note that when $A \to 0$, the width of the tongues around rational ratios of $P/P_{eff}$ vanishes, leaving only marginally stable periodic solutions at rational values of $\bar{\Omega}$ in a sea of irrational quasiperiodic solutions.

#### Supplementary Note 3: Variability in timings and periods

In experiments, not all oscillators will exactly be initialized at the same starting point. In addition they all might have slightly different internal parameters, leading to a range of different phase velocities. Both effects could contribute to a variability in recurrence times across an observed population of oscillators. Still, even in perfectly aligned oscillators with perfectly equal internal parameters, $P_{meas}$ will not be constant from recurrence event to recurrence event, when the dynamics is quasiperiodic. In this section we address all three sources of variance in the synchronized and quasiperiodic case.

**A. Poincaré map and recurrence time in function of $\phi$.** Before we analyze the variability of timings and periods, we will construct two maps to help us. We start by defining the Poincaré map for recurrence events. Therefore we take a Poincaré section of the flow of Eq. (7) along the line $\theta = 2\pi$, and record the subsequent crossing values of $\phi$: $\phi_0, \phi_1, \phi_2, .....$ The Poincaré map maps one recurrence value to the next:

$$\phi_n \mapsto G(\phi_n) = \phi_{n+1}. \tag{17}$$

We note that this is a different map from Eq. (10) which is constructed by taking a Poincaré section along the $\phi = 0$ axis (see also Fig. S2B).

It will also be helpful to consider the function $P_{meas}(\phi_n)$ which maps $\phi_n$ to the recurrence time between $\phi_n$ and $\phi_{n+1}$. Both maps are related to each other via

$$G(\phi_n) = \frac{P_{meas}(\phi_n)}{P} + \phi_n \mod 2\pi \tag{18}$$

***A.1. Zero jump functions.*** Even for the case $\Delta_{\pm}(\theta) = 0$ we cannot give a simple closed expression for $G(\phi)$ as was possible for $F(\theta)$. Still, we can reason what $P_{meas}(\phi_n)$ typically looks like in this case. To calculate the recurrence time, one integrates Eq. (7) starting from $\theta = 0$ at $\phi = \phi_n$ until $\theta = 2\pi$ at $\phi = \phi_{n+1}$. Integrating over a full period of the external signal gives a fixed contribution of $\Delta\tilde{\phi} = P$. The number of full external periods until a reccurence occurs is fixed for a given set of parameters $\Omega_+$ and $\Omega_-$ and given by $N = \lfloor 1/\bar{\Omega} \rfloor$. So in general

$$P_{meas}(\phi_n) = \delta(\phi_n) + 2\pi N P, \tag{19}$$

where $0 \leq \frac{\delta(\phi_n)}{P} < 2\pi$ is determined by integrating over the final and initial part of the trajectory that don't fit in a full period (Fig. S4). Depending on the parameters, there are three possibilities:

1. $\phi_n$ and $\phi_{n+1}$ fall both in the hot phase. A small shift in $\phi_n$ that leaves both the start and the end point in the hot phase, will not change the total integration that leads to $\delta(\phi_n)$ (Fig. S4A). So $\delta(\phi_n)$ is independent of $\phi_n$ for this range of $\phi_n$ values. It can be shown that this plateau in $\delta(\phi_n)$ is a maximum. The reason is that one always has to integrate over a full (slow) cold phase in the calculation of $\delta(\phi_n)$, before starting an ending in the hot phase is possible.

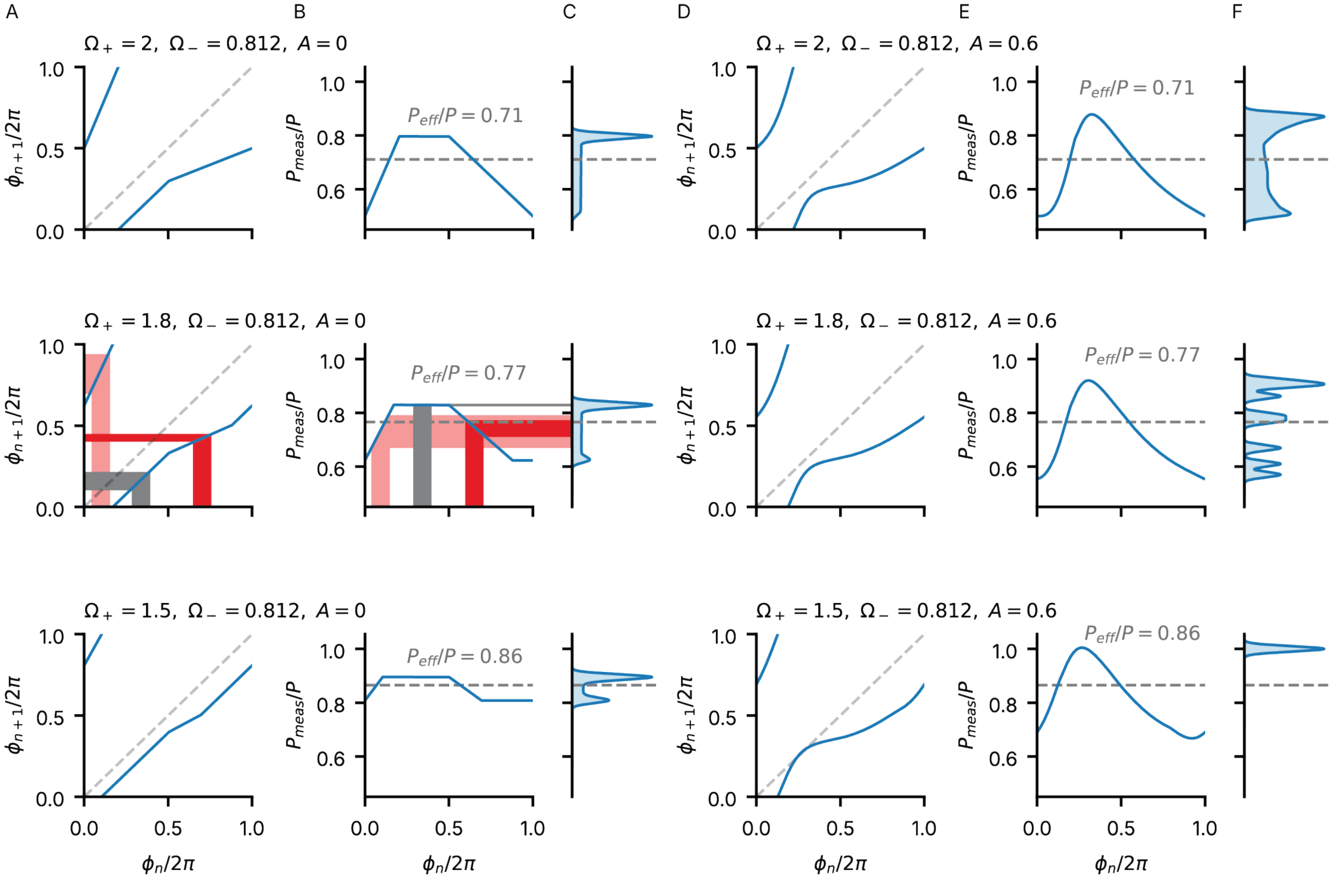


**Fig. S5. Poincare maps and recurrence time distributions explain the variability in experimentally observed timings and periods.** Left three columns: no phase jumps ($\Delta_+(\theta) = \Delta_-(\theta) = 0$). Right three columns: phase jumps ($\Delta_+(\theta) = -\Delta_-(\theta) = A \sin\theta$). (A) Poincare map for $\phi$ (Eq. (18)). Light red: a distribution over initial values increases after one recurrence when $G'(\phi) > 1$. Grey: the distribution stays the same when $G'(\phi) = 1$. Dark read: the distribution becomes narrower when $G'(\phi) < 1$. (B) Observed time $P_{meas}$ between recurrence events $\phi_{n+1}$ and $\phi_n$ in function of the initial external phase $\phi_n$ at the first recurrence event. (C) Distribution of $P_{meas}$ in the steady state. To compute this distribution we simulated $5000$ recurrence events and kept the last $3000$. We computed $P_{meas}$ for each of the events and plotted the histograms smoothed with a Gaussian Kernel to estimate the distribution. For $\Delta(\theta) = 0$ this should be equivalent to an integration of (B) over the $\phi_n$ axis. (D) Same as A) for $\Delta_\pm\ neq0$. (E) Same as (B) for $\Delta_\pm \neq 0$. (F) Same as (C) for $\Delta_\pm \neq 0$. We note that because of the introduced nonlinearites (F) cannot be computed from an integration of (E). In the last row, we have phase locking, resulting in a very narrow distribution around $P_{meas}/P = 1$.

2. $\phi_n$ and $\phi_{n+1}$ fall both in the cold phase. A small shift in $\phi_n$ that leaves both the start and the end point in the cold phase, will not change the total integration that leads to $\delta(\phi_n)$. So $\delta(\phi_n)$ is independent for this range of $\phi_n$-values. It can be shown that this plateau in $\delta(\phi_n)$ is a minimum.

3. $\phi_n$ and $\phi_{n+1}$ fall both in different phases. A small shift in $\phi_n$ replaces part of the integration over the hot/cold phase in favor of integrating longer over the cold/hot phase. This means that $\delta(\phi_n)$ will increase/decrease linearly with $\pm(\Omega_+ - \Omega_-)P$.

The picture that emerges is that when $\Delta_\pm = 0$, the recurrence time $P_{meas}(\phi_n)$ can have a plateau-like maximum in $(0, \pi)$, and a plateau-like minimum in $(\pi, 2\pi)$. In between there is a linear increase or decrease. A few examples are shown in Fig. S5B. We note that for some parameter sets the minimal/maximal plateaus may not appear.

From Eq. (18) we can then also infer the qualitative shape of $G(\phi)$. When $P_{meas}(\phi_n)$ is constant, $G'(\phi) = 1$. When $P_{meas}(\phi)$ increases linearly with $(\Omega_+ - \Omega_-)P$, then $G'(\phi) = 1 + (\Omega_+ - \Omega_-) > 1$. When $P_{meas}(\phi)$ decreases linearly with $-(\Omega_+ - \Omega_-)P$, then $G'(\phi) = 1 - (\Omega_+ - \Omega_-) < 1$. Some examples are shown in Fig. S5A.

***A.2. General case.*** When the amplitude of the jump functions increases, the qualitative picture remains valid for small values of $A$. However, the previously straight lines in these maps might now curve (Fig. S5D,E). For large enough amplitudes, the Poincaré map might cross the $\phi_n = \phi_{n+1}$ diagonal with a slope smaller than unity, leading to stable 1:1 synchronization (see e.g., last row of Fig. S5D-F).

**B. Single oscillator in the steady state.** In Supplementary Note 1B we saw that when $\Delta_\pm(\theta) = 0$, the flow on the torus is equidistant and the steady state distribution of $\phi_n$ values is uniform. This means that the distribution of steady-state return times $P_{meas}$ can be obtained by projecting the $P_{meas}$ vs. $\phi_n$ diagram along the $\phi_n$ axis (see Fig. S5C). This distribution will contain $\delta$-peaks at the minimum and maximum values of $P_{meas}$ where $P_{meas}(\phi_n)$ is constant. In between the distribution will be uniform.

When $\Delta_\pm(\theta) \neq 0$ the nonlinearities break the uniform distribution of $\phi_n$ values. Still, one gets qualitatively similar (bimodal) distributions in the quasiperiodic case: up to two large narrow peaks with a low chance of falling in between the peaks (Fig. S5F, top). When the dynamics becomes synchronous, there is one delta-peak around a single period ($P_{meas} = P$ in the case of 1:1 syncrhonization) (Fig. S5F, bottom).

**C. Population of oscillators with different initial conditions.** For a population of oscillators with slightly different initial conditions ($\phi_0$), we can use the Poincaré map $G(\phi)$ to qualitatively understand how this initial spread in timings evolves over time. In the case where $\Delta_\pm(\theta) = 0$, an initial spread in timings can decrease after one rotation, when for the starting range $G'(\phi_n) < 1$ (Fig. S5A i), dark red), stay the same when for this range $G'(\phi_n) = 1$ (Fig. S5A i), light red), or increase when $G'(\phi_n) > 1$. This leads to a characteristic increase and decrease of the spread on the timings that differs from event to event, even in the steady state (see Fig. 2E).

Similarly, this spread on the timings can propagate to a spread in periods that decreases or increases from recurrence to recurrence. When the range of initial $\phi_n$-values corresponds to a minimal or maximal plateau, then the measured $P_{meas}$-values will be constant. Otherwise one might see a range of $P_{meas}$-values (Fig. S5C). This characteristic behaviour, is also observed for quasiperiodic dynamics in the cases where $\Delta_\pm \neq 0$ (Fig. S5F).

However, when the system becomes synchronized, the spread on the timings will naturally be reduced over time as the entire population of oscillators will phase-lock to the external signal. And of course this results in a decreasing variance of $P_{meas}$ over time (Fig. 2E,F and Fig. S5F, bottom).

**D. Population of oscillators with different internal parameters.** If in addition, to a different initial conditions some oscillators in the population have slightly different internal parameters $\Omega_+$ and $\Omega_-$, the difference in variability of timings between the quasi-periodic and synchronous case will be even greater.

In the quasi-periodic case the slightly different parameters will tend to increase the spread on the timings and periods over time. In the initial stages, this interplay can exaggerate the characteristic increase and decrease in variability of timings and periods from recurrence event to recurrence event. Over many recurrence events the oscillators will spread out and eventually the recurrence times will no longer fall close to each other. In the synchronous case when the amplitude of the jump function is large enough, all parameter sets can still lie within the same Arnold tongue. In this case the recorded $P_{meas}$-values will still converge across the population over time, although a small spread on recurrence timings might persist.

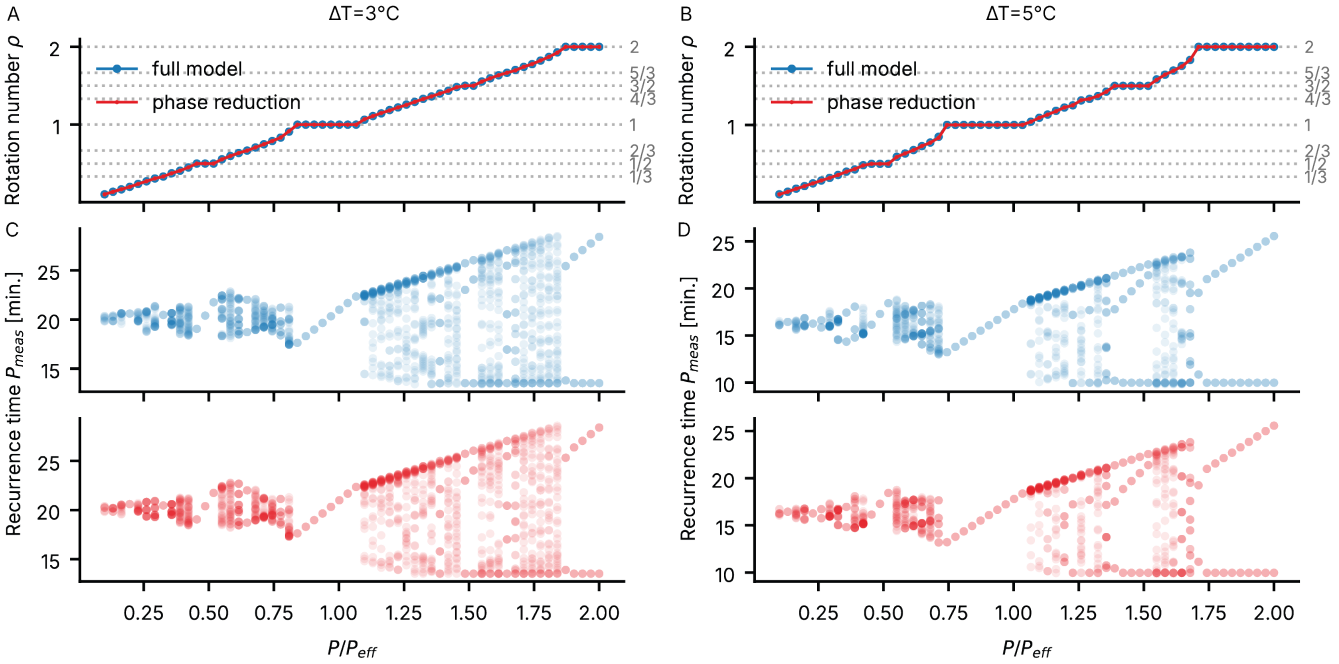


**Fig. S6. Phase reduction of a nonlinear cell cycle oscillator recovers locking regions and recurrence time distributions.** Two different simulations for both models at a base temperature of $T_0 = 20°C$ and modulation amplitudes of $\Delta T = 3°C, 8°C$. To compute these plots we simulated $500$ cycles and kept the last $400$ cycles as the steady state in which we computed the rotation number and recurrence time distribution. (A),(B) Rotation number across a range of $P/P_{eff}$ values. Phase locking was tested at the plotted ratios $r$ with a relative tolerance of $\rho/r = 0.002$. Decreasing the tolerance will increase the size of the phase-locked plateaus. (C),(D) Recorded $P_{meas}$-values across a range of $P/P_{eff}$-values. We only plotted steady-state values. Note that most of the datapoints fall on the edges of the distribution in accordance with the distributions in Fig. S5. The code to reproduce these simualations is given in (30).

#### Supplementary Note 4: Phase reduction of a cell cycle oscillator

In this section we apply our phase reduction formalism to a mechanistic ODE model of the early embryonic cell cycle. This model is a good test case for two reasons: i) it is a strongly nonlinear oscillator that tests the validity of the reduction and ii) it is built on qualitative and features of the true in vitro embryonic cell cycle. We compare the predictions of the two-temperature phase reduction to that of the full nonlinear model.

**A. Biochemical cell cycle oscillator.** For a more detailed description of the temperature-sensitive cell cycle regulation, we used a mechanistic biochemical cell cycle model of the core Cdk1-Cyclin B network (20). This model considers two interacting variables: the total concentration of Cyclin B ($x$) and the concentration of active Cdk1-Cyclin B ($y$) complex.

$$\left\{ \begin{array}{l} \frac{dx}{dt} = k_s - k_d H_d(y) x \\ \epsilon \frac{dy}{dt} = k_a H_a(y)(x - y) - k_i H_i(y) y. \end{array} \right. \tag{20}$$

Here, the constants $k_j$ are rates and the functions $H_j(x)$ are rising and falling Hill functions, representing an increase or decrease in activity of protein $j$ in response to changes in $x$:

$$H_a(x) = a_a + b_a \frac{x^{n_a}}{K_a^{n_a} + x^{n_a}}, \quad H_d(x) = a_d + b_d \frac{K_d^{n_d} x^{n_d}}{K_d^{n_d} + x^{n_d}}, \quad H_i(x) = a_i + b_i \frac{K_i^{n_i} x^{n_i}}{K_i^{n_i} + x^{n_i}}. \tag{21}$$

The parameters $a_j$, $b_j$, $n_j$, and $K_j$ denote the basal activity, maximum increase in activity, Hill coefficient, and activation threshold, respectively. The Hill function $H_d$ captures the degradation of Cyclin B by the APC/C complex, leading to a negative feedback loop (Fig. 2H). The Hill functions $H_a$ and $H_i$ describe the effect of the activator protein Cdc25 and inhibitor protein Wee1 on the Cdk1-Cyclin B complex and introduce bistability in the $y$-variable.

We add temperature dependence to the model by introducing an Arrhenius law for the rates:

$$k_x = k_0 e^{-E_x \left( (RT)^{-1} - (RT_0)^{-1} \right)}, \tag{22}$$

where $T_0$ is a reference temperature at which $k_0$ is known (9). Parameter values and a comparison to the reduced phase oscillator are given in Supplementary Note 4. In this work, we always used $E_d = E_a = E_i = 70kJ/mol$ and $E_s$ variable ($E_s = 140kJ/mol$ in the reference case and $E_s = 70kJ/mol, 100kJ/mol, 140kJ/mol$ in Fig. 3K). Full parameters and a Python script for numerically simulating this model are provided in (30).

**B. Numerical phase reduction and jump functions.** After specifying two temperatures $T_+$ and $T_-$, we can perform a phase reduction of this model at each of the temperatures. First we compute the limit cycle trajectories $\gamma_{T_\pm}$ and internal periods $P_{int}(T_\pm)$. Then we use these periods to define the phase velocities $\omega_\pm = P_{int}(T_\pm)$ and assign to each point on $\gamma_{T\pm}$ an internal phase at a fixed temperature $T_\pm$. We fix $\theta = 0$ at both temperatures at the upward crossing of a fixed Cdk1 threshold. That threshold is chosen as the midpoint between the largest oscillation minimum and the smallest oscillation maximum over both temperatures, so it is crossed at both. To complete the constant-temperature phase reductions, we need an algorithm to assign to each point $\mathbf{X}_0$ in the basins of attraction of $\gamma_{T\pm}$ an asymptotic phase. This is done by integrating the dynamical system from the initial condition $\mathbf{X}(t=0) = \mathbf{X}_0$ until a steady state close to the limit cycle is reached. Then we compute the time $t_{cross}$ of the crossing of the threshold at $\theta = 0$. The asymptotic phase is then $\theta_0 = -2\pi t_{cross}/P_{int}(T_\pm) \mod 2\pi$, as the corresponding point on the limit cycle would cross the threshold at the same time when taken as the initial condition.

Next, to connect both phase reductions across temperature switches we need the phase jump functions. For the jump $T_- \to T_+$ we compute the asymptotic phase $\theta'$ at $T = T_-$ of each point of $\gamma_{T_+}$ parametrized by the phase $\theta$ at $T = T_+$. The phase jump function is then $\Delta_+(\theta) = \theta' - \theta \mod 2\pi$. By performing the reverse procedure we can likewise compute $\Delta_-(\theta)$ for $T_- \to T_+$. An example for the cell cycle model between the temperatures $T_- = 15°C$ and $T_+ = 25°C$ can be admired in Fig. 2I. A numerical algorithm that implements the procedure described in this subsection is given in (30).

**C. Phase reduction versus full nonlinear model.** To test the quality of the numerical phase reduction approximation for the nonlinear cell cycle model we compared two slices of the Arnold diagram (see Fig. 2K) along lines of constant $\Delta T$.

In Fig. S6 A,B we plot along $\Delta T = 3°C$ and $\Delta T = 5°C$, the numerically computed rotation number:

$$\rho = \lim_{n \to \infty} \frac{\tilde{\theta}_n - \tilde{\theta}_0}{n}. \tag{23}$$

In this expression $\tilde{\theta}_n \in \mathbb{R}$ is the lift of the periodic recurrence coordinate $\theta_n \in [0, 2\pi)$. Phase locked regions show up as plateaus where $\rho$ is constant and assumes a rational value: $\rho = \frac{p}{q}$ with $p, q \in \mathbb{N}_{>0}$. The resulting figure is sometimes called a devil's staircase (66). We say that the system shows $p : q$ synchronization. From the numerical plots it is clear that the full nonlinear model and the phase reduced model agree on the phase locked regions at every computed point whenever the same numerical tolerance and algorithm is used to detect the phase-locked plateaus.

In Fig. S6 C,D, we go one step further and show the distribution of recorded $P_{meas} = P(\phi_{n+1} - \phi_n)$ values in the steady state along the two cross-cuts of the Arnold diagram. Within the phase-locked regions, the recurrence times agree to numerical precision. Outside of these regions, in the quasiperiodic regimes, the peaks at the boundaries of the distribution are always conserved in the phase-reduced model. The shape in between might show small quantitative differences for small values of $P/P_{eff}$. These are hard to resolve in numerical computations because most events will fall on the delta peaks at the boundary, meaning that long simulations are necessary to build up the full distribution.

We conclude that for our practical goals, estimating regions of phase locking, and predicting the distribution of $P_{meas}$ in the quasiperiodic regime within the range $P/P_{eff} \in [0.5, 2.5]$, the phase reduction reproduces the full nonlinear model well. As noted before, the goodness of our phase reduction formalism for any model depends on the ratio between the external period and largest nonzero Lyapunov exponent.

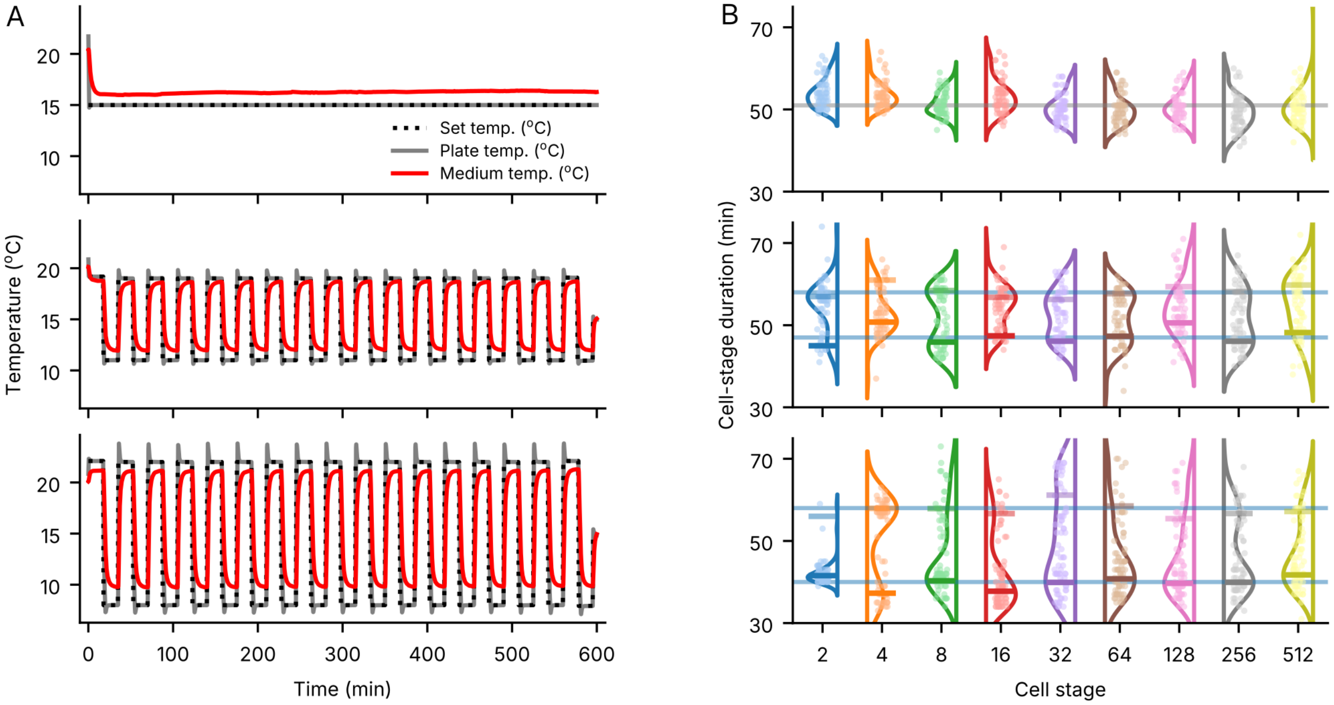


**Fig. S7. Supplemental to Fig. 1.** (A) Temporal profiles of temperature set by the controller software (black dashed), measured at the plate (gray), and the medium temperature (red). The top, middle, and bottom panels show the temperature profiles for set modulation amplitudes $\Delta T = 0^\circ$C (no fluctuations), $\Delta T = 4^\circ$C, and $\Delta T = 7^\circ$C, respectively. (B) The same plot as in Fig. 1F, complemented with KDE plots for each cleavage stage to highlight apparent bimodality in cell-cycle period variation. Assuming the bimodal variance, we estimated the means of each mode by fitting a 2-component Gaussian Mixture model, indicated with horizontal line markers and annotated accordingly.

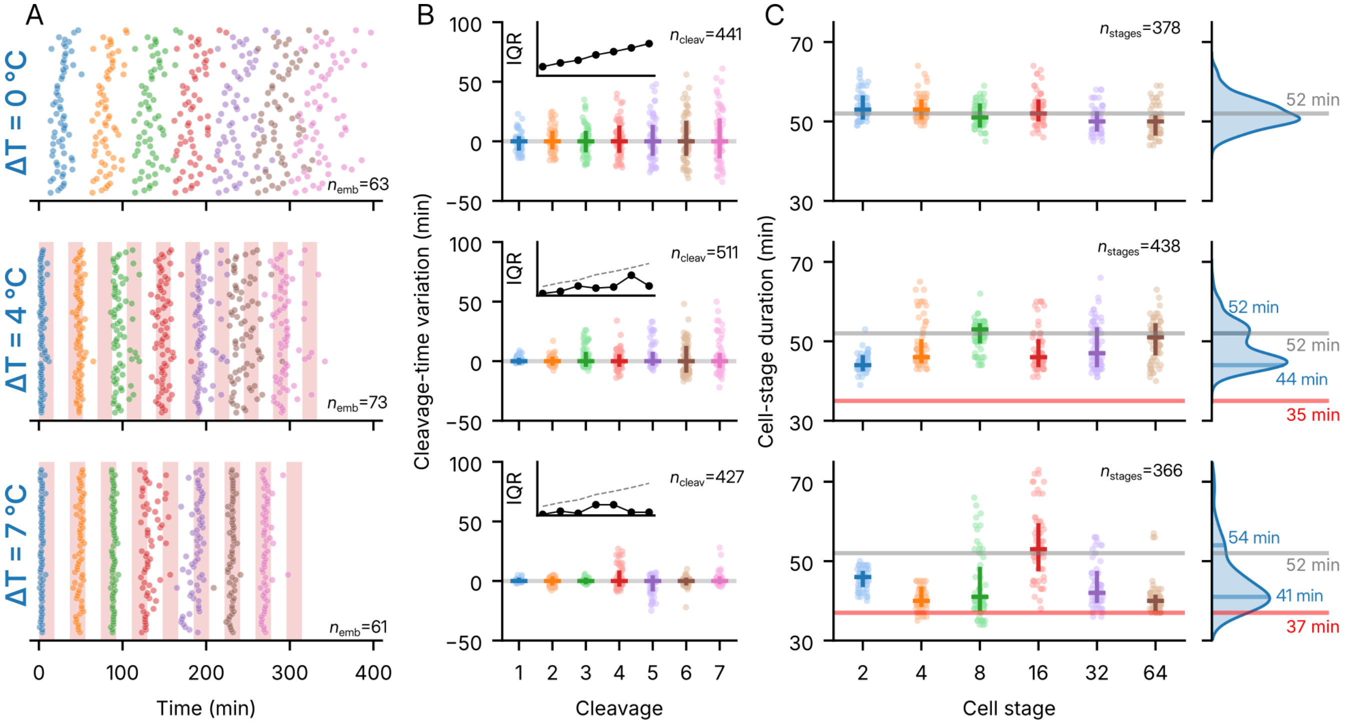


**Fig. S8. Supplemental to Fig. 1: Independent replicate experiment of temperature modulation at $T_0 = 15^\circ$C.**

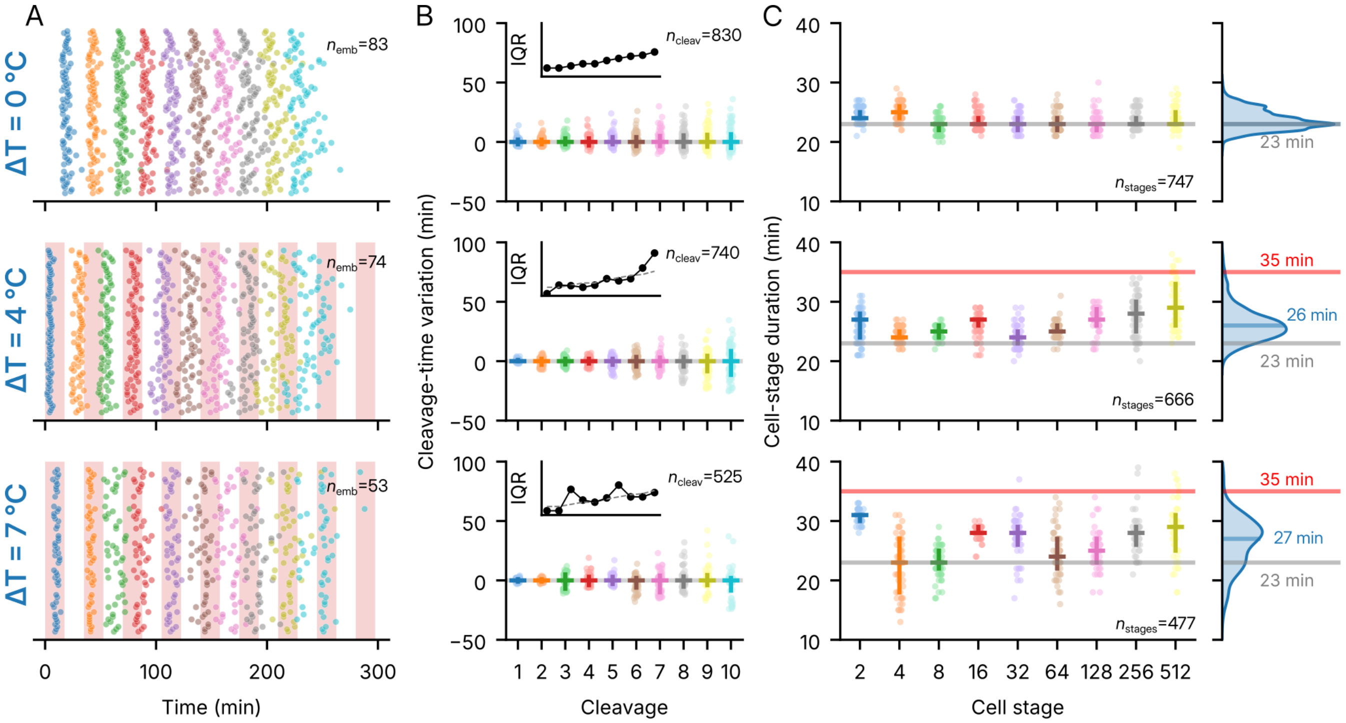


**Fig. S9. Supplemental to Fig. 1: Temperature modulation at** $T_0 = 24^\circ$C.

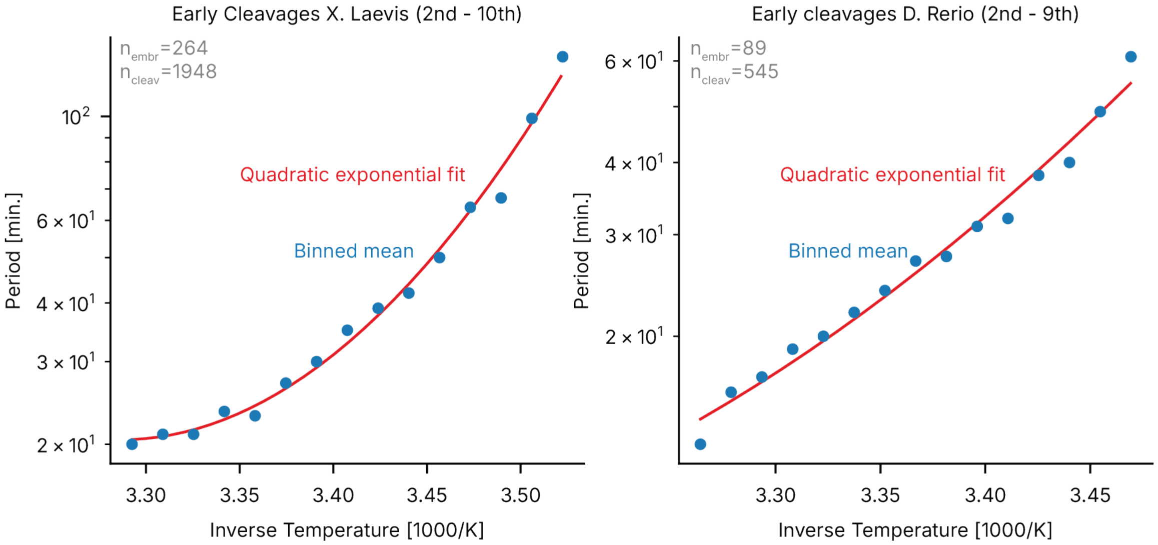


**Fig. S10. Supplemental to Fig. 3:** (A) Time between early cleavages of developing *Xenopus laevis* embryos at a constant temperature ($P_{int}(T)$). To obtain an analytic temperature law to use in the phase oscillator model, we first binned the data across temperatures and fitted $\log\left(\frac{P}{1min.}\right) = A + B(1/(RT)) + C(1/RT)^2$ with free parameters $A, B, C$ to the mean of the bins using curve_fit from the scipy Python library. Result: $A = 33.38$, $B = -219.9J/mol$, $C = 365.1(J/mol)^2$. From a theoretical perspective, this functional form is motivated by (7, 13). (B) Binned mean of the time between early cleavage events of developing *Danio rerio* embryos at a constant temperature ($P_{int}(T)$). Fitting a quadratic exponential temperature law gave us the parameters: $A = 8.34$, $B = -49.7J/mol$, $C = 75.8(J/mol)^2$.

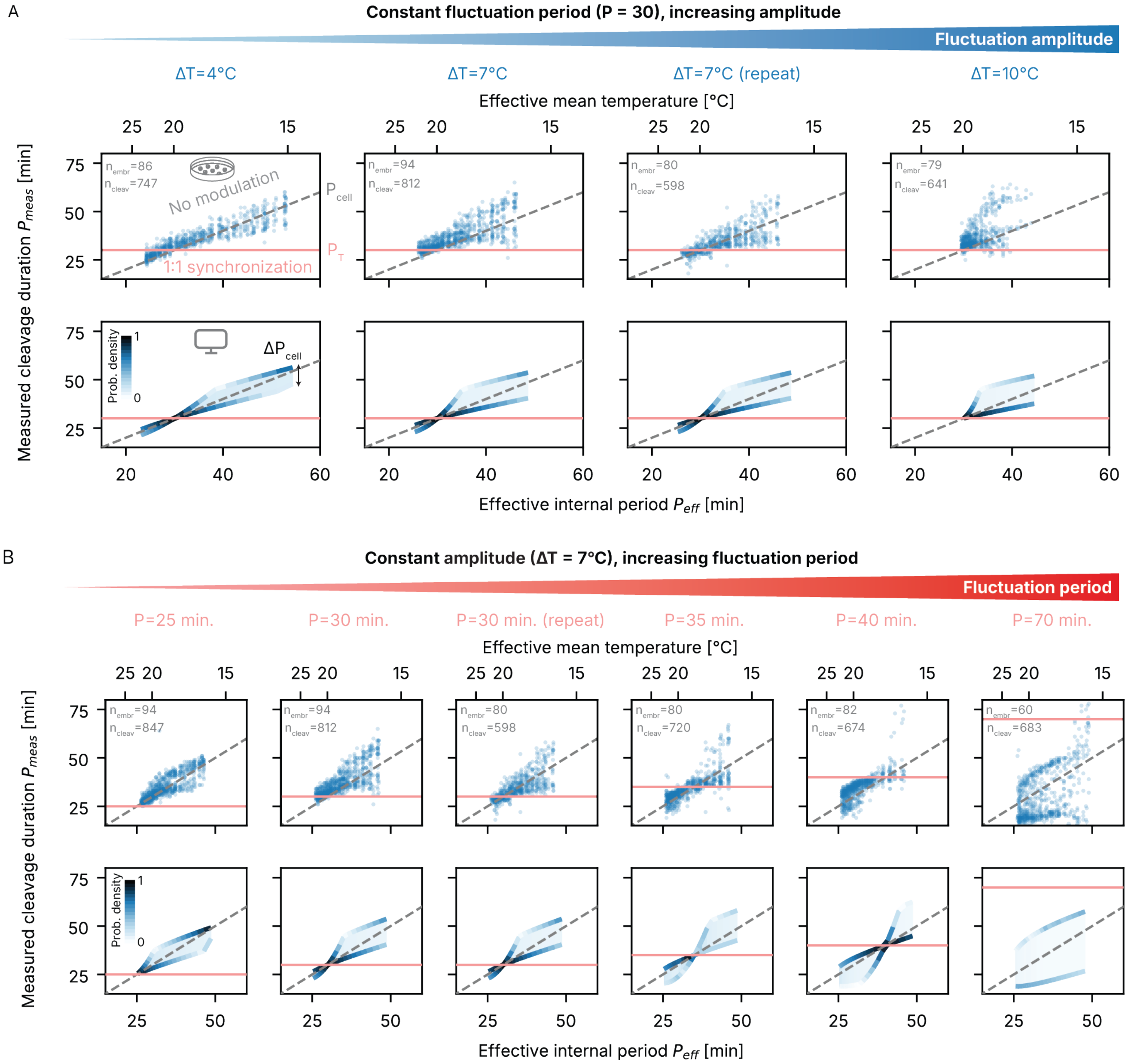


**Fig. S11. Supplemental to Fig. 3: Cleavage durations for different modulation conditions compared against numerically obtained distributions from the reduced phase oscillator.** (A) Additional replicate at $\Delta T = 7°C$. (B) Additional independent measurements at $P = 30min.$ (two replicates) and at $P = 40min.$. We note that the two subpanels panels with $P = 30$ and $\Delta T = 7°C$ are repeated in both (A) and (B) for comparison with the other subpanels in the row.

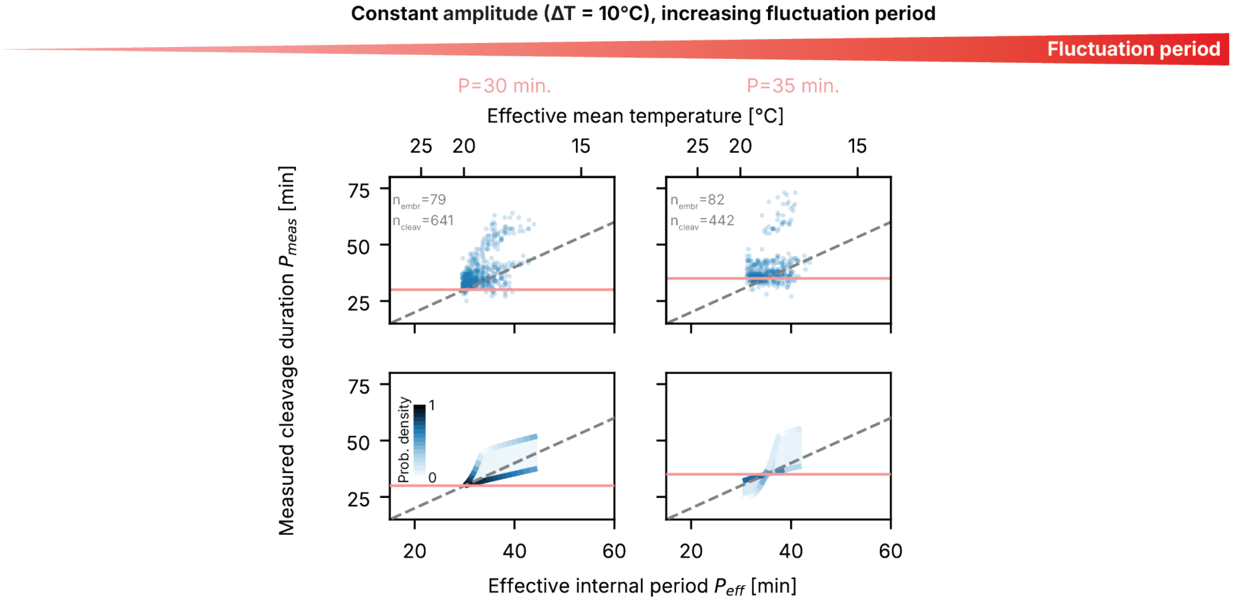


**Fig. S12. Supplemental to Fig. 3: Early cleavage durations across two different modulation conditions compared against numerically obtained distributions from the reduced phase oscillator.** One novel independent measurement at $P = 35$ min. The other panel has already been shown in Fig. S11 but is repeated for comparison. With the data in Fig. S11 this brings the total on 9 *X. laevis* experiments for different modulation conditions. All raw data and codes to reproduce these plots and simulations can be found in (30).

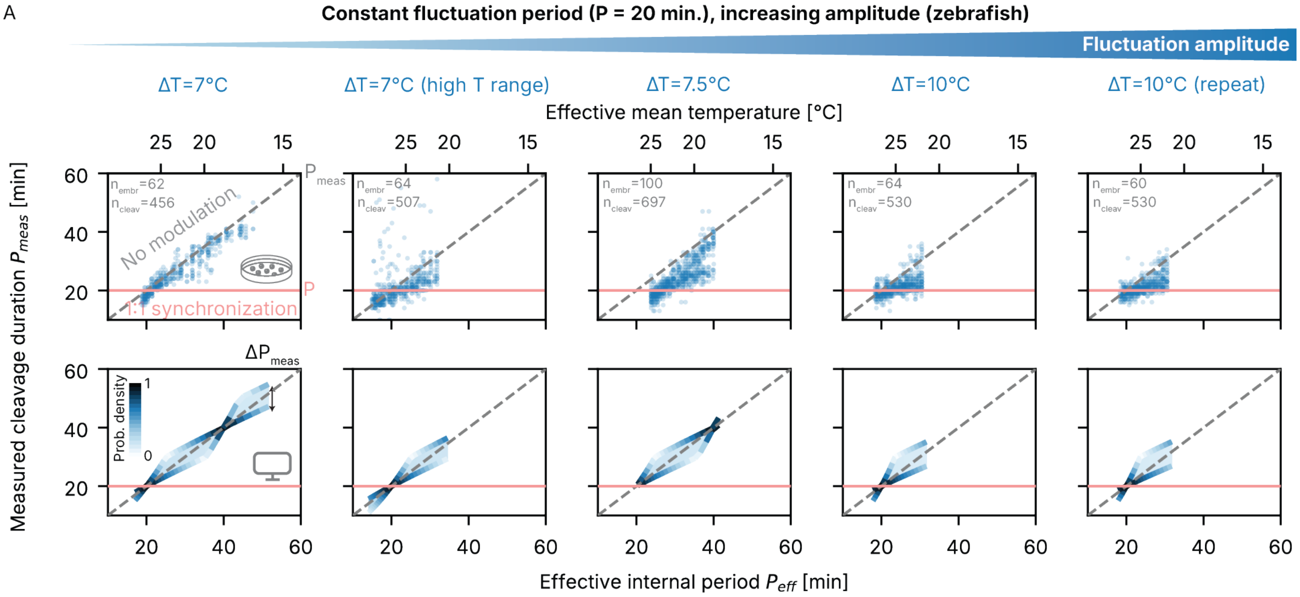


**Fig. S13. Supplemental to Fig. 3:** Early cleavage durations of intact *D. rerio* embryos, imaged for increasing modulation amplitude $\Delta T$. The effective internal period is calculated from the control curve in Fig. S10B. For both $\Delta T = 7°C$ and $\Delta T = 10°C$ an independent replicate is included. The second replicate at $\Delta T = 7°C$ was performed across a higher $T_0$ range (or a lower $P_{eff}$ range). This lead to abnormally developing embryos with recorded durations far above the expected range (first row,second panel). Many of these abnormally developing embryos, stopped before the experiment was completed. Even though some of the datasets seem to lie close to the $P_{meas} = P$ line, we illustrate in Fig. S14 that even at high amplitudes they show no signs of robust synchronization. The raw data and codes to reproduce these plots and simulations can be found in (30).

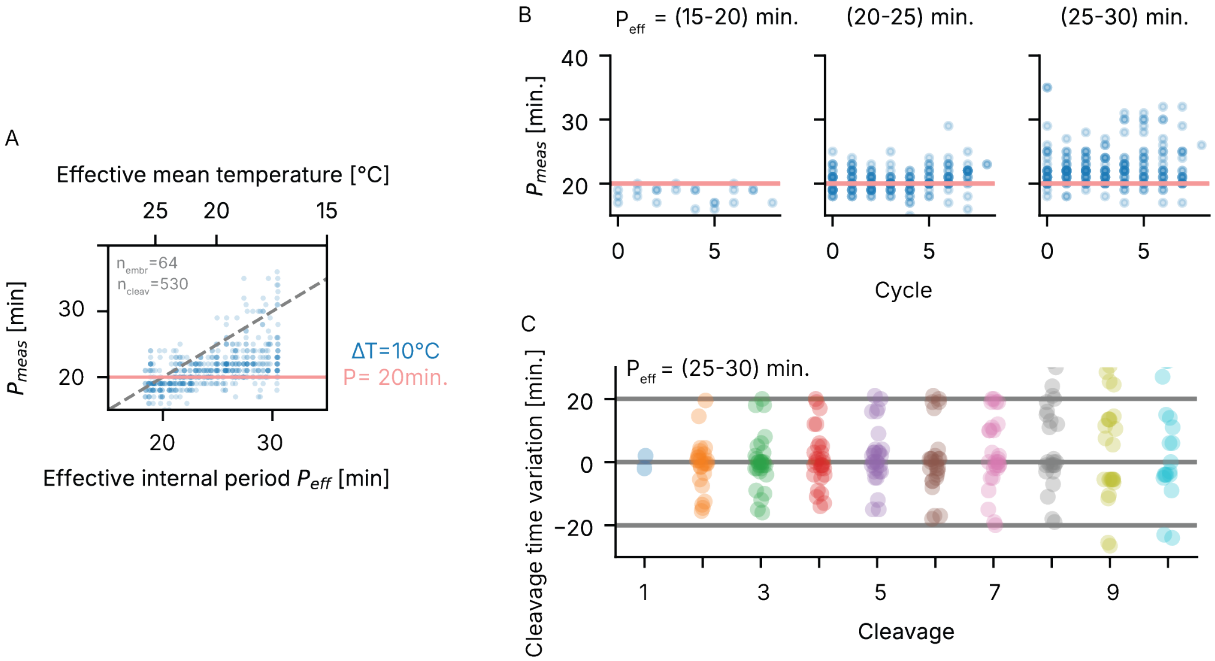


**Fig. S14. No signatures of synchronization in the cell-stage durations and cleavage timings for intact zebrafish embryos under large-amplitude periodic temperature modulation.** (A) Zoom of the third panel in the first row of Fig. S13: cleavage durations under $\Delta T = 10°C, P = 20min.$ for varying $P_{eff}$. At first sight, many of the events lie close to the $P_{meas} = P$ line. However, robust synchronization would additionally require the spread in both the cleavage durations and the individual cleavage timings to decrease over time within the synchronized region. (B) Cleavage duration as function cell cycle number for different intervals of $P_{eff}$. The variability of the durations stays constant or, increases with the cycle number and, for some of these intervals becomes of the same order of magnitude as $P_{meas}$. This is inconsistent with synchronization. (C) Variation of the timings of individual cleavage events the interval for the interval $25min. \leq P_{eff} \leq 30min.$ Again, the variation increases with the cleavage number and reaches the order of magnitude as the modulation period. So we find no evidence of synchronization. Repeating this analysis for other intervals and the other conditions of Fig. S13 gave the same result. One caveat is that the $P_{eff}$-intervals had to be wide enought for each slice to contain sufficient datapoints. Therefore the presence of a very small Arnold tongue around $P = 20min.$ cannot be ruled out.

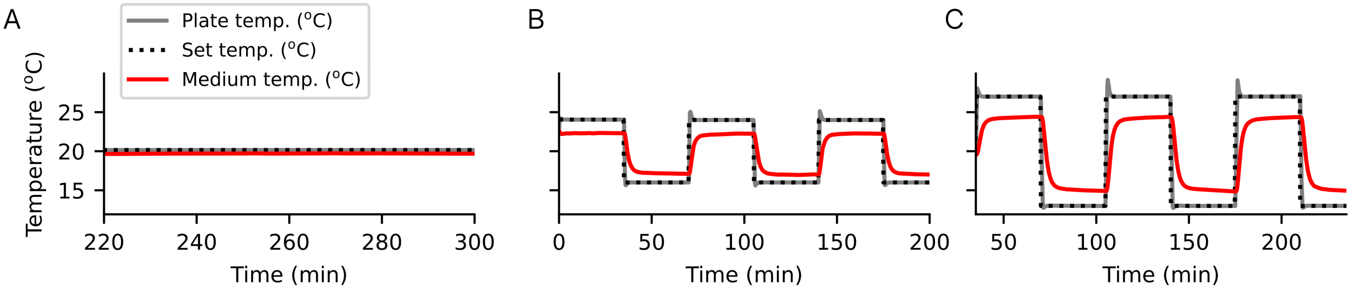


**Fig. S15. Temperature fluctuations and measurements for extract experiments**. Representative temperature measurements for heavy mineral oil, the medium used to submerge glass capillaries containing cycling extract droplets, are shown. The black dashed line represents the temperature profile set by the controller software, the gray line represents the temperature measured at the metallic plate of our temperature device, and the red line is the temperature measured in the oil. (A) The oil is kept at a constant temperature of $T_0 = 20^\circ\mathrm{C}$. (B) A temperature fluctuation with a period of $P = 70$ min and $\Delta T_{\mathrm{set}} = 4^\circ\mathrm{C}$ around a constant temperature of $T_0 = 20^\circ\mathrm{C}$ is applied. The maximum temperature reached by the oil is $22.6^\circ\mathrm{C}$, while the minimum one is $16.9^\circ\mathrm{C}$ ($\Delta T_{\mathrm{meas}} = 2.8^\circ\mathrm{C}$). (C) A temperature fluctuation with a period of $P = 70$ min and $\Delta T_{\mathrm{set}} = 7^\circ\mathrm{C}$ around a constant temperature of $T_0 = 20^\circ\mathrm{C}$ is applied. The maximum temperature reached by the oil is $24.4^\circ\mathrm{C}$, while the minimum one is $14.8^\circ\mathrm{C}$ ($\Delta T_{\mathrm{meas}} = 4.8^\circ\mathrm{C}$).

#### Supplementary Note 5: Cycling extract experiments and replicates

Figs. 4, S16, S17 and Supplementary Movies 3, 4 and 5 report cycling extracts results from different batches of eggs, either obtained at room temperature (approximately $20^\circ\mathrm{C}$, Figs. 4D-F, S15C-E, S16C-E), or under temperature fluctuations around a constant temperature of $20^\circ\mathrm{C}$ and with a period of $P = 70$ min ($\Delta T_{\mathrm{set}} = 4^\circ\mathrm{C}$ in Figs 4G,H,I,O, S16F,G,H,N, S17F,G,H,N; $\Delta T_{\mathrm{set}} = 7^\circ\mathrm{C}$ in Figs 4L,M,N,P, S16I,L,M,O, S17I,L,M,O).

Temperature measurements of the heavy mineral oil, in which the extract droplets are submerged to prevent evaporation, are reported in Fig. S15. These measurements were performed in dummy experiments, without placing the temperature-controlled chamber on the microscope stage. This was necessary because the microscope lenses prevented the thermistor used for temperature measurements from being properly positioned within the oil, which would otherwise have resulted in inaccurate readouts. Consequently, reliable temperature measurements during actual experiments were not possible. Nevertheless, the dummy experiments provide a reference for the temperature of the medium used in our experiments.

The dark dashed traces represent the temperature set by the controller software, the gray traces show the temperature measured at the metallic plate, and the red traces indicate the actual temperature measured in the oil. At a constant set temperature of $20^\circ\mathrm{C}$, all three measurements coincide (Fig. S15A). When temperature fluctuations with an amplitude of $\Delta T_{\mathrm{set}} = 4^\circ\mathrm{C}$ are applied, the oil reaches a maximum temperature of $T_{\mathrm{max}} = 22.6^\circ\mathrm{C}$ and a minimum temperature of $T_{\mathrm{min}} = 16.9^\circ\mathrm{C}$, corresponding to measured temperature fluctuations of $\Delta T_{\mathrm{meas}} = 2.8^\circ\mathrm{C}$ (Fig. S15B). Similarly, for temperature fluctuations with an amplitude of $\Delta T_{\mathrm{set}} = 7^\circ\mathrm{C}$, the oil reaches a maximum temperature of $T_{\mathrm{max}} = 24.4^\circ\mathrm{C}$ and a minimum temperature of $T_{\mathrm{min}} = 14.8^\circ\mathrm{C}$, resulting in measured temperature fluctuations of $\Delta T_{\mathrm{meas}} = 4.8^\circ\mathrm{C}$ (Fig. S15C).

The cycling extract results reported in the figures and movies were obtained from different experiments. In each experiment, cycling extracts were prepared using eggs collected from a single frog. For each batch of eggs, extracts with three different cytoskeletal compositions were prepared:

1. MTs and F-actin intact (Figs. 4, S18L-O; and supplementary movies 3-5),
2. MTs intact and F-actin inhibited (Figs. S16, S18B-E),
3. MTs inhibited and F-actin intact (Fig. S17, S18F-I).

We used a total of 4 different experiments:

1. *Experiment 1*: cycling extracts at room temperature (Figs. 4D-F, S16C-E, S17C-E, and Supplementary Movie 3),
2. *Experiment 2*: cycling extracts to which temperature fluctuations of $\Delta T_{\mathrm{set}} = 4^\circ\mathrm{C}$ have been applied (Figs. 4G,H,I,O, S16F,G,H,N, S17F,G,H,N, and Supplementary Movie 4),
3. *Experiment 3-4*: cycling extracts to which temperature fluctuations of $\Delta T_{\mathrm{set}} = 7^\circ\mathrm{C}$ have been applied (*experiment 3*: Figs. 4G,H,I,O, S17I,L,M,O, S18B-E, and Supplementary Movie 5; *experiment 4*: Figs. S16I,L,M,O, S18F-O).

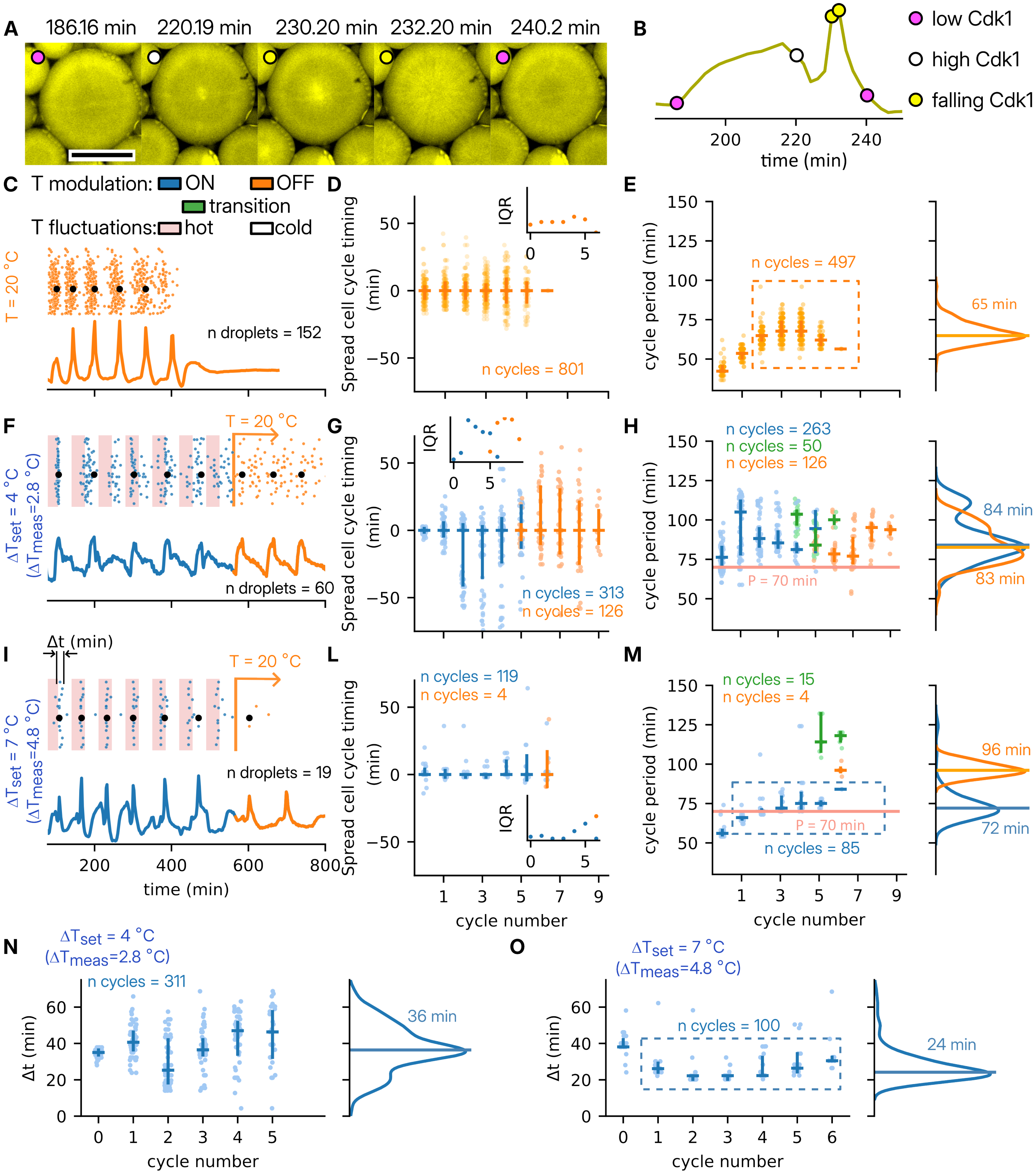



**Fig. S16.** Caption on the next page

**Fig. S16. Droplets of cycling *Xenopus leavis* extracts with intact MTs and F-actin inhibited synchronize with the temperature fluctuations period**. (A) Example of MTs dynamics in *Xenopus laevis* cycling extract droplets. Tubulin self-organizes in the droplet center and forms interphase asters, which quickly polymerize and occupy in the whole droplet (scalebar: $100\mu$m). (B) MTs fluorescence signal corresponding to the droplet shown in panel A. Peaks associated with interphase asters are identified and used to determine cell cycle oscillation periods. (C-M) Panels C-E show droplets maintained at a constant temperature of $T_0 = 20^\circ\mathrm{C}$, panels F-H show droplets subjected to set temperature fluctuations of $\Delta T_{\mathrm{set}} = 4^\circ\mathrm{C}$, and panels I-M show droplets subjected to fluctuations of $\Delta T_{\mathrm{set}} = 7^\circ\mathrm{C}$. Temperature fluctuations were applied around a set base temperature of $T_0 = 20^\circ\mathrm{C}$, with a period of $P = 70$ min (measured temperature profiles are shown in Supplementary Fig. S15). The corresponding measured temperature ranges in the surrounding mineral oil were approximately $17\text{-}22^\circ\mathrm{C}$m ($\Delta T_{\mathrm{meas}} = 2.8^\circ\mathrm{C}$) and $15\text{-}24^\circ\mathrm{C}$ ($\Delta T_{\mathrm{meas}} = 4.8^\circ\mathrm{C}$), respectively. Panel C provides the color code: blue indicates data acquired under temperature fluctuations, orange indicates data acquired at a constant temperature of $T_0 = 20^\circ\mathrm{C}$, and green indicates cell cycle periods measured during the transition between fluctuating and constant temperature conditions. Pink and white shaded regions in panels G and L indicate the warm and cold phases of the temperature cycles. (C,F,I) Timing of interphase asters formation. Each row represents an individual droplet, and black dots indicate the timings of asters formation corresponding to the MTs signals plotted at the bottom of each panel. (D,G,L) Spread of cell cycle timing, expressed as the difference between the timing of each individual cell cycle event and the median timing of the corresponding oscillation. Data are presented as the median and IQR (Q1–Q3). Insets show the evolution of the IQR over successive cell cycle oscillations. (E,H,M) Cell cycle periods across successive oscillations, presented as the median and IQR (Q1–Q3). Pink lines in panels H and M indicate the period of the temperature fluctuations. KDE plots illustrate the data distributions. Horizontal lines indicate the median cell cycle periods under constant and fluctuating temperature conditions. The cell cycle periods in green were measured during the transition between fluctuating and constant temperature conditions. During this transition, the temperature switches from the warm to the cold phases of the temperature modulation, and finally reaches $T_0 = 20^\circ\mathrm{C}$. These transition cycles experience a temporarily lower average temperature, which likely contributes to their longer durations. (N,O) Delay between temperature modulation and the timing of interphase asters formation, calculated for each cell cycle event, as illustrated in panel I. Panel N shows results for $\Delta T_{\mathrm{set}} = 4^\circ\mathrm{C}$, while panel O shows results for $\Delta T_{\mathrm{set}} = 7^\circ\mathrm{C}$. Data are presented as the median and IQR (Q1–Q3), together with KDE plots indicating the distributions of the time delays and their medians. For panels E,M,O, KDE plots and medians are calculated after excluding the initial oscillations, during which the cell cycle period has not yet stabilized under either constant or fluctuating temperature conditions.

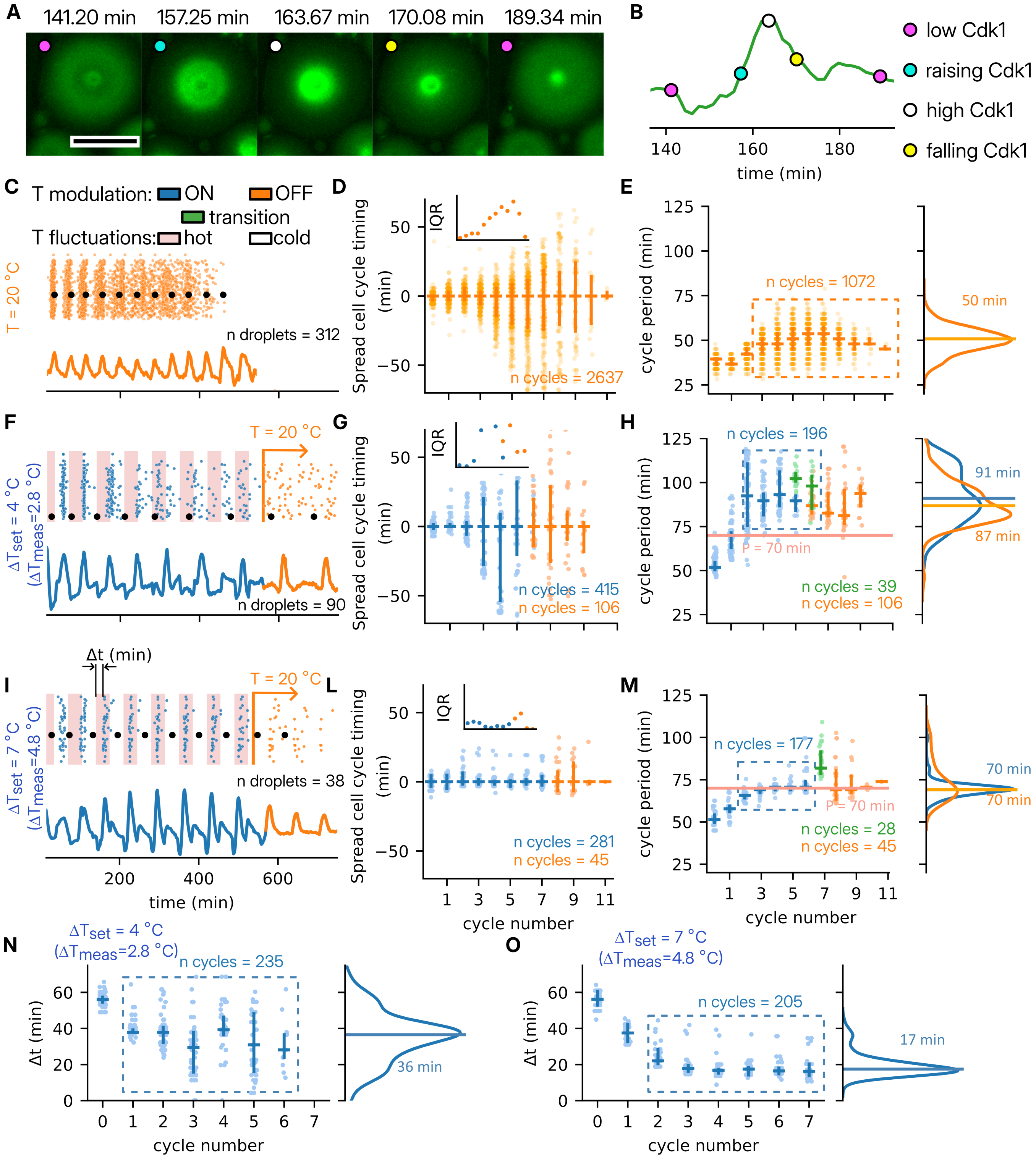


**Fig. S17.** Caption on the next page

**Fig. S17. Droplets of cycling *Xenopus leavis* extracts with inhibited MTs and intact F-actin synchronize with the temperature fluctuations period**. (A) Example of F-actin dynamics in *Xenopus laevis* cycling extract droplets. F-actin self-organize into circular rings which contract periodically at each mitotic phase (scalebar: $100\mu$m). (B) F-actin fluorescence signal corresponding to the droplet shown in panel A. Peaks associated with F-actin contractions are identified and used to determine cell cycle oscillation periods. (C-M) Panels C-E show droplets maintained at a constant temperature of $T_0 = 20^\circ\mathrm{C}$, panels F-H show droplets subjected to set temperature fluctuations of $\Delta T_{\mathrm{set}} = 4^\circ\mathrm{C}$, and panels I-M show droplets subjected to fluctuations of $\Delta T_{\mathrm{set}} = 7^\circ\mathrm{C}$. Temperature fluctuations were applied around a set base temperature of $T_0 = 20^\circ\mathrm{C}$, with a period of $P = 70$ min (measured temperature profiles are shown in Supplementary Fig. S15). The corresponding measured temperature ranges in the surrounding mineral oil were approximately 17-$22^\circ\mathrm{C}$m ($\Delta T_{\mathrm{meas}} = 2.8^\circ\mathrm{C}$) and 15-$24^\circ\mathrm{C}$ ($\Delta T_{\mathrm{meas}} = 4.8^\circ\mathrm{C}$), respectively. Panel C provides the color code: blue indicates data acquired under temperature fluctuations, orange indicates data acquired at a constant temperature of $T_0 = 20^\circ\mathrm{C}$, and green indicates cell cycle periods measured during the transition between fluctuating and constant temperature conditions. Pink and white shaded regions in panels G and L indicate the warm and cold phases of the temperature cycles. (C,F,I) Timing of F-actin contractions. Each row represents an individual droplet, and black dots indicate contraction timings corresponding to the F-actin signals plotted at the bottom of each panel. (D,G,L) Spread of cell cycle timing, expressed as the difference between the timing of each individual cell cycle event and the F-actin contraction timing of the corresponding oscillation. Data are presented as the median and IQR (Q1–Q3). Insets show the evolution of the IQR over successive cell cycle oscillations. (E,H,M) Cell cycle periods across successive oscillations, presented as the median and IQR (Q1–Q3). Pink lines in panels H and M indicate the period of the temperature fluctuations. KDE plots illustrate the data distributions. Horizontal lines indicate the median cell cycle periods under constant and fluctuating temperature conditions. The cell cycle periods in green were measured during the transition between fluctuating and constant temperature conditions. During this transition, the temperature switches from the warm to the cold phase of the temperature modulation, and finally reaches $T_0 = 20^\circ\mathrm{C}$. These transition cycles experience a temporarily lower average temperature, which likely contributes to their longer durations. (N,O) Delay between temperature modulation and the timing of F-actin contractions, calculated for each cell cycle event, as illustrated in panel I. Panel N shows results for $\Delta T_{\mathrm{set}} = 4^\circ\mathrm{C}$, while panel O shows results for $\Delta T_{\mathrm{set}} = 7^\circ\mathrm{C}$. Data are presented as the median and IQR (Q1–Q3), together with KDE plots indicating the distributions of the time delays and their medians. For panels E,H and M-O, KDE plots and medians are calculated after excluding the initial oscillations, during which the cell cycle period has not yet stabilized under either constant or fluctuating temperature conditions.

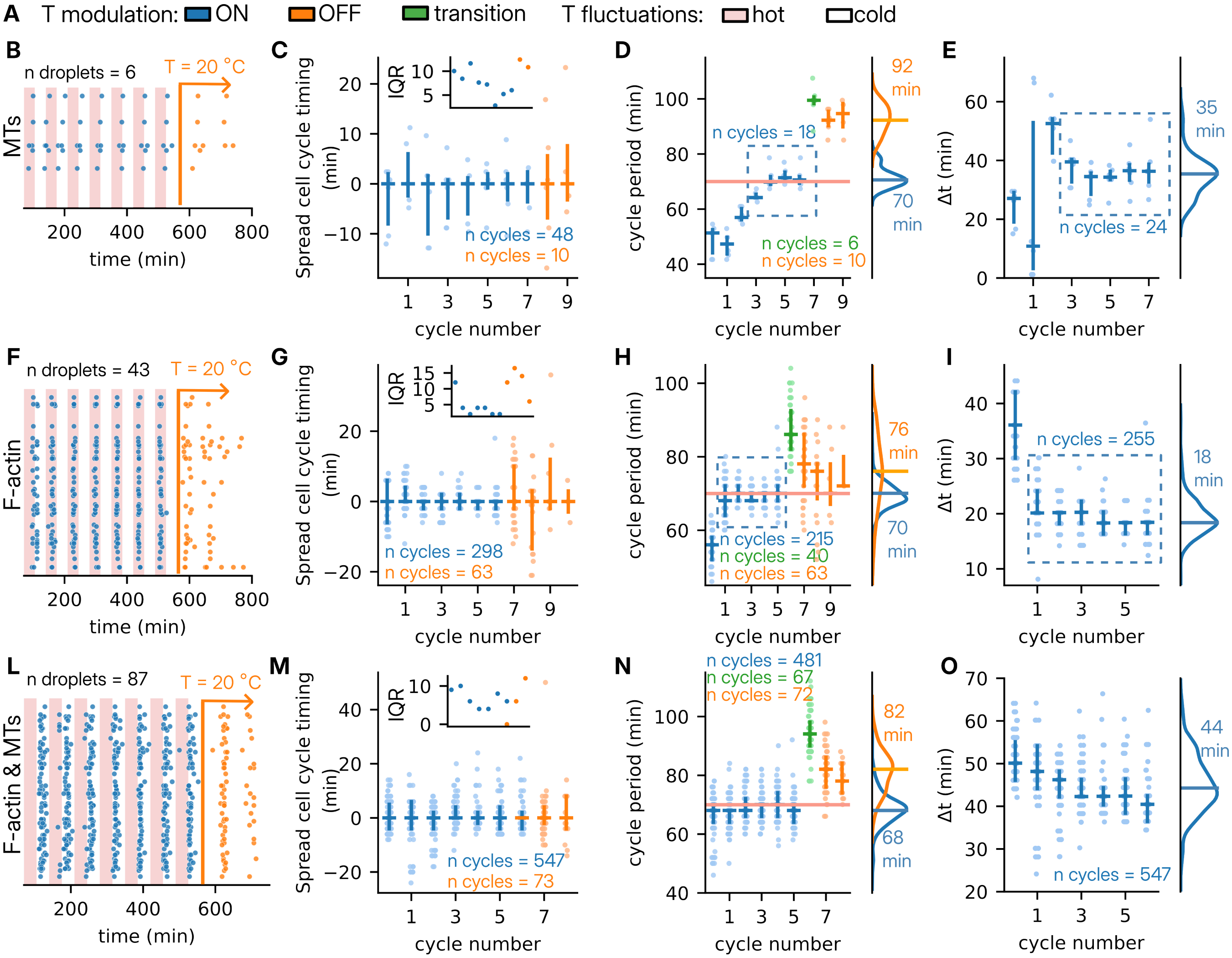


**Fig. S18. Experimental replicate for droplets subjected to fluctuations of $\Delta T_{\mathrm{set}} = 7^\circ\mathrm{C}$.** Experimental replicates for *Xenopus laevis* cycling extract droplets with three different cytoskeletal contents and subjected to temperature fluctuations of $\Delta T_{\mathrm{set}} = 7^\circ\mathrm{C}$ around a mean temperature of $T_0 = 20^\circ\mathrm{C}$, with a period of $P = 70$ min. The corresponding measured temperature ranges in the surrounding mineral oil were approximately $15\text{-}24^\circ\mathrm{C}$ ($\Delta T_{\mathrm{meas}} = 4.8^\circ\mathrm{C}$) (Fig. S15). (A) Color code: blue indicates data acquired under temperature fluctuations, orange indicates data acquired at a constant temperature of $T_0 = 20^\circ\mathrm{C}$, and green indicates cell cycle periods measured during the transition between fluctuating and constant temperature conditions. Pink and white shaded regions in panels B,F,L indicate the warm and cold phases of the temperature cycles. (B-O) Panels B-E show extract droplets with intact MTs and F-actin inhibited. Panels F-I show extract droplets with intact F-actin and MTs inhibited. Panels L-O show extract droplets where both F-actin and MTs are intact. (B,F,G) Timing of cell cycle events (i.e., MTs interphase asters in panel B; F-actin contractions in panels F,L). Each row represents an individual droplet. (C,G,M) Spread of cell cycle timing, expressed as the difference between the timing of each individual cell cycle event (i.e., MTs interphase asters in panel C; F-actin contractions in panels G,M) and the timing of the corresponding oscillation. Data are presented as the median and IQR (Q1–Q3). Insets show the evolution of the IQR over successive cell cycle oscillations. (D,H,N) Cell cycle periods across successive oscillations, presented as the median and IQR (Q1–Q3). Pink lines indicate the period of the temperature fluctuations (i.e., $P = 70$ min). KDE plots illustrate the data distributions. Horizontal lines indicate the median cell cycle periods under constant and fluctuating temperature conditions. The cell cycle periods in green were measured during the transition between fluctuating and constant temperature conditions. During this transition, the temperature switches from the warm to the cold phase of the temperature modulation, and finally reaches $T_0 = 20^\circ\mathrm{C}$. These transition cycles experience a temporarily lower average temperature, which likely contributes to their longer durations. (E,I,O) Delay between temperature modulation and the timing of a cell cycle event (i.e., MTs interphase asters in panel E; F-actin contractions in panels I,O), calculated for each cell cycle event, as illustrated in Figs 4L, S16I, S17I. Data are presented as the median and IQR (Q1–Q3), together with KDE plots indicating the distributions of the time delays and their medians. For panels D,E and H,I, KDE plots and medians are calculated after excluding the initial oscillations, during which the cell cycle period has not yet stabilized under fluctuating temperature conditions.

### Supplementary Note 6: Data synthesis on habitat of model organisms

| Scientific name | Avg. temp (°C) | Temp. range (°C) | Diel swing (°C) | Habitat | Source |
| --- | --- | --- | --- | --- | --- |
| *D. rerio* | 26 | 14–33 | 5.6 | Aquatic | (67, 68) |
| *N. furzeri* | 26.5 | 12–38 | 14.7 | Aquatic | (69–71) |
| *O. latipes* | 27.5 | 4–40 | 4.8 | Aquatic | (72–75) |
| *F. heteroclitus* | 16 | 9–23 | 7.5 | Aquatic | (76–78) |
| *P. reticulata* | 25 | 20–28 | 3 | Aquatic | (79) |
| *X. laevis* | 23.5 | 22–25 | 2.5 | Aquatic | (80–82) |
| *X. tropicalis* | 26.5 | 25–28.5 | 1.5 | Aquatic | (83–85) |
| *C. elegans* | 19 | 12–26 | 5 | Soil-Dwelling | (86, 87) |
| *Anolis spp.* | 26 | 23–30 | 10 | Terrestrial | (52) |
| *Pseudemys spp.* | 22 | – | 4 | Semi-Aquatic | (88) |
| *A. canorus* | 17.5 | – | 20 | Aquatic | (89) |
| *R. pretiosa* | 16 | – | 7.5 | Aquatic | (90) |
| *R. luteiventris* | 8 | – | 7.6 | Aquatic | (91) |

**Table 1.** Summary of temperature conditions in the natural habitats of the most common model ectothermic organisms pulled from several literature sources. The data are used in panels (B) and (C) of Fig. 5.

### Supplementary Note 7: Supplementary Movies Captions

#### Supplementary Movie 1.

***Embryonic development of Xenopus laevis embryos at a mean temperature of 15 °C under constant and fluctuating temperature conditions.*** Time-lapse recording of the early embryonic development of six *Xenopus laevis* embryos over 10 h of development. Embryos were exposed either to a base temperature of $T_0$=15$^\circ$C (control) or to periodic temperature fluctuations with a period of $P$=35 min and amplitudes of $\Delta T = 4^\circ\mathrm{C}$ (11-19 °C) or $\Delta T = 7^\circ\mathrm{C}$ (8-22 °C). Two embryos per condition are shown. For embryos exposed to periodic temperature fluctuations, the corresponding temperature conditions are indicated below each embryo. Warm phases are indicated in red, with the respective temperature, while cold phases are indicated in blue. Images were acquired at 1-min intervals. The time stamp indicates the elapsed time since the start of the recording. Time-lapse recording started 1.5 h after fertilization, shortly before the onset of the first cell division. Temperature fluctuations started simultaneously with the recording.

#### Supplementary Movie 2.

***Embryonic development of Xenopus laevis embryos at a mean temperature of 24 °C under constant and fluctuating temperature conditions.*** Time-lapse recording of the early embryonic development of six *Xenopus laevis* embryos over 6 h of development. Embryos were exposed either to a base temperature of $T_0$=24$^\circ$C (control) or to periodic temperature fluctuations with a period of $P$=35 min and amplitudes of $\Delta T = 4^\circ\mathrm{C}$ (20-28 °C) or $\Delta T = 7^\circ\mathrm{C}$ (17-31 °C). Two embryos per condition are shown. For embryos exposed to periodic temperature fluctuations, the corresponding temperature conditions are indicated below each embryo. Warm phases are indicated in red, with the respective temperature, while cold phases are indicated in blue. Images were acquired at 1-min intervals. The time stamp indicates the elapsed time since the start of the recording. Time-lapse recording started 1.5 h after fertilization, shortly before the onset of the first cell division. Temperature fluctuations started simultaneously with the recording.

#### Supplementary Movie 3.

***Xenopus laevis cycling extract at a constant temperature.*** Time-lapse recording of cycling *Xenopus laevis* extract with MTs and F-actin intact at a constant temperature of $T = 20^\circ\mathrm{C}$. Images were acquired at $2.50$ min intervals. The time stamp indicates the elapsed time since the start of the recording. The scalebar is 100 $\mu$m.

#### Supplementary Movie 4.

***Xenopus laevis cycling extract under fluctuating temperature conditions.*** Time-lapse recording of cycling *Xenopus laevis* extract with MTs and F-actin intact under temperature fluctuations. The temperature oscillates around a mean temperature of $T_0 = 20^\circ\mathrm{C}$ with amplitudes of $\Delta T_{\mathrm{set}} = 4^\circ\mathrm{C}$ and a period of $P = 70$ min. Warm phases are indicated in red, with the respective temperature, while cold phases are indicated in blue. Images were acquired at $1.40$ min intervals. The time stamp indicates the elapsed time since the start of the recording. Temperature fluctuations started simultaneously with the recording. The scalebar is 100 $\mu$m.

#### Supplementary Movie 5.

***Xenopus laevis cycling extract under fluctuating temperature conditions.*** Time-lapse recording of cycling *Xenopus laevis* extract with MTs and F-actin intact under temperature fluctuations. The temperature oscillates around a mean temperature of $T_0 = 20^\circ\mathrm{C}$ with amplitudes of $\Delta T_{\mathrm{set}} = 7^\circ\mathrm{C}$ and a period of $P = 70$ min. Warm phases are indicated in red, with the respective temperature, while cold phases are indicated in blue. Images were acquired at $1.6$ min intervals. The time stamp indicates the elapsed time since the start of the recording. Temperature fluctuations started simultaneously with the recording. The scalebar is 100 $\mu$m.
